# SaltEnPep: Sandwich Strategy-based Expression and Systems Biology-guided Evaluation of Saltiness-Enhancing Peptides

**DOI:** 10.64898/2026.12.17.774123

**Authors:** Rekha Ravindran, Magnus Andrew, Vimala Devi Mohan, Dhanashri Thiruvengada Ramanujam, Lathika SenthilKumar, Threya Balamukundan Iyer, Samraksha Panchatcharam Jayashankar, Sreya Suresh Gopal, Althea Giselle Stanley, Ajay Karthik Manikandan, Thiruvengadam Subramaniyan, Sriram Kumar

## Abstract

Excess dietary sodium remains a major contributor to hypertension, cardiovascular disease, and renal dysfunction, yet reformulation is difficult because salt simultaneously governs taste, preservation, texture, and processing performance. Saltiness-enhancing peptides could preserve perceived salt intensity at lower sodium concentrations, but conventional recovery from protein hydrolysates requires multiple purification steps, whereas direct recombinant expression of short peptides is limited by degradation, translational stress, and potential truncation during purification. We developed SaltEnPep, an integrated synthetic biology and process-engineering platform for producing defined saltiness-enhancing peptides in *Escherichia coli*. Two reported peptides, Pep_1 (EDEGEQPRPF) and Pep_2 (NQITKPNDVY), and a tandem fusion, Pep_3 (EDEGEQPRPFNQITKPNDVY), were embedded between Sce *VMA1* and *Mxe* GyrA intein modules carrying chitin-binding domains, creating a dual-intein sandwich architecture designed for affinity purification and tagless peptide release. Molecular validation by NdeI/XhoI restriction analysis and Sanger sequencing of the full expression cassettes confirmed the expected inserts of the 7,338-bp Pep_1 and Pep_2 plasmids and the 7,368-bp Pep_3 plasmid. A Hill-function model linked IPTG concentration, promoter cooperativity, and protein-length-dependent expression capacity, predicting a broad saturation regime and potential expression constraints in the 781-791-residue fusions. SDS-PAGE and anti-CBD immunoblotting detected full-length products near 86 kDa after induction. Sequential optimization of chitin-alginate chromatography identified 5-mm beads, a 10-cm bed, pH 7.5, and 50 mM DTT as the most productive tested conditions, with maximal recovery after 28-29 h. UHPLC supported recombinant peptide recovery with relative purities of 50.8% for Pep_1, 92.7% for Pep_2, and 95.4% for Pep_3. Electronic-tongue profiling showed that all peptide-NaCl combinations shifted toward higher salt-associated responses than NaCl alone, corresponding to increases in the instrument’s salt-associated score of 77.08%, 68.75%, and 70.83% for Pep_1, Pep_2, and Pep_3, respectively. SaltEnPep therefore connects regulatory modelling, recombinant expression, affinity processing, chemical characterization, and sensory phenotype within a single systems-oriented workflow, providing a modular foundation for microbial production and future food-matrix validation of peptide-enabled sodium-reduction strategies. By treating construct architecture, induction, translation load, cleavage kinetics, product purity, and taste output as coupled design layers, the platform also establishes a quantitative basis for iterative optimization rather than isolated empirical screening across scales. This integration supports future optimization of scalable, food-compatible peptide manufacturing.

## 1. Introduction

Sodium chloride is biologically indispensable and technologically difficult to replace. Sodium gradients maintain extracellular volume, osmotic balance, membrane transport, nerve conduction, and muscle contraction, while chloride contributes to electroneutrality and acid-base regulation. In foods, salt is not merely a seasoning: it modifies protein hydration and solubility, controls water activity, supports preservation, regulates fermentation, and shapes texture in products ranging from bread and cheese to cured meat. These coupled physiological and manufacturing functions explain why sodium reduction cannot be treated as a simple ingredient subtraction problem (Chudy et al., 2025; Kazi, 2025). Nevertheless, habitual intake remains substantially above recommended levels. The World Health Organization recommends less than 2,000 mg sodium, or approximately 5 g salt, per day, whereas the American Heart Association advises no more than 2,300 mg and identifies 1,500 mg as an optimal target for many adults (WHO issues new guidance on dietary salt and potassium, 2013; American Heart Association, 2025). Global intake remains near 4,310 mg sodium per day, and Indian surveys similarly report salt consumption well above recommended limits, with national and regional estimates commonly spanning approximately 7-10 g daily (Mathur et al., 2023; Ghimire et al., 2021; World Health Organization, 2025a). Sustained exposure is associated with hypertension, cardiovascular and renal injury, altered calcium handling, and broader inflammatory and metabolic effects (Hunter et al., 2022). Population-level programmes, reformulation benchmarks, labelling measures, and the WHO SHAKE strategy have therefore made sodium reduction a central public-health objective, although the target of a 30% reduction in population intake has remained difficult to achieve (World Health Organization, 2013, 2016, 2024a, 2024b).

The central reformulation challenge is to reduce sodium without losing the sensory and structural functions through which consumers recognize a food as acceptable. Low-sodium salt substitutes replace part of sodium chloride with potassium or magnesium salts and can lower sodium exposure, but increasing substitution often introduces bitter or metallic notes and may be unsuitable for people at risk of hyperkalemia (Rysová and Šmídová, 2021; Saavedra-Garcia et al., 2015; Brand et al., 2022). These safety considerations are reflected in guidance that excludes or cautions use among individuals with impaired renal function, diabetes, potassium-sparing medication, and other susceptible groups (Shivashankar et al., 2023; World Health Organization, 2025b). Herbs and spices can compensate for reduced seasoning intensity but do not recreate sodium-specific salt perception, while seaweed-derived products contribute umami and minerals yet can vary in iodine content, odour, and consumer acceptability (Taladrid et al., 2020; Aakre et al., 2021; Rakhasiya et al., 2025a, 2025b). Monosodium glutamate can support savoury perception and enable sodium reduction, although persistent public concern continues to affect adoption despite evidence supporting safety at customary dietary exposure (Zanfirescu et al., 2019; Sheriff et al., 2023). Together, these limitations indicate that effective sodium reduction needs technologies that amplify the sensory consequence of the sodium already present rather than simply exchanging one bulk salt for another. Such a strategy should ideally preserve authentic salt-associated signalling, operate at low dose, be compatible with diverse food matrices, and avoid introducing substantial mineral loads or dominant off-flavours.

Saltiness-enhancing peptides offer a biologically grounded route to this objective. Short sequences isolated from fermented foods, mushrooms, egg proteins, and other hydrolysates can increase the perceived intensity of sodium chloride without functioning as concentrated sodium sources themselves (Chen et al., 2021, 2023a, 2023b; Cao et al., 2025). Their activity has been linked to sequence length, terminal aromatic residues, charged amino acids, and interactions with sodium-sensing pathways, including epithelial sodium channels and related receptor environments (Le et al., 2022; Xu et al., 2017; Elhadad and Wu, 2025; Li et al., 2025). However, discovery and manufacture remain disconnected. Enzymatic hydrolysis generates chemically complex mixtures that require extensive fractionation, while solid-phase synthesis provides sequence control at the cost of solvent use, reagent intensity, and purification burden (Chen et al., 2023b; Isidro-Llobet et al., 2019). Direct microbial expression could provide a reproducible and scalable alternative, but peptides of only a few residues are vulnerable to intracellular proteolysis, can lead to host toxicity arising from translation stress, and have poor recovery yields (Tenson et al., 1999; Heurgue-Hamard, 2000; Rodríguez et al., 2014). Sandwich expression systems address these constraints by embedding a short peptide between larger stabilizing domains, protecting both termini during biosynthesis and enabling controlled release after purification (Raducanu et al., 2021; Lamer and Vederas, 2023). Inteins are particularly useful in this context because they combine affinity-compatible fusion architectures with self-cleavage, thereby reducing dependence on exogenous proteases and permitting recovery of native products (Chong et al., 1998; Elleuche and Pöggeler, 2010; Wood and Camarero, 2014; Lahiry et al., 2018).

Here, we present SaltEnPep as a systems-oriented workflow that connects molecular design, regulatory modelling, recombinant expression, downstream processing, chemical verification, and taste phenotype. Two experimentally reported saltiness-enhancing peptides were selected: Pep_1, EDEGEQPRPF, derived from fermented soybean curd, and Pep_2, NQITKPNDVY, derived from egg ovalbumin (Chen et al., 2021; Cao et al., 2025). A third sequence, Pep_3, was created by tandemly combining Pep_1 and Pep_2 to test whether a modular fusion could retain activity while consolidating production. Each peptide was positioned within a dual-intein, dual-chitin-binding-domain sandwich cassette in a pET backbone. The architecture was designed to stabilize the small payload, preserve the intended linear product, support affinity capture, and permit thiol-triggered release. Rather than treating expression and purification as independent empirical steps, we used a Hill-function model to map IPTG-dependent promoter activation and introduced a phenomenological protein-length term to represent translational capacity. The resulting predictions were evaluated alongside molecular validation, SDS-PAGE, anti-CBD immunoblotting, systematic optimization of chitin-alginate column geometry and cleavage conditions, UHPLC comparison with synthetic standards, and electronic-tongue profiling. The study therefore asks whether a defined peptide phenotype can be carried through an integrated design-build-model-process-test cycle and whether the resulting platform is sufficiently modular to support future optimization for food-compatible sodium reduction.

## 2. Materials and Methods

### 2.1. Peptide selection and construct logic

Candidate saltiness-enhancing peptides were identified through a structured search of PubMed, Google Scholar, ScienceDirect, TastePepMap, and BIOPEP-UWM (Iwaniak et al., 2016; Yue et al., 2025). Sequences were retained when they had experimental evidence of salty or saltiness-enhancing activity, represented distinct source proteins, and contained terminal residues compatible with the intended modular design. Pep_1 (EDEGEQPRPF) was derived from β-conglycinin in fermented soybean curd, and Pep_2 (NQITKPNDVY) was derived from ovalbumin (Chen et al., 2021; Cao et al., 2025). Both terminate in aromatic residues that can support future chymotrypsin-mediated separation. Pep_3 was designed as the tandem sequence EDEGEQPRPFNQITKPNDVY to evaluate whether two independently reported motifs could be produced as a single recombinant payload and retain taste-modulating activity. Coding sequences were reverse translated using the Sequence Manipulation Suite (Stothard, 2000). The peptide and domain parts registered for this study are summarized in Table 1. Plasmids containing recombinant payloads were procured from Synbio Technologies, USA.

**Table 1.** SaltEnPep genetic parts submitted to the iGEM Registry of Standard Biological Parts. The table lists the Registry part number, part name, functional classification, sequence length, and nucleotide composition (%A, %T, %G, %C, and %GC) for the individual peptide-coding sequences, intein domains, chitin-binding domains, modular cassette units, and the complete dual-intein sandwich constructs developed for Pep_1, Pep_2, and Pep_3.

| **Part Number** | **Part Name** | **Part Type** | **Length** | **%A** | **%T** | **%G** | **%C** | **%GC** |
|---|---|---|---|---|---|---|---|---|
| BBa_25WTKIY4 | Pep_1 Saltiness Enhancing Peptide | Coding | 30 bp | 23.3 | 10.0 | 36.6 | 30.0 | 66.7 |
| BBa_251VIN8C | Pep_2 Saltiness Enhancing Peptide | Coding | 30 bp | 43.3 | 26.6 | 10.0 | 20.0 | 30.0 |
| BBa_25WVNT7L | Chitin Binding Domain (CBD) | Domain | 153 bp | 26.1 | 23.5 | 22.8 | 27.4 | 50.3 |
| BBa_25M8R987 | Sce VMA1 N-Intein 5′ Domain | Domain | 819 bp | 29.5 | 28.6 | 24.0 | 17.7 | 41.8 |
| BBa_253EQDGS | Sce VMA1 N-Intein 3′ Domain | Domain | 549 bp | 25.1 | 34.9 | 22.4 | 17.4 | 39.9 |
| BBa_2570OJGY | Mxe GyrA C-Intein | Domain | 594 bp | 18.5 | 18.3 | 31.1 | 31.9 | 63.1 |
| BBa_252175F5 | Pep_3 Saltiness Enhancing Peptide | Coding | *66 bp | 34.8 | 19.7 | 22.7 | 22.7 | 45.5 |
| BBa_25PAY36X | Sandwich Cassette N-Terminal Unit | Device | 1,533 bp | 27.5 | 30.3 | 23.4 | 18.6 | 42.1 |
| BBa_25ID8V0W | Sandwich Cassette C-Terminal Unit | Device | 783 bp | 20.1 | 19.5 | 29.1 | 31.1 | 60.3 |
| BBa_25W2MFAY | Pep_1 in Sandwich Cassette | Device | 2,346 bp | 25.0 | 26.4 | 25.5 | 22.9 | 48.5 |
| BBa_25XEL19D | Pep_2 in Sandwich Cassette | Device | 2,346 bp | 25.2 | 26.6 | 25.1 | 22.8 | 48.0 |
| BBa_25MYBL5R | Pep_3 in Sandwich Cassette | Device | 2,376 bp | 25.2 | 26.4 | 25.3 | 22.9 | 48.3 |

\*BBa\_252175F5 carries start (ATG) and stop (TAA) codons appended to the 60-bp coding sequence at submission, as required for protein-coding composite parts in the iGEM Registry; length and composition are therefore reported over 66 bp. Neither appended triplet enters the sandwich cassettes, which use the unmodified 60-bp insert (1,533 +60 +783 =2,376 bp); the terminal ATG/TAA of each cassette are carried by the flanking cassette units, and are distinct from the triplets appended to BBa\_252175F5.

### 2.2. Dual-intein sandwich plasmid construction

Each peptide coding region was embedded between stabilizing intein and chitin-binding-domain modules. The 5′ unit comprised the Sce VMA1 N-intein 5′ region, a chitin-binding domain (CBD), and the Sce VMA1 N-intein 3′ region; the 3′ unit comprised the Mxe GyrA C-intein and a second CBD. The design was adapted as inspiration from the logic of the IMPACT pTWIN and pTYB21/pTXB1 systems (New England Biolabs #N6951S and #N6709S, respectively) and from sandwich strategies developed to protect short peptides from cytosolic degradation (Chong et al., 1998; Raducanu et al., 2021; Lamer and Vederas, 2023). Complete cassettes were designed in Benchling, flanked by NdeI and XhoI sites, and cloned into a kanamycin-selectable pET expression backbone. The resulting plasmids were expected to be 7,338 bp for Pep_1 and Pep_2 and 7,368 bp for Pep_3. Full feature maps, nucleotide sequences, translated products, and domain annotations are provided in Supplementary Figures S1-S3.

### 2.3. Plasmid propagation and molecular validation

*Escherichia coli* DH5α and BL21(DE3) were obtained from the Biochemistry and Biotechnology Laboratory, CSIR-Central Leather Research Institute, Chennai, India. DH5α was used for plasmid propagation and BL21(DE3) for expression. Lyophilized plasmids were resuspended in sterile 10 mM Tris-HCl, pH 8.0. Calcium-chloride-competent cells were prepared using a protocol adapted from Hanahan (1983), transformed by heat shock, and selected on LB agar containing 50 µg mL−1 kanamycin. Plasmid DNA was recovered from overnight DH5α cultures by alkaline lysis (Birnboim and Doly, 1979). Approximately 1 µg DNA was digested in 50 µL with NdeI and XhoI (New England Biolabs #R0111S and #R0146S, respectively) in rCutSmart buffer at 37 °C for 15 min. Products were resolved on 1.2% agarose in 1× TAE at 100 V for approximately 45 min, stained with ethidium bromide, and visualized under ultraviolet illumination. GoldBand™ DL5000 DNA Marker (YeasenBio #10504ES) was used as a molecular weight marker. Undigested plasmid and a 100-5,000-bp marker were included. Sanger sequencing was performed to confirm the sequence integrity of the complete fusion coding region, spanning the N-terminal intein-CBD module, target peptide sequence, and C-terminal intein-CBD module. Sanger reads (five reads for Pep_1 and Pep_3, and four reads for Pep_2) were assembled and aligned against the designed constructs in Unipro UGENE (Okonechnikov et al., 2012) to confirm insert identity, reading frame, and absence of detectable substitutions or indels. The corresponding sequence alignments are provided in Supplementary Material 2. Validated plasmids were transformed into BL21(DE3).

### 2.4. IPTG-response and expression-capacity modelling

A steady-state Hill model was used to relate extracellular IPTG concentration to normalized activation of the LacI-regulated T7 expression system (Goutelle et al., 2008; Lewis, 2005; Daber et al., 2007). Rapid equilibration of intracellular and extracellular inducer was assumed relative to the induction timescale; active transport, growth-dependent dilution, plasmid-copy variation, and cell-to-cell heterogeneity were not explicitly represented. The normalized response was defined as f(c)=c^n/(K1/2^n+c^n), where c is IPTG concentration, K1/2 is the effective half-saturation constant, and n is the Hill coefficient. The concentration corresponding to 95% activation was calculated as csat=K1/2(0.95/0.05)^(1/n). Induction sensitivity was evaluated from the first derivative df/dc and is shown in Supplementary Figure S4. Hill coefficients from 1.0 to 3.5 were examined, with n=2.0 and K1/2=0.10 mM used as the reference condition.

To compare constructs of different lengths without claiming a fitted mechanistic translation model, the maximal expression ceiling was scaled phenomenologically as Vmax,eff=Vmax,ref/(1+kL), where L is polypeptide length, and k is a translation-capacity penalty constant. The value k=3×10−4 aa−1 was selected to visualize the qualitative consequence of longer ribosome occupancy described in prior work, not estimated from SaltEnPep measurements (Siwiak and Zielenkiewicz, 2010; Picard et al., 2012; Gorochowski et al., 2016; Fernandes et al., 2017; Sahinbegovic et al., 2023). The protein-length penalty was incorporated as a phenomenological parameter and was not independently fitted or experimentally validated. Lengths for mCherry, GFP, maltose-binding protein, Pep_1, Pep_2, Pep_3, and LacZ were compared. The mathematical curves in Figure 2 and Supplementary Figure S4 are model outputs rather than fits to measured expression data. Model parameters are listed in Table 2. Simulations were implemented in Python using NumPy and Matplotlib; complete derivations and code are available in the repository identified in the Data Availability Statement.

**Table 2.** Parameters used for modelling IPTG-dependent induction and protein-length-associated expression capacity. Literature-supported values define the regulatory range of the Hill-function model, whereas the operational parameters introduced in this study were used for comparative simulations, and were not fitted to the experimental SaltEnPep expression data.

| **Parameter** | **Description** | **Value** | **Unit** | **Reference** |
|---|---|---|---|---|
| K<sub>1/2</sub> | IPTG half-saturation constant | 0.10 | mM | Yildirim and Mackey, 2003; Oehler, 2009; Milo et al., 2010; Xu et al., 2011; Novagen, 2006 |
| n | Hill cooperativity coefficient | 1.0-3.5 | - | Kuhlman et al., 2007; Block et al., 2012; Hansen et al., 2015 |
| Vmax,ref | Reference maximal normalized expression | 1.0 | arbitrary units (AU) | Current study |
| Saturation threshold | Normalized induction threshold | 0.95 | - | Current study |
| L | SaltEnPep fusion-protein length | 781-791 | amino acids | Current study |
| k | Translation-capacity penalty constant | 3×10<sup>-4</sup> | aa−1 | Current study |

### 2.5. Recombinant expression and immunoblot validation

BL21(DE3) transformants were cultured in LB-kanamycin at 37 °C to OD600 of approximately 0.6. Expression was induced with 0, 0.5, or 1.0 mM IPTG and continued for 3 h. Cells were collected at 5,000×g for 10 min. Whole-cell material was mixed with a solubilization buffer containing Tris-HCl, glycerol, bromophenol blue, SDS, and water, heated at 95 °C for 5 min, and resolved on 12% SDS-polyacrylamide gels. Gels were stained with Coomassie Brilliant Blue and imaged to compare enrichment near the predicted 86-kDa fusion-protein region. For domain-specific confirmation, induced cultures were lysed in 50 mM Tris-HCl, pH 7.5, and 100 mM NaCl by sonication on ice. Clarified supernatants were normalized by BCA assay, separated by SDS-PAGE, and transferred to nitrocellulose at 400 mA for 60 min at 4°C. Membranes were blocked in 5% skim milk in TBST and incubated overnight at 4°C with anti-CBD antibody (New England Biolabs #E8034S, RRID:AB_1559736) and anti-FtsZ antibody (Invitrogen #PA5-117616). Appropriate horseradish-peroxidase-conjugated secondary: rabbit anti-mouse IgG1-HRP (Invitrogen #PA1-86329) and goat anti-rabbit IgG (H+L), highly cross-adsorbed, HRP (Invitrogen #A16110) antibodies were applied for 1 h, and signals were detected with enhanced chemiluminescence. FtsZ served as the bacterial loading control. The blots were interpreted as evidence of presence and relative enrichment, not absolute expression yield.

### 2.6. Chitin preparation, affinity capture, and cleavage optimization

Chitin was prepared from cleaned shrimp, prawn, and crab exoskeletons. Dried and pulverized material was enzymatically deproteinized with *Bacillus licheniformis* protease (Sigma-Aldrich #P4860) in 0.1 M phosphate buffer, pH 7.5, at a 1:10 solid-to-liquid ratio for 4-6 h at 50-60 °C and 150 rpm. This was followed by thermal inactivation at 90 °C for 10-15 min. After enzyme inactivation, solids were washed and demineralized with 1-2 M lactic acid at a 1:15 ratio for 2-4 h. The neutralized material was depigmented with chloroform:methanol:water (1:2:0.8, v/v/v), rinsed with ethanol, and dried. Chitin-alginate beads were formed from 1 g chitin and 1 g sodium alginate in 30 mL water by dropwise gelation into 5% CaCl2. Beads were stored at 4 °C until use. Glass columns (30 cm in length × 2 cm in internal diameter) were packed with chitin-alginate beads, equilibrated with three column volumes of 1× column buffer (50 mM Tris-HCl, 300 mM NaCl, and 1 mM EDTA) at pH 7.5, and loaded with approximately 10 mL clarified lysate at about 1 mL min−1. Columns were washed with six column volumes of the same buffer at 5 mL min^−1^. On-column cleavage was initiated with two column volumes of the same buffer containing DTT, followed by static incubation at room temperature and collection of released peptide fractions. Resin was regenerated with 0.3 M NaOH, washed with water, and re-equilibrated. Bead diameter (3, 5, or 7 mm), bed height (5, 10, or 15 cm), cleavage pH (6.5, 7.5, or 8.5), and DTT concentration (10, 20, or 50 mM) were varied one factor at a time while other conditions were held constant. Based on the column internal diameter of 2 cm, bed heights of 5, 10, and 15 cm corresponded to approximate geometric packed-bed volumes of 15.7, 31.4, and 47.1 mL, respectively. Eluate was sampled from 0 to 45 h, including closely spaced collections at 28, 29, and 30 h. Each time-point sample represented an individual 2-mL aliquot, so the plotted eluate values represent individual fractions rather than cumulative recovery; each time point was obtained from separate columns sacrificed at that time point, so the values are not paired across the time course. For the 10-cm bed the packed-bed volume was approximately 31.4 mL, and the two-column-volume addition of cleavage buffer corresponded to approximately 62.8 mL of cleavage solution. Protein concentration across lysate, flow-through, wash, peptide, and regeneration fractions was estimated by Bradford assay against bovine serum albumin. Experimental data are presented as mean ± standard deviation for three independent biological replicates unless stated otherwise.

### 2.7. UHPLC comparison with synthetic standards

Purified recombinant products and synthetic Pep_1, Pep_2, and Pep_3 standards (S Biochem, India; >90% purity) were analysed by reverse-phase UHPLC. Samples were prepared in 0.1% trifluoroacetic acid, filtered through 0.22-µm membranes, and separated on a Shimadzu Nexera system equipped with a 2.1×50-mm, 1.7-µm C18 column at 40 °C. Mobile phase A was 0.1% trifluoroacetic acid in water and mobile phase B was 0.1% trifluoroacetic acid in acetonitrile. The programme comprised 5% B for 0-5 min, a gradient to 50% B over 5-30 min, 100% B over 30-35 min, and re-equilibration to 5% B by 40 min at 0.3 mL min−1. Photodiode-array traces used for the final figure were evaluated at 254 nm with a 4-nm bandwidth. Recombinant products were compared with standards by retention behaviour and main-peak area. Reported relative purity is the integrated area percentage of the principal peptide-associated peak and was not corrected for differing molar absorptivity of possible co-eluting species.

### 2.8. Electronic-tongue assessment

Residual DTT and low-molecular-weight buffer components were removed by dialysis in 100-500-Da molecular-weight-cut-off cellulose ester tubing (SpectraPor #131048) against 1 L chilled Milli-Q water at 4 °C. Water was replaced after 2 and 4 h, followed by overnight dialysis. Taste profiling was performed at CSIR-Central Food Technological Research Institute, Mysuru, using an Alpha MOS ASTREE II electronic tongue. The instrument operates on a potentiometric sensing principle, measuring potential differences between an array of seven cross-selective lipid/polymer-based sensors and an Ag/AgCl reference electrode. The sensor array comprises AHS (sourness), CTS (saltiness), NMS (umami), and ANS, PKS, CPS, and SCS sensors, which collectively generate a multidimensional taste-response profile. Prior to analysis, the sensors were calibrated using standard NaCl, HCl, and monosodium glutamate (MSG) solutions. Peptides were prepared at 50 µM with or without 0.3% NaCl; NaCl alone and Milli-Q water were controls. One millilitre of each initial solution was diluted to 25 mL to meet autosampler requirements. Samples were measured for 120 s under stirring at 250 rpm, with water rinses between acquisitions. The resulting potential changes (mV) were acquired and processed using AlphaSoft software for taste-profile analysis. Relative changes in salt-associated scores were calculated as 100×(S_peptide_+NaCl−S_NaCl_)/S_NaCl_, as described by Chen et al. (2023a), where S denotes the instrument salt score. The salt score is the salt attribute value returned by the instrument’s linear screening scales for the salt-associated sensor channel after the AlphaSoft processing described above; no additional multivariate model was fitted. Scores are arbitrary instrument units and were not treated as concentration equivalents; the score is used here only to rank relative salt-associated responses between closely matched aqueous formulations measured under identical conditions, not as a calibrated measure of human saltiness.

## 3. Results

### 3.1. The dual-intein sandwich architecture was recovered intact in all three plasmids

The three pET constructs preserved the intended regulatory backbone and sandwich-cassette organization. Pep_1 and Pep_2 plasmids were each 7,338 bp, whereas the tandem Pep_3 construct was 7,368 bp (Figure 1A-C). In every cassette, the peptide payload was positioned between the split Sce VMA1 N-intein module and the Mxe GyrA C-intein, with chitin-binding domains on both sides. This arrangement separated the short functional sequence from the exposed termini of the translated polyprotein and allowed for affinity capture of the fusion protein through CBD-Chitin interactions and subsequent release of target peptide through DTT-induced intein cleavage, as illustrated in Figure 1. NdeI/XhoI digestion generated the expected approximately 5,000-bp backbone and 2,300-bp insert fragments for all constructs, while undigested samples migrated as predominant supercoiled species with a nominal size near 7,300 bp (Figure 1D-F). Sanger-read alignment of the complete 2,346-bp (Pep_1 and Pep_2) and 2,376-bp (Pep_3) expression cassettes confirmed the designed reading frames without detectable sequence changes; verification is restricted to these cassettes, and the read-level coverage and pairwise alignments are provided in Supplementary Material 2. Supplementary Figures S1-S3 provide full feature annotation and colour-coded nucleotide and amino-acid maps for each construct. The BioBricks used to assemble the platform are listed in Table 1.

**Figure 1.**
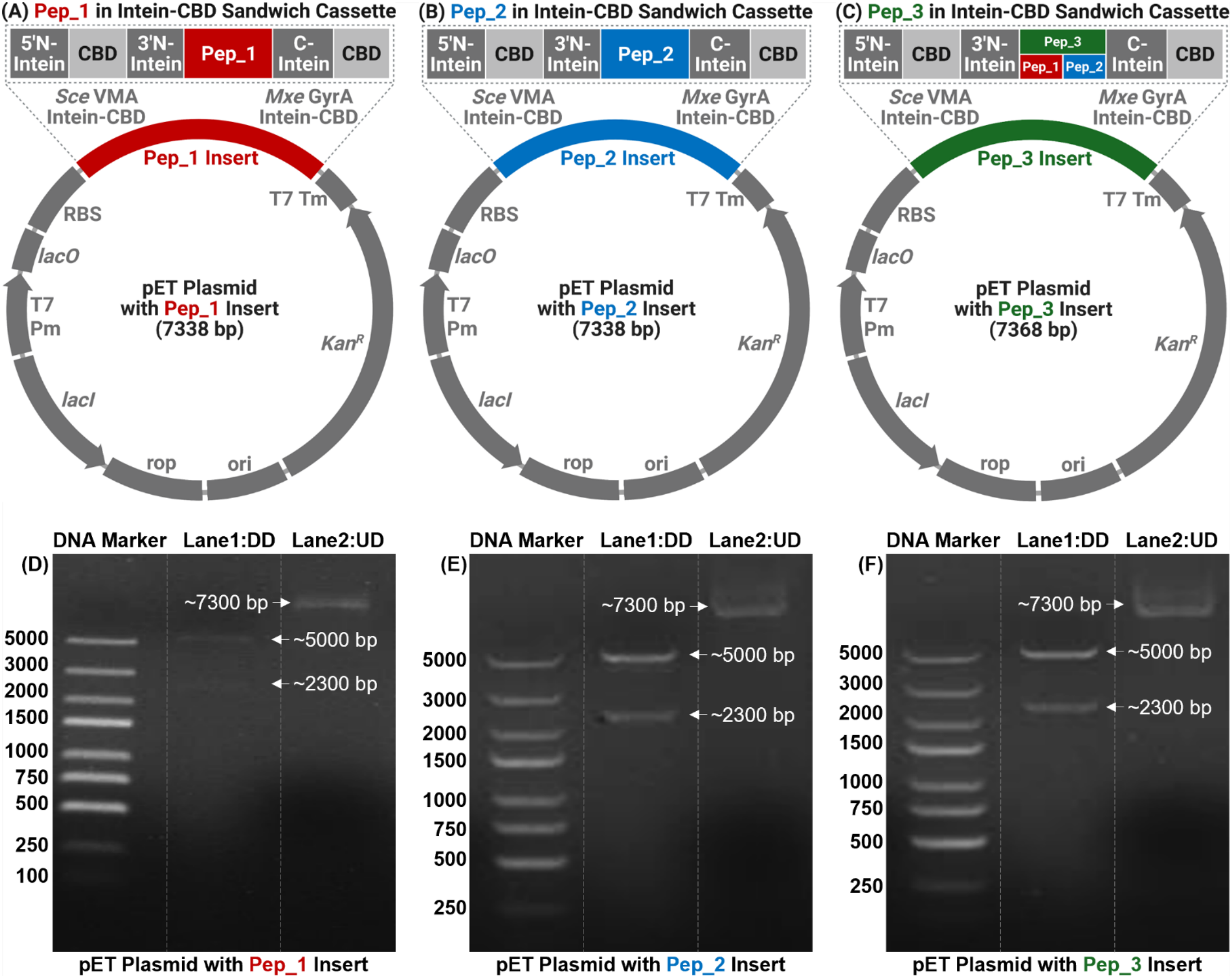
Construction scheme and molecular validation of SaltEnPep recombinant expression platform. **(A-C)** Circular maps of pET-based constructs carrying Pep_1 (7,338 bp), Pep_2 (7,338 bp), and Pep_3 (7,368 bp), respectively. In each map, the intein-CBD sandwich cassette labelled Pep_1, Pep_2, or Pep_3 Insert, is drawn in the construct color (Pep_1 red, Pep_2 blue, Pep_3 green); all other features are gray, including the T7 promoter (T7 Pm), lac operator (lacO), ribosome-binding site (RBS), T7 terminator (T7 Tm), lacI, KanR, ori, and rop. Insets expand the sandwich cassette 5′ to 3′: Sce VMA 5′N-intein, CBD, Sce VMA 3′N-intein, peptide insert, Mxe GyrA C-intein, CBD; flanking modules labelled Sce VMA Intein-CBD and Mxe GyrA Intein-CBD. Within the insets, only the peptide block is colored: Pep_1 red, Pep_2 blue, and Pep_3 green; in the (C) inset, the Pep_3 block is subdivided into the constituent Pep_1 (red) and Pep_2 (blue) sequences in tandem. Images were created in BioRender.com. Full feature annotations, complete nucleotide and amino-acid sequences, and per-domain compositions of the three constructs are provided in Supplementary Material 1, Figures S1-S3; read-level Sanger verification of each expression cassette is documented in Supplementary Material 2. The conversion of the expressed fusion into the released peptide is summarized in Figure 4A and Section 2.6. **(D-F)** Agarose gels of the Pep_1, Pep_2, and Pep_3 plasmids, respectively. DNA Marker, ladder with sizes in bp on the left (100-5,000); Lane 1: DD, NdeI/XhoI double-digested plasmid; Lane 2: UD, undigested plasmid. Arrows mark the two digestion products at approximately 5,000 bp and 2,300 bp, and the predominant undigested species at approximately 7,300 bp. Undigested plasmid runs supercoiled, so the annotated 7,300 bp is nominal, not measured. Each gel is captioned below with the corresponding plasmid identity; one gel per construct, same ladder throughout, uniform panel-wide contrast.

### 3.2. IPTG modelling identified a broad saturation regime and a length-dependent expression ceiling

The reference Hill response, with n=2.0 and K1/2=0.1 mM, increased monotonically and entered the region above 95% activation at 0.436 mM IPTG (Figure 2A). Altering the Hill coefficient changed transition sharpness rather than the maximal normalized response: the calculated 95% thresholds were 1.900, 0.712, 0.436, 0.325, and 0.232 mM for n values of 1.0, 1.5, 2.0, 2.5, and 3.5, respectively (Figure 2B,C). Logarithmic presentation separated basal, transition, and saturation regimes across five IPTG decades (Figure 2D). The derivative remained positive over the tested range and approached zero as saturation was reached, confirming that the model contains no internal optimum; its maximum sensitivity occurred at low inducer concentration (Supplementary Figure S4). Protein-length scaling preserved common promoter kinetics but lowered the effective ceiling as coding length increased. The 781-residue Pep_1 and Pep_2 fusions and 791-residue Pep_3 fusion clustered near 0.81 arbitrary units, below mCherry, GFP, and maltose-binding protein but above the 1,029-residue LacZ comparator (Figure 2E,F). These simulations therefore supported testing 0.5 and 1.0 mM IPTG while explicitly predicting diminishing promoter-level gain beyond the saturation boundary.

**Figure 2.**
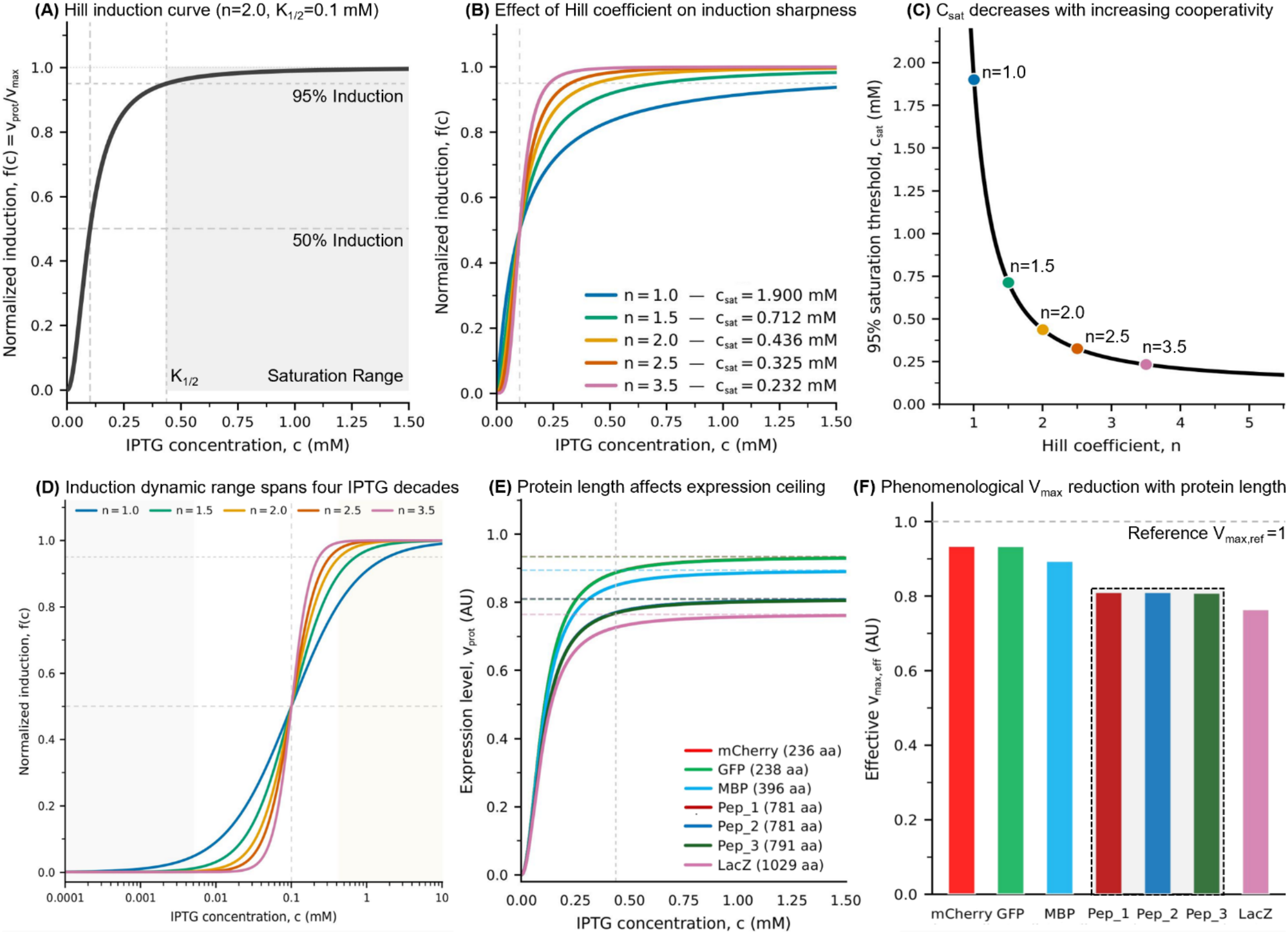
Mathematical modelling of IPTG-dependent induction and recombinant expression capacity. Model parameters are listed in Table 2. **(A)** Hill response curve of the normalized induction, f(c) = c^n/(K1/2^n + c^n), equivalent to Vprot/Vmax, against IPTG concentration C (mM); n = 2.0, K1/2 = 0.1 mM. Dashed guides mark the 50% and 95% induction levels; the shaded band indicates the saturation range above 95%. **(B)** Same function at five Hill coefficients: n = 1.0 (blue), 1.5 (green), 2.0 (yellow), 2.5 (orange), 3.5 (pink). The key gives the corresponding concentrations for 95% induction: Csat = 1.900, 0.712, 0.436, 0.325, and 0.232 mM. **(C)** Csat against Hill coefficient; the curve is drawn for n = 1-5, and filled circles in the (B) colors mark the five modelled values (n = 1.0-3.5; Table 2). **(D)** The five curves on a logarithmic concentration axis, 10−4 to 10 mM, spanning five decades of IPTG and separating basal, transition, and saturation regimes. **(E)** Induction curves with protein-length scaling for mCherry (236 aa), GFP (238 aa), MBP (396 aa), Pep_1 (781 aa), Pep_2 (781 aa), Pep_3 (791 aa), and LacZ (1,029 aa); dashed horizontal guides mark each expression ceiling. **(F)** Effective maximal expression, Vmax,eff (AU), for the same seven constructs against a reference line at Vmax,ref = 1; the three peptide fusions are enclosed by a dashed box. In (E) and (F), bright red and bright green denote mCherry and GFP; Pep_1, Pep_2, and Pep_3 appear in dark red, blue, and dark green, the darker shades distinguishing the peptide fusions from the fluorescent-protein controls, with the peptide colors corresponding to Figures 1, 4, 5, and 6. Induction sensitivity (df/dc) across the same concentration range is shown in Supplementary Material 1, Figure S4. All curves are model output, not fitted to measured SaltEnPep expression data.

### 3.3. All three constructs produced full-length sandwich fusions near the predicted molecular mass

Coomassie-stained whole-cell lysates showed enrichment in the approximately 86-kDa region after IPTG addition for Pep_1, Pep_2, and Pep_3 (Figure 3A). The signal was visible at 0.5 mM and remained present at 1.0 mM, whereas uninduced lanes primarily displayed the host-protein background. Because the theoretical products comprise 781-791 residues, migration in this region was consistent with the intact sandwich polyproteins rather than the released peptides. Anti-CBD immunoblotting detected an immunoreactive species in the same region for all three constructs and not in the untransformed control (Figure 3B). FtsZ detection across the matched sample set provided a loading reference (Figure 3C). Together, the gel and immunoblot data established that each small peptide payload could be carried through translation as part of a full-length dual-intein fusion. The measurements demonstrate presence and relative enrichment but do not provide absolute expression quantities or a direct experimental fit for the length-scaling model.

**Figure 3.**
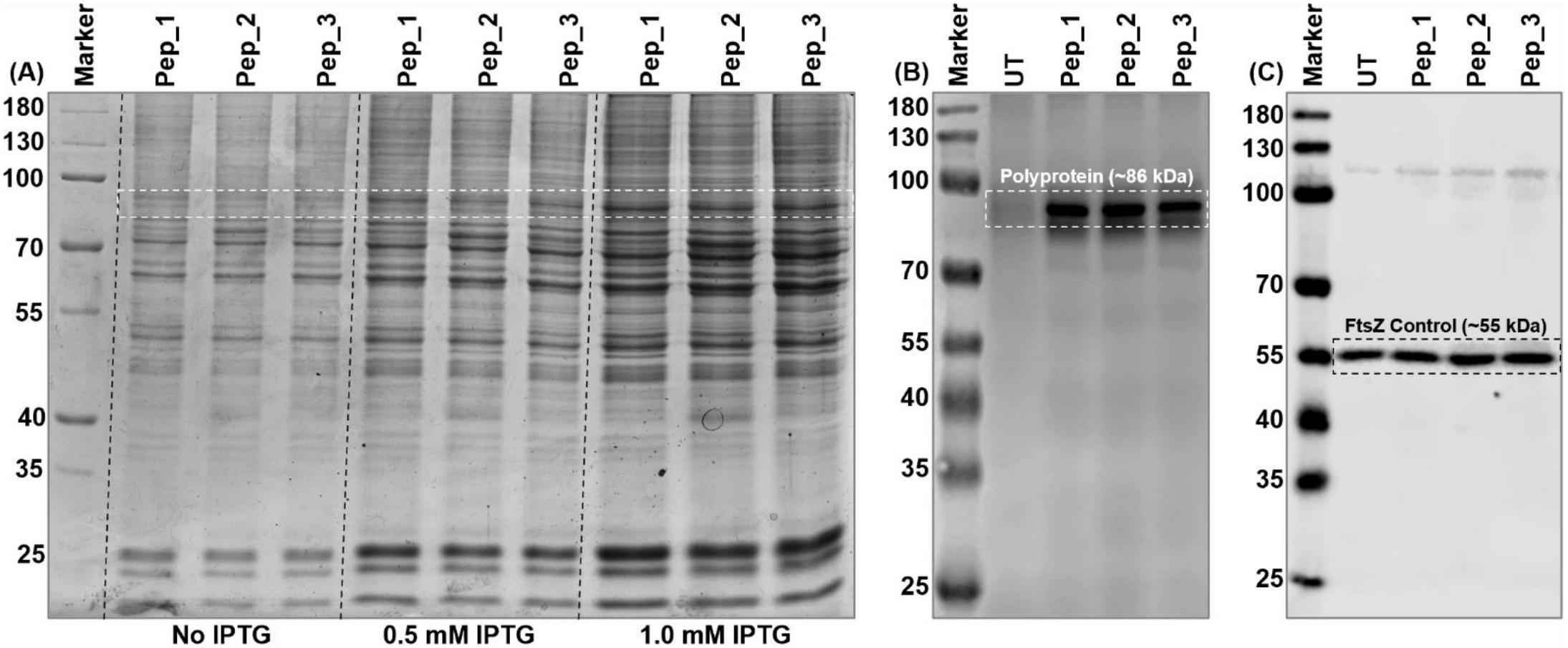
Expression of the three SaltEnPep recombinant fusion proteins in response to IPTG. **(A)** Coomassie-stained SDS-PAGE of whole-cell lysates. BL21(DE3) cultures carrying the Pep_1, Pep_2, and Pep_3 plasmids were sampled under the three induction conditions. Lane 1, molecular-weight marker, sizes in kDa on the left (25, 35, 40, 55, 70, 100, 130, 180); remaining lanes, Pep_1, Pep_2, and Pep_3 in three consecutive groups: no IPTG, 0.5 mM IPTG, 1.0 mM IPTG. Dashed boxes enclose the expected fusion-protein region at approximately 86 kDa, the calculated mass of the 781-791 residue fusions; remaining bands are host-protein background. **(B)** Anti-CBD western blot. Lanes: marker, untransformed control (UT), Pep_1, Pep_2, Pep_3. Dashed box and label mark the immunoreactive species annotated Polyprotein (approximately 86 kDa). **(C)** Loading-control blot detecting the bacterial tubulin homologue FtsZ across the same marker, UT, Pep_1, Pep_2, and Pep_3 samples; dashed box and label mark the band annotated FtsZ Control (theoretical size 40-42 kDa, observed size 55 kDa). Panels B and C were probed from a single sample set, and the same molecular-weight marker appears in panels A-C, sizes in kDa throughout. Induction groups printed below the gel in panel A as No IPTG, 0.5 mM IPTG and 1 mM IPTG, separated by vertical dashed lines. Panel A, ten lanes; panels B and C, five each; one representative experiment each; panels show presence and relative enrichment, not absolute abundance.

### 3.4. Intermediate column geometry and extended cleavage maximized peptide recovery

One-factor optimization showed that both physical matrix organization and cleavage chemistry affected recovery (Figure 4B-E). Five-millimetre beads produced the highest purified-peptide fraction among the tested diameters, while a 10-cm bed outperformed 5- and 15-cm configurations. The pH comparison identified 7.5 as the most productive tested cleavage condition, and increasing DTT to 50 mM generated the largest peptide-associated output. Under the combined condition, peptide release accumulated slowly rather than appearing immediately. Pep_1 and Pep_2 reached their maximal measured eluate concentrations at 28 h, whereas Pep_3 peaked at 29 h (Figure 4F-H). Peak values were approximately 34.8 µg mL−1 for Pep_1, 31.5 µg mL−1 for Pep_2, and 30.5 µg mL−1 for Pep_3. The closely spaced 28-, 29-, and 30-h collections showed a short plateau followed by declining recovery at later points. These results defined a working process window of 5-mm beads, a 10-cm bed, pH 7.5, 50 mM DTT, and approximately 28-29 h of static cleavage.

**Figure 4.**
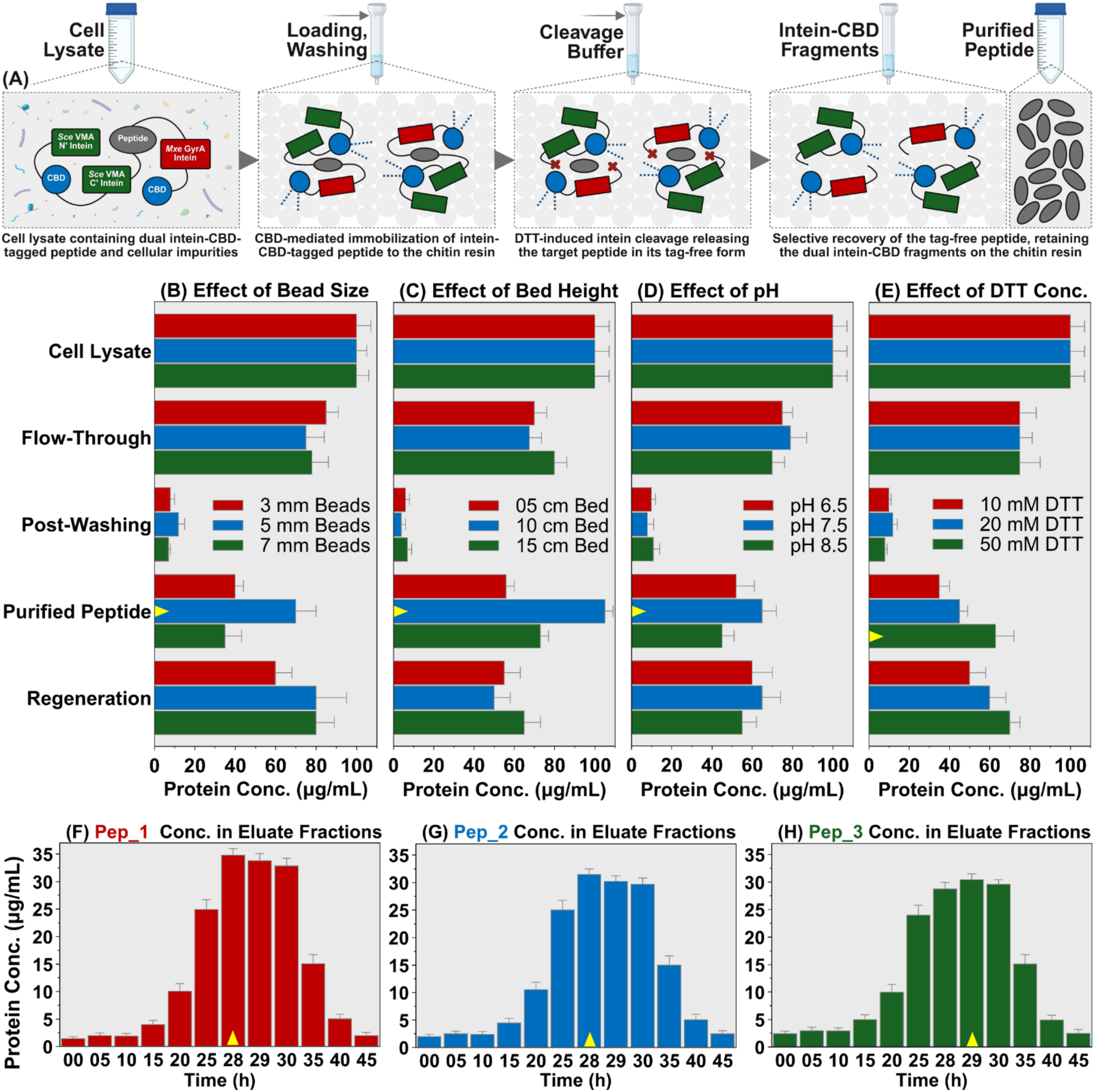
Optimization of chitin-affinity purification and time-recovered peptide yield. **(A)** Schematic of the chitin-affinity workflow: CBD-mediated immobilization of the dual-intein-CBD-tagged fusion from clarified cell lysate, DTT-induced intein cleavage on the column, and selective recovery of the tag-free peptide while the intein-CBD fragments remain chitin-bound. Image was created in BioRender.com. **(B-E)** Horizontal bar plots of protein concentration (µg/mL) across five sequential process fractions (cell lysate, flow-through, post-washing, purified peptide, column regeneration) from three independent biological replicates. (B) Chitin bead diameter: 3 mm (red), 5 mm (blue), 7 mm (green); optimum 5 mm. (C) Column bed height: 5 cm (red), 10 cm (blue), 15 cm (green); optimum 10 cm. (D) Cleavage-buffer pH: 6.5 (red), 7.5 (blue), 8.5 (green); optimum pH 7.5. (E) DTT concentration: 10 mM (red), 20 mM (blue), 50 mM (green); optimum 50 mM. Cell-lysate input was equal across conditions in every panel, and each panel carries an inset key defining its three conditions. The red-blue-green condition series in (B-E) is independent of the peptide color scheme used in (F-H) and in Figures 1, 5, and 6. **(F-H)** Eluate-fraction time courses under the combined optimum for Pep_1 (red), Pep_2 (blue), and Pep_3 (green), sampled at 0, 5, 10, 15, 20, 25, 28, 29, 30, 35, 40, and 45 h; the maxima occur at 28 h in (F) and (G) and at 29 h in (H). The time axis is categorical, so the 28, 29, and 30 h bars occupy the same width as the 5 h intervals. Concentration axes span 0-100 µg/mL in (B-E) and 0-35 µg/mL in (F-H). Each plotted value is the mean of three independently grown, induced, and processed cultures, and error bars show standard deviation across the three biological replicates. Yellow triangles in each panel mark the condition (B-E) or time point (F-H) yielding the highest purified-peptide concentration.

### 3.5. The expressed peptides were recovered with high relative chromatographic purity

Paired UHPLC traces placed the recombinant products within the same peptide-associated retention windows as their synthetic standards (Figure 5). Pep_1 showed a principal signal in the expected window together with several additional peaks, producing a main-peak area estimate of 50.8% (Figure 5A,B). Pep_2 generated a dominant matched signal with fewer secondary components and a relative purity of 92.7% (Figure 5C,D). Pep_3 similarly showed a dominant principal peak, limited background complexity, and a relative purity of 95.4% (Figure 5E,F). Because absorbance axes were scaled independently, peak heights were not compared across peptides. The area percentages also remain operational chromatographic estimates rather than molar purity values, since they were not corrected for different absorptivities or possible co-elution. Nonetheless, standard-sample retention correspondence and the dominant Pep_2 and Pep_3 peaks supported release and recovery of the intended peptide products.

**Figure 5.**
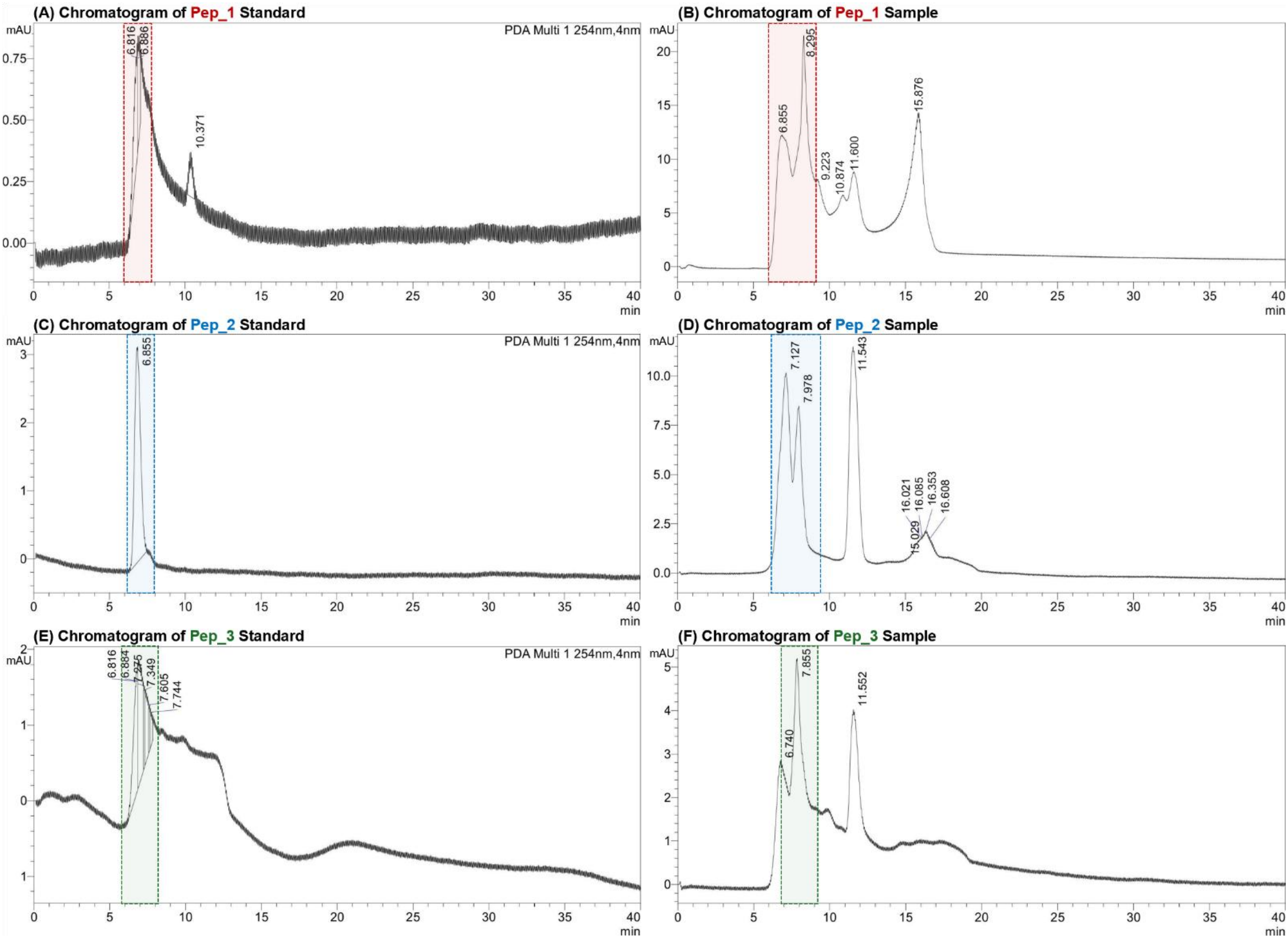
UHPLC analysis of recombinant peptide identity, chromatographic behavior and relative purity. Paired chromatograms compare each synthetic standard with the corresponding purified recombinant product. All traces were acquired with photodiode-array detection at 254 nm, 4 nm bandwidth; plotted as absorbance (mAU) against retention time (min) over the full acquisition range (0-40 min). In every panel, a pair of vertical colored guide lines brackets the peptide-associated retention window, approximately 6 to 9 min. **(A, B)** Pep_1 standard and recombinant sample, red guide lines; the sample trace carries a signal within the bracketed window plus several additional peaks. Main-peak area integration returned a relative purity of 50.8%. **(C, D)** Pep_2 standard and recombinant sample, blue guide lines; strong peak within the bracketed window, fewer secondary signals than Pep_1, relative purity 92.7%. **(E, F)** Pep_3 standard and recombinant sample, green guide lines; retention behavior matches the standard, principal peak dominant, background complexity limited, relative purity 95.4%. Labelled peaks denote the major eluting components in each trace. Purity values are area-percent of the integrated main peak at 254 nm, not annotated on the traces, and uncorrected for differences in molar absorptivity between coeluting species. Absorbance axes are scaled independently per panel over different mAU ranges, so peak heights are not comparable between panels. Standards and samples run under identical gradient and injection conditions; each chromatogram shows a single representative injection from three independently prepared peptide preparations; the recurring secondary signals at approximately 10.9-11.6 min in the recombinant samples (B, D, F) were not identified in this study. No blank-column, buffer-only, or negative-control chromatograms were acquired.

### 3.6. Recombinant peptides increased the NaCl-associated salt score while retaining distinct taste fingerprints

Electronic-tongue profiles distinguish peptides alone, NaCl alone, and peptide-NaCl combinations across the seven-sensor array (Figure 6). Peptides alone occupied the lower salt-score region, whereas every peptide-NaCl formulation shifted above the NaCl control on the salt scale (Figure 6A). Pep_1+NaCl produced the largest shift, followed by Pep_3+NaCl and Pep_2+NaCl. Calculated relative increases in instrument-derived salt-associated scores were 77.08% for Pep_1, 70.83% for Pep_3, and 68.75% for Pep_2. Radar geometry showed that this common salt-associated direction was accompanied by peptide-specific changes across the remaining sensors (Figure 6B). Bivariate comparisons separated peptide-NaCl mixtures from peptides alone on salt-versus-sour coordinates, while umami-versus-sour and umami-versus-salt plots demonstrated that secondary taste dimensions did not change uniformly (Figure 6C-E). Pep_1, Pep_2, and Pep_3 therefore behaved as enhancers of the NaCl salt score rather than as direct replacements that independently reproduced the complete NaCl fingerprint. The intact tandem Pep_3 retained substantial activity but did not exceed Pep_1, indicating that sequence concatenation preserved function without creating a simple additive sensory effect.

**Figure 6.**
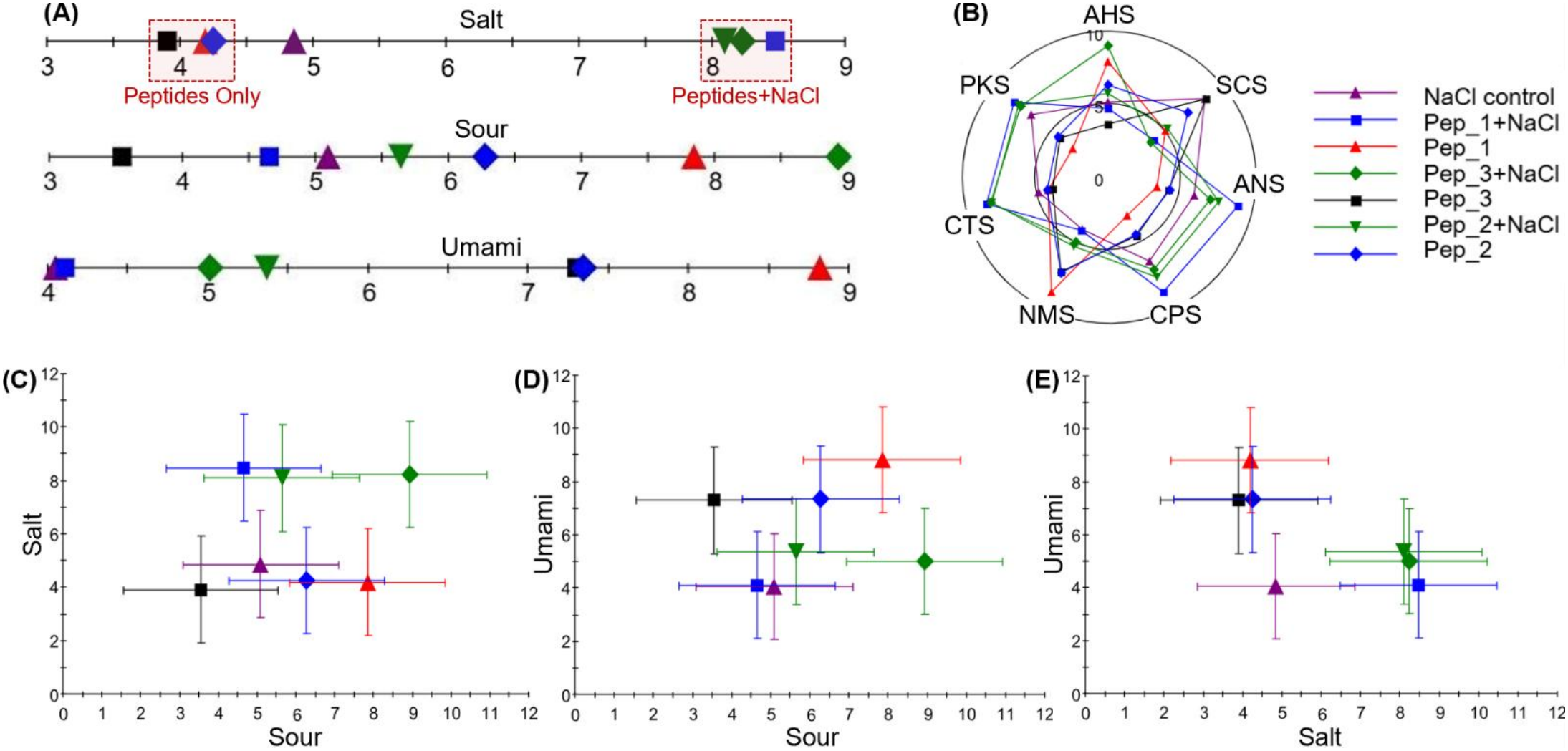
Electronic-tongue characterization of peptide-dependent taste modulation. **(A)** Linear screening scales of salt, sour, and umami scores for the recombinant peptides alone, peptide-NaCl combinations, and the NaCl control, sharing a common score scale per-taste. Symbols: NaCl control (purple upward triangle), Pep_1 (red upward triangle), Pep_1+NaCl (blue square), Pep_2 (blue diamond), Pep_2+NaCl (green downward triangle), Pep_3 (black square), Pep_3+NaCl (green diamond). Peptides alone occupy the lower salt-score region; each peptide-NaCl combination sits above the NaCl control. Sour and umami positions differ between peptides and do not shift uniformly on NaCl addition. **(B)** Radar plot of the seven ASTREE sensor responses (AHS, SCS, ANS, CPS, NMS, CTS, PKS; order as plotted), one polygon per formulation, symbols as in (A). **(C)** Salt score against sour score, separating the peptide-NaCl formulations from the peptides alone. **(D)** Umami score against sour score. **(E)** Umami score against salt score. In (C-E), points are mean scores; horizontal and vertical bars give the standard deviation across two repeated instrumental acquisitions of each formulation (technical duplicates); the plotted points are instrumental measurements, not human panel ratings. Seven formulations throughout: three peptides alone, three peptide-NaCl combinations, NaCl control; symbol and color scheme identical across (A) to (E), with each peptide keeping its identity color in both conditions. All samples were measured on the same sensor array within a single session. Scores are in the arbitrary units returned by the instrument, not concentration equivalents, and not normalized to the NaCl control.

## 4. Discussion

SaltEnPep was developed to address a production problem that is simultaneously molecular, regulatory, biochemical, and sensory. Short taste-active peptides are attractive because they can amplify an existing sodium signal at concentrations far below those of bulk mineral salts, but the same small size that supports receptor interaction complicates microbial manufacture. The central result is therefore not only that three peptides were recovered, but that a defined taste phenotype was carried through a linked design-build-model-process-test workflow. The dual-intein sandwich was designed, on the basis of prior sandwich-fusion systems, to stabilize the target sequence within a larger fusion protein, and the CBD modules connected translation to affinity capture, the induction model defined the promoter operating regime, process optimization identified conditions for release, and UHPLC and electronic-tongue analyses connected product recovery to chemical and functional outputs. This coupling is the systems-level contribution of the study: construct architecture, host expression, translation load, column geometry, cleavage chemistry, purity, and taste response were treated as interacting layers rather than unrelated assays.

Direct expression of very short peptides can produce low yield because exposed termini are readily degraded and minigene translation can disturb bacterial growth (Tenson et al., 1999; Heurgue-Hamard, 2000; Rodríguez et al., 2014; Kaur et al., 2018). The approximately 86-kDa SaltEnPep products transformed each 10- or 20-residue payload into a much larger translated unit. Detection by both Coomassie staining and anti-CBD immunoblotting indicates that all three payloads remained compatible with full-length production. The architecture also differs functionally from a single terminal fusion because it constrains both peptide ends until cleavage. Related tandem-tag and sandwich systems have shown that flanking domains can improve stability and enable controlled recovery of native products (Raducanu et al., 2021; Lamer and Vederas, 2023). Here, the second CBD linked molecular protection to a chitin-based capture step. The approach is modular: the payload sequence can be exchanged while the surrounding expression and purification logic remains constant. However, the current data do not isolate the contribution of each intein or CBD, and future comparisons with single-tag, single-intein, or non-cleaving controls will be required to quantify the benefit conferred by the complete sandwich. The current data therefore demonstrate expression of intact fusion protein, not protection from degradation or superiority over single-tag or single-intein alternatives, and sequence-specific stabilization or reduced translational stress remains a design hypothesis for this system rather than a demonstrated effect.

An alternative approach involves expressing multiple copies of the same peptide in tandem, separated by cleavable linkers, thereby increasing the target peptide payload per translated precursor. However, expression does not necessarily increase proportionally with repeat numbers. Park et al. (1998) reported a decline in YG-1 expression with increasing repeat number, whereas Mollaev et al. (2021) identified an optimum of five repeats for stable AFP expression. Similar reductions in expression have been reported for ultrashort peptide constructs (Zhao et al., 2022), although substantial amounts of purified monomer can still be obtained when the copy number is optimized, as in the hPAB-β system, where the trimer gave the highest expression level among one- to eight-copy constructs (Rao et al., 2005). Repetitive coding sequences may also promote homologous recombination and deletion of repeat units, particularly when extended regions of sequence identity are present (Burghardt et al., 2025). In addition, incomplete cleavage and loss of native termini may compromise the recovery of the intended products. Thus, repeat-based production favours higher-copy payloads when expression and processing are efficient, whereas the sandwich approach prioritizes recovery of individually defined peptide sequences.

The Hill analysis clarified an important distinction between promoter saturation and maximal recoverable product. For the reference parameters, 95% promoter activation occurred at approximately 0.436 mM IPTG, and higher cooperativity lowered this threshold. The model consequently predicts that moving from 0.5 to 1.0 mM IPTG should provide limited additional promoter-level activation. At the same time, the length penalty reduced the effective ceiling for the SaltEnPep fusions to about 0.81 relative units. This term was deliberately phenomenological and was not fitted to expression measurements; it should therefore be read as a comparative design heuristic, not a quantitative estimate of intracellular ribosome allocation. More mechanistic descriptions could incorporate growth rate, plasmid copy number, inducer transport, transcript abundance, codon-specific elongation, inclusion-body formation, and proteolysis (Yildirim and Mackey, 2003; Bintu et al., 2005; Santillán et al., 2007; Siwiak and Zielenkiewicz, 2010; Gorochowski et al., 2016). Even in simplified form, the model prevents a common interpretive error: increasing inducer after promoter saturation cannot compensate indefinitely for downstream constraints. Optimization must instead shift toward expression time, temperature, host physiology, cassette length, solubility, and recovery efficiency.

Purification results reinforced this distributed-control view. Five-millimetre beads likely provided a practical balance between available surface, interstitial flow, and channel resistance, while the 10-cm bed offered greater contact than the shorter column without the transport penalties associated with the 15-cm configuration. Affinity systems are sensitive to matrix geometry because residence time and accessible binding sites jointly determine capture (Bahadir et al., 2013; Omitola et al., 2022). The preference for pH 7.5 and 50 mM DTT is also consistent with cleavage being governed by the chemical environment of the intein rather than by binding alone (Lahiry et al., 2018; Shafiee et al., 2024). In the present workflow, lysate loading and washing were performed under flowing conditions, whereas cleavage was initiated by adding the cleavage buffer, followed by static incubation at room temperature. Consequently, flow rates influenced the loading and washing stages, while the subsequent cleavage period depended on buffer accessibility within the bead matrix, intein accessibility and the release and transport of the cleaved peptide. The highest measured eluate concentrations at 28-29 h indicate delayed product accumulation under the tested conditions, although they do not independently establish cleavage kinetics or completion. This creates a process trade-off: longer incubation improves cleavage to a point, but also increases exposure to degradation, oxidation, contamination, or nonspecific elution. In this protocol these risks attach to specific steps: the 28-29 h static room-temperature incubation gives endogenous proteases and dissolved oxygen extended access to the released peptide, diffusion through the chitin-alginate beads limits the rate at which DTT reaches the immobilized fusion and at which the freed peptide escapes the bead interior, and the loading and washing flow rates determine the residence time available for capture before cleavage begins. Future optimization should therefore use multivariable designs rather than one-factor testing and should measure peptide mass directly across the complete balance of loaded, bound, cleaved, retained, and regenerated fractions.

UHPLC revealed distinct chromatographic profiles despite the shared expression cassette, host, and purification workflow. Pep_2 and Pep_3 produced principal peaks representing more than 90% of integrated absorbance, whereas Pep_1 reached 50.8%. This difference cannot be attributed to peptide sequence alone, particularly because Pep_3 contains the complete Pep_1 sequence yet showed substantially higher apparent purity. The additional signals in the recombinant preparations, including recurring secondary peaks at approximately 10.9-11.6 min indicate the presence of other chromatographic components (Figure 5B,D,F). These may represent co-eluting host-derived compounds, incomplete cleavage, peptide modification, or other process-associated components. No blank-column, buffer-only, or negative-control chromatograms were acquired in this study, and the identities of these components remain undetermined because they were not isolated or characterized by mass spectrometry. Retention agreement with the standards supports the expected product windows, although photodiode-array detection alone cannot confirm molecular identity. LC-MS/MS or accurate-mass analysis would therefore be needed to distinguish intact peptides from truncated, modified, or uncleaved species. Because absorbance scales were independently adjusted and area percentages were uncorrected for molar absorptivity, the values represent relative chromatographic purity rather than directly comparable yields. Although the greater chromatographic complexity of the Pep_1 preparation warrants caution when interpreting its electronic-tongue response, it does not negate the higher instrument-derived salt-associated response observed for the Pep_1-NaCl combination. With 50.8% of the integrated absorbance assigned to the main peak (Section 3.5; Figure 5B), the salt response measured for the Pep_1 preparation can be attributed to the intended peptide only tentatively, because any co-eluting component with independent taste activity would contribute to the same eluate. However, the contribution of individual secondary components to this response cannot be determined from the present data. Overall, product quality likely reflects interactions among peptide composition, cleavage efficiency, matrix effects, and process variation.

Electronic-tongue profiling was employed as an instrumental screening approach to compare the taste-associated responses of the recombinant peptides in the presence and absence of NaCl. This approach has been applied in the characterization of taste-active compounds and saltiness-enhancing peptides, including NQITKPNDVY (Chen et al., 2023a; Cao et al., 2025). Our electronic-tongue measurements demonstrated preservation of the intended phenotype. Each peptide increased the salt-associated score when combined with NaCl, while peptides alone remained in the lower salt region. This pattern supports an enhancer model rather than replacement of sodium by an intrinsically salty compound. Pep_1 produced the largest calculated increase in the instrument-derived salt score, and Pep_3 retained substantial activity without surpassing Pep_1. The result argues against assuming that simple concatenation will yield additive function. Although this approach provides reproducible comparative screening, it does not reproduce human perception, adaptation, aroma-taste integration, or consumer acceptance (Latha and Lakshmi, 2012; Ross, 2021; Cosme et al., 2025; Lee et al., 2025).

Salt-score responses of potentiometric instruments have been correlated with trained-panel saltiness ratings for salt mixtures and fermented foods (Barnett et al., 2019; Jung et al., 2017), but such correlations are instrument-, scoring-procedure-, and matrix-specific. For the present samples, the instrument’s salt score ranks relative salt-associated responses between closely matched aqueous formulations measured in one session and should not be read as a percentage increase in perceived human saltiness or as an achievable sodium-reduction fraction. Controlled sensory panels, dose-response testing, sodium-reduction equivalence, toxicological assessment, and techno-economic analysis are therefore essential before application. Peptide taste depends on charge distribution, hydrophobicity, length, terminal residues, and the geometry through which a sequence contacts taste-relevant proteins or modifies the local ionic environment (Le et al., 2022; Elhadad and Wu, 2025; Li et al., 2025). ENaC-associated mechanisms have been implicated for arginyl peptides, and recent interaction analyses suggest that acidic and basic residues can stabilize peptide contacts with extracellular receptor regions (Xu et al., 2017; Li et al., 2025). Pep_1 contains multiple acidic residues and a C-terminal phenylalanine; Pep_2 contains both polar and charged residues with a terminal tyrosine, and Pep_3 changes spacing and conformational freedom by joining the motifs. The non-additive response is therefore biologically plausible and identifies Pep_3 as a production concept rather than an optimized sensory sequence. Integrating receptor-level computational modelling with peptide design could strengthen the interpretation of sequence-dependent sensory responses and improve the rational selection of candidate saltiness-enhancing peptides.

The broader sensor patterns also show why salt enhancement cannot be evaluated on a single axis. Sour and umami coordinates shifted differently among formulations, reflecting sequence-specific taste fingerprints. Acidic residues that may support salt-enhancing interactions can also contribute sour-associated responses, creating an engineering objective that is inherently multi-criteria (Elhadad and Wu, 2025). A useful next step would combine receptor-informed sequence design with Pareto optimization of salt gain, off-taste minimization, expression stability, cleavage efficiency, and chromatographic purity. Pep_3 additionally offers a modular route for co-producing two motifs that could later be separated enzymatically; because both constituent peptides terminate in aromatic residues, chymotrypsin-compatible processing warrants direct testing. The present study evaluated the intact tandem sequence and therefore does not demonstrate synergy between released Pep_1 and Pep_2. Testing intact Pep_3, enzyme-cleaved products, and equimolar mixtures under identical conditions would resolve whether co-production can deliver a manufacturing advantage while recovering the individual sensory activities.

The sustainability claim of the platform should also be interpreted at the level of the process. Microbial production can reduce dependence on repeated extraction of heterogeneous food proteins, and the use of crustacean-derived chitin converts a side stream into an affinity material. However, sustainability is not guaranteed by biological production alone. Fermentation energy, antibiotic selection, resin preparation, solvent use during UHPLC, DTT consumption, water demand for dialysis, and losses from incomplete capture all contribute to the environmental profile. A rigorous comparison with enzymatic hydrolysis and chemical synthesis will require life-cycle and techno-economic assessment at equivalent product purity and sensory potency. The current workflow provides the variables needed for such an analysis because it records expression ceiling, recovery fractions, cleavage time, and functional output within one process chain. Future iterations could replace antibiotic selection with stable integration, recycle column materials, shorten cleavage, and use food-compatible buffers. These changes would allow optimization against several objectives simultaneously: product mass, purity, saltiness gain, processing time, reagent intensity, and waste generation. Framing these objectives together is essential, because a peptide with excellent receptor activity may still be unsuitable if its expression burden or purification demand is disproportionately high. Economic feasibility will similarly depend on the cost per effective application dose rather than production cost per gram alone. A global survey reported median retail prices of US$15.00/kg, US$2.70/kg, and US$2.90/kg for low-sodium salts in high-, upper-middle-, and lower-middle-income countries, respectively, with prices exceeding those of regular salt (Yin et al., 2021). Although these figures provide market context for sodium-reduction products, they do not establish a direct price benchmark for peptide-based ingredients.

As an approximate planning context rather than a demonstrated cost, bacterial expression of short polypeptides (20-40 residues) has been estimated at roughly 4 EUR per residue, and process-mass-intensity analyses place solid-phase peptide synthesis among the most solvent-intensive manufacturing operations, with an average process mass intensity of about 13,000 (Stráner et al., 2016; Kekessie et al., 2024). A recombinant process for saltiness-enhancing peptides would therefore need fermentation titres, affinity-capture recoveries, and cleavage yields that keep the cost of purified peptide within such benchmarks; none of these was measured here beyond laboratory scale. Likewise, the analytical UHPLC solvent use, laboratory dialysis water consumption, and kanamycin selection characterized here describe the demonstration workflow and cannot be extrapolated unchanged to manufacturing: a prospective process would require antibiotic-free or selection-free strains, scalable buffer exchange such as tangential-flow filtration, validated quality control for residual DTT and bioburden, and full accounting of fermentation energy, reductant demand, and product losses. The process boundary of the present work is the shake-flask expression and single analytical-scale column workflow described above, and no industrial-scale burden is claimed. The present study did not determine peptide-specific mass recovery, batch-level production costs, or a validated food application dose; consequently, the cost per gram and per food application cannot yet be reliably estimated. Future techno-economic assessments should incorporate fermentation productivity, downstream recovery, raw material consumption, energy, labour, and quality-control requirements to establish the commercial competitiveness of the platform.

A further advantage of the integrated workflow is that it creates a measurable route for iterative learning. In the present study, every layer generated a distinct output: plasmid integrity described the build state, the Hill function described regulatory activation, gel and blot signals described fusion accumulation, fraction measurements described recovery, chromatograms described product complexity, and sensor scores described phenotype. In a future cycle, these outputs could be linked through a common quantitative model rather than analysed sequentially. For example, expression measurements collected across inducer concentration, temperature, culture density, and induction time could be used to estimate how promoter activation translates into soluble fusion protein. Mass balances across the column could then estimate capture, cleavage, retention, and loss coefficients for each peptide. Chromatographic purity and salt enhancement could finally be included as quality variables, allowing optimization to distinguish high total protein from high functional peptide yield. This distinction matters because a condition that increases fusion accumulation may also increase aggregation, incomplete cleavage, or contaminant release. A factorial experimental design could identify interactions that one-factor experiments cannot reveal, particularly interactions between bead size, bed height, flow rate, pH, reducing strength, and incubation time. Bayesian or response surface approaches could update predictions as new batches are measured and could rank the next experiments by expected information gain. Such a framework would also expose uncertainty. Replicate variation, sensor drift, standard purity, assay sensitivity, and batch differences could be propagated to final estimates instead of being hidden behind a single optimal condition. The result would be a practical digital representation of the process in which every new experiment improves both production and understanding.

The same logic can guide biological design. Sequence libraries could be screened first for properties associated with salt enhancement, then filtered for expression stability, predicted cleavage compatibility, solubility, and unwanted taste attributes. Candidates would no longer be selected only because they show receptor activity in isolation. They would be selected because the complete production and performance profile is favourable. This is especially relevant for tandem constructs such as Pep_3. Linker length, order of constituent motifs, local charge, terminal accessibility, and cleavage position may each change translation, intein activity, chromatographic behaviour, and receptor interaction. Testing these features systematically could reveal whether tandem production is best used to deliver an intact multifunctional peptide or to produce several peptides that are separated later. Food matrix studies should follow the same structured design. Salt enhancement should be measured across sodium concentration, pH, temperature, fat content, protein content, and storage time, because these variables can alter peptide availability and sensor response. Human panels should then compare perceived salt intensity, aftertaste, liking, and temporal persistence under blind conditions. Linking instrumental and human measurements would show which electronic tongue dimensions predict sensory benefit and which mainly reflect matrix chemistry. Safety and digestion studies should be incorporated early, including peptide stability, potential allergenic source context, breakdown products, and exposure at the intended serving level. By connecting molecular design to process yield, analytical quality, sensory response, and practical use, future SaltEnPep studies can move from demonstration toward a decision framework for selecting peptides that are effective, manufacturable, and suitable for sodium reduction. Integrated evidence will support transparent comparison across future candidate sequences.

Translation to food use will require substantial additional validation. DTT is effective for thiol-induced cleavage but is not an attractive residual component in food ingredients. The dialysis step reduced low-molecular-weight carryover before taste analysis, yet future versions should explore inteins activated by pH, temperature, or salt and should quantify residual reagents explicitly (Elleuche and Pöggeler, 2010; Wood and Camarero, 2014; Lahiry et al., 2018). Peptide stability must also be measured during heating, storage, digestion, and interaction with proteins, lipids, and polysaccharides in realistic matrices (Pei et al., 2022; Ogugua, 2023). Encapsulation or stabilizing formulations may protect activity, but they could alter release and taste kinetics (Aguilar-Toalá et al., 2022). Within these limits, SaltEnPep establishes a modular experimental foundation and identifies the variables that must be coupled in the next optimization cycle.

SaltEnPep demonstrates that very short saltiness-enhancing peptides can be produced through a modular dual-intein sandwich system and recovered as functional products. The workflow linked cassette architecture, quantitative induction analysis, full-length fusion expression, chitin-affinity capture, time-resolved cleavage, chromatographic assessment, and electronic-tongue phenotype. Pep_1 generated the strongest increase in the instrument’s salt-associated score, while Pep_2 and Pep_3 achieved the highest relative chromatographic purities. The intact Pep_3 tandem retained activity but did not produce an additive response, emphasizing that manufacturability and sensory function must be optimized together. Replacing DTT-dependent cleavage, confirming peptide identity by mass spectrometry, testing stability in food matrices, and validating performance with human sensory panels are the next priorities. As a platform rather than a finished ingredient, SaltEnPep provides an adaptable basis for iterative engineering of peptide-enabled sodium-reduction technologies.

## Data Availability

All supporting data are provided within the article and its Supplementary Material. The source code for metabolic modeling is deposited on [GitHub](https://github.com/MERITLabREC/SaltEnPep_MetabolicModeling).

## Author Contributions

**RR:** Conceptualization, Funding Acquisition, Project Administration, Resources, Supervision, Writing-Original Draft; **MA:** Data Curation, Formal Analysis, Investigation, Methodology, Software, Validation, Visualization, Writing-Original Draft; **VDM:** Conceptualization, Funding Acquisition, Project Administration, Resources, Supervision, Writing-Original Draft; **DTR:** Data Curation, Formal Analysis, Investigation, Methodology, Software, Validation, Visualization, Writing-Original Draft; **LS:** Data Curation, Formal Analysis, Investigation, Methodology, Software, Validation, Visualization, Writing-Original Draft; **TBI:** Data Curation, Formal Analysis, Investigation, Methodology, Software, Validation, Visualization, Writing-Original Draft; **SPJ:** Data Curation, Formal Analysis, Investigation, Methodology, Software, Validation, Visualization, Writing-Original Draft; **SSG:** Data Curation, Formal Analysis, Investigation, Methodology, Software, Validation, Visualization, Writing-Original Draft; **AGS:** Data Curation, Formal Analysis, Investigation, Methodology, Software, Validation, Visualization, Writing-Original Draft; **AKM:** Data Curation, Formal Analysis, Investigation, Methodology, Software, Validation, Visualization, Writing-Original Draft; **TS:** Funding Acquisition, Resources, Writing-Original Draft; **SK:** Conceptualization, Funding Acquisition, Project Administration, Resources, Supervision, Visualization, Writing-Original Draft, Writing-Review & Editing. All authors approved the submitted version of the manuscript.

## Acknowledgements

We thank Rajalakshmi Engineering College for providing financial support for this work as part of the 2025 International Genetically Engineered Machine (iGEM) Synthetic Biology Competition. We acknowledge Mr. Anand from the DST-FIST-sponsored (SR/FST/College/1156) Advanced Analytical Instrumentation Laboratory for Biological Sciences, Rajalakshmi Engineering College, for his technical assistance with UHPLC analysis. We also thank Dr. Sudheer Kumar Yannam and Mrs. Keerthana Subramani from the Sensory Instrumentation Facility, Department of Traditional Foods and Applied Nutrition, CSIR Central Food Technological Research Institute (CFTRI), for their technical expertise in electronic tongue analysis. We acknowledge Dr. Saravanan Periyasamy from the Department of Biotechnology, Rajalakshmi Engineering College, and Dr. Niraikulam Ayyadurai from the Biochemistry and Biotechnology Laboratory, CSIR-Central Leather Research Institute (CLRI), for providing essential consumables. We further thank our fellow iGEM team members for their technical support, and the faculty members of the Department of Biotechnology, Rajalakshmi Engineering College, for their constructive comments. We also acknowledge the many individuals who helped shape this work; their contributions are detailed in the [attributions](https://2025.igem.wiki/rec-chennai/attributions) section of our iGEM wiki page.

## Conflict of Interest

Declared none

## Supplementary Materials

Supplementary Material 1: Sequence annotations, and IPTG-induction response modelling

Supplementary Material 2: Read-calling, assembly and alignment of Sanger sequencing data

Supplementary Material 3: Publication license (for figures 1A-C,4A,S1-3) from Biorender.com

## Generative AI Statement

ChatGPT and Grammarly were used solely for code verification, reference management, grammatical correction, and language refinement of author-drafted text. All AI-assisted outputs were reviewed and verified by the authors, who undertake full responsibility for the content, accuracy, originality, interpretations, and conclusions presented here.

## Notes

https://github.com/MERITLabREC/SaltEnPep_MetabolicModeling

### Competing Interest Statement

The authors have declared no competing interest.

