## Supplementary Material 1 for "SaltEnPep: Sandwich Strategy-based Expression and Systems Biology-guided Evaluation of Saltiness-Enhancing Peptides"

### Supplementary Material 1: Sequence annotations, and IPTG-induction response modelling

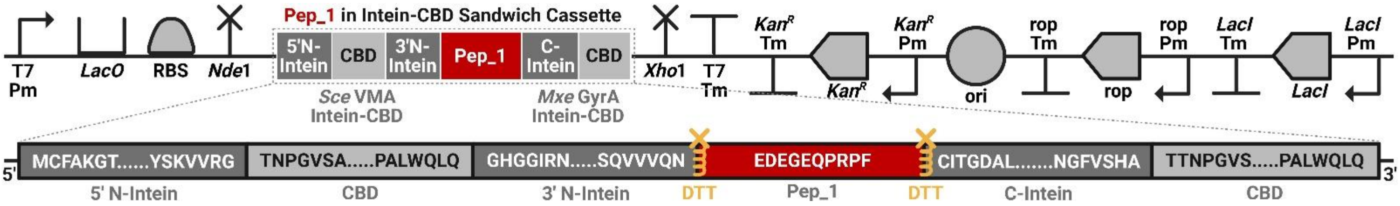


**Figure S1. Linear map of pET expression construct carrying the Pep_1 insert (expected plasmid size 7,338 bp), supporting Figure 1A.** Genetic elements are drawn with SBOL Visual glyphs: promoters as bent arrows, terminators as stem loops, coding sequences as pentagon arrows, origin of replication as a circle, restriction sites as crossed marks. Upper panel, genetic elements 5′ to 3′: T7 promoter (T7 Pm), Lac operator (LacO), ribosome-binding site (RBS) and NdeI site upstream of the intein-CBD sandwich cassette (dashed box); downstream, XhoI site and T7 terminator (T7 Tm). Remaining segments carry plasmid-maintenance elements: kanamycin-resistance gene KanR with promoter (KanR Pm) and terminator (KanR Tm); origin of replication (ori); rop with promoter (rop Pm) and terminator (rop Tm); LacI with promoter (LacI Pm) and terminator (LacI Tm). NdeI and XhoI are the sites used for diagnostic double digestion shown in Figure 1D. Lower panel: cassette expanded and translated, N-terminal to C-terminal; grey blocks show boundary residues of each annotated domain (5′ N-intein, CBD, 3′ N-intein, peptide insert, C-intein, CBD); red block marks the Pep_1 insert (EDEGEQPRPF; 30 bp, 10 residues). Yellow spiral symbols labelled DTT mark two thiol-induced cleavage sites at the intein junctions flanking the peptide; cleavage at these sites releases Pep_1 with native termini while intein-CBD fragments remain chitin-bound (Section 2.6; Figure 4A). Image was created in BioRender.com. Complete annotated nucleotide (2,346 bp) and amino-acid (781 residues, 86.005 kDa) sequences of the expression cassette are listed below:

#### Nucleotide Sequence (2,346 bp):

ATGTGCTTTGCCAAGGGTACCAATGTTTTAATGGCGGATGGGTCTATTGAATGTATTGAAAACATTGAGGTTGGTAATAAGG
TCATGGGTAAAGATGGCAGACCTCGTGAGGTAATTAAATTGCCCAGAGGAAGAGAAACTATGTACAGCGTCGTGCAGAAAA
GTCAGCACAGAGCCCACAAAAGTGACTCAAGTCGTGAAGTGCCAGAATTACTCAAGTTTACGTGTAATGCGACCCATGAGT
TGGTTGTTAGAACACCTCGTAGTGTCCGCCGTTTGTCTCGTACCATTAAGGGTGTCGAATATTTTGAAGTTATTACTTTTGAG
ATGGGCCAAAAGAAAGCCCCCGACGGTAGAATTGTTGAGCTTGTCAAGGAAGTTTCAAAGAGCTACCCAATATCTGAGGGG
CCTGAGAGAGCCAACGAATTAGTAGAATCCTATAGAAAGGCTTCAAATAAAGCCTATTTTGAGTGGACTATTGAGGCCAGG
GACCTTTCTCTGTTGGGTTCCCATGTTCGTAAAGCTACCTACCAGACTTACGCTCCAATTCTTTATGAGAATGACCACTTTTTC
GACTACATGCAAAAAAGTAAGTTTCATCTCACCATTGAAGGTCCAAAAGTACTTGCTTATTTACTTGGTTTATGGATTGGTGA
TGGATTGTCTGACAGGGCAACTTTTTCGGTTGATTCCAGAGATACTTCTTTGATGGAACGTGTTACTGAATATGCTGAAAAGT
TGAATTTGTGCGCCGAGTATAAGGACAGAAAAGAACCACAAGTTGCCAAAACTGTTAATTTGTACTCTAAAGTTGTCAGAGG
TGCCAGCACAAATCCTGGTGTATCCGCTTGGCAGGTCAACACAGCTTATACTGCGGGACAATTGGTCACATATAACGGCAA
GACGTATAAATGTTTGCAGCCCCACACCTCCTTGGCAGGATGGGAACCATCCAACGTTCCTGCCTTGTGGCAGCTTCAAGGT
GGCCACGGTGGTATTCGCAATAATCTTAATACTGAGAATCCATTATGGGACGCTATTGTTGGCTTAGGATTCTTGAAGGACG
GTGTCAAAAATATTCCTTCTTTCTTGTCTACGGACAATATCGGTACTCGTGAAACATTTCTTGCTGGTCTAATTGATTCTGATG
GCTATGTTACTGATGAGCATGGTATTAAAGCAACAATAAAGACAATTCATACTTCTGTCAGAGATGGTTTGGTTTCCCTTGCT
CGTTCTTTAGGCTTAGTAGTCTCGGTTAACGCAGAACCTGCTAAGGTTGACATGAATGTCACCAAACATAAAATTAGTTATGC
TATTTATATGTCTGGTGGAGATGTTTTGCTTAACGTTCTTTCGAAGTGTGCTGGCTCTAAAAAATTCAGGCCTGCTCCCGCCG
CTGCTTTTGCACGTGAGTGCCGCGGATTTTATTTCGAGTTACAAGAATTGAAGGAAGATGATTATTATGGGATTACTTTATCT
GATGATTCTGATCATCAGTTTTTGCTTGGATCTCAGGTTGTTGTACAGAACGAGGACGAAGGCGAACAGCCGCGCCCGTTTT
GCATCACGGGAGATGCACTGGTTGCCCTACCCGAGGGCGAGTCGGTACGCATCGCCGACATCGTGCCGGGTGCGCGGCCC
AACAGTGACAACGCCATCGACCTGAAAGTCCTTGACCGGCATGGCAATCCCGTGCTCGCCGACCGGCTGTTCCACTCCGGC
GAGCATCCGGTGTACACGGTGCGTACGGTCGAAGGTCTGCGTGTGACGGGCACCGCGAACCACCCGTTGTTGTGTTTGGTC
GACGTCGCCGGGGTGCCGACCCTGCTGTGGAAGCTGATCGACGAAATCAAGCCGGGCGATTACGCGGTGATTCAACGCAG
CGCATTCAGCGTCGACTGTGCAGGTTTTGCCCGCGGGAAACCCGAATTTGCGCCCACAACCTACACAGTCGGCGTCCCTGG
ACTGGTGCGTTTCTTGGAAGCACACCACCGGGACCCGGACGCCCAAGCTATCGCCGACGAGCTGACCGACGGGCGGTTCT
ACTACGCGAAAGTCGCCAGTGTCACCGACGCTGGCGTGCAGCCGGTGTATAGCCTTCGTGTCGACACGGCAGACCACGCG
TTTATCACGAACGGGTTCGTCAGCCACGCTACTGGCCTCACTGGTCTGAACTCAGGCCTCACGACAAATCCTGGTGTATCCG
CTTGGCAGGTCAACACAGCTTATACTGCGGGACAATTGGTCACATATAACGGCAAGACGTATAAATGTTTGCAGCCCCACA
CCTCCTTGGCAGGATGGGAACCATCCAACGTTCCTGCCTTGTGGCAGCTTCAATAA

#### Amino Acid Sequence (781 Residues; 86.005 kDa):

MCFAKGTNVLMADGSIECIENIEVGNKVMGKDGRPREVIKLPRGRETMYSVVQKSQHRAHKSDSSREVPELLKFTCNATHELVVR
TPRSVRRLSRTIKGVEYFEVITFEMGQKKAPDGRIVELVKEVSKSYPISEGPERANELVESYRKASNKAYFEWTIEARDLSLLGSHV
RKATYQTYAPILYENDHFFDYMQKSKFHLTIEGPKVLAYLLGLWIGDGLSDRATFSVDSRDTSLMERVTEYAEKLNLCAEYKDRKE
PQVAKTVNLYSKVVRGASTNPGVSAWQVNTAYTAGQLVTYNGKTYKCLQPHTSLAGWEPSNVPALWQLQGGHGGIRNNLNTEN
PLWDAIVGLGFLKDGVKNIPSFLSTDNIGTRETFLAGLIDSDGYVTDEHGIKATIKTIHTSVRDGLVSLARSLGLVVSVNAEPAKVDM
NVTKHKISYAIYMSGGDVLLNVLSKCAGSKKFRPAPAAAFARECRGFYFELQELKEDDYYGITLSDDSDHQFLLGSQVVVQNEDE
GEQPRPFCITGDALVALPEGESVRIADIVPGARPNSDNAIDLKVLDRHGNPVLADRLFHSGEHPVYTVRTVEGLRVTGTANHPLLC
LVDVAGVPTLLWKLIDEIKPGDYAVIQRSAFSVDCAGFARGKPEFAPTTYTVGVPGLVRFLEAHHRDPDAQAIADELTDGRFYYAK
VASVTDAGVQPVYSLRVDTADHAFITNGFVSHATGLTGLNSGLTTNPGVSAWQVNTAYTAGQLVTYNGKTYKCLQPHTSLAGWE
PSNVPALWQLQ

**Legend:** ***Sce* VMA1 N-Intein 5′ Domain, CBD, *Sce* VMA1 N-Intein 3′ Domain, Linker, *Mxe* GyrA intein, Pep_1, Start/stop codons**

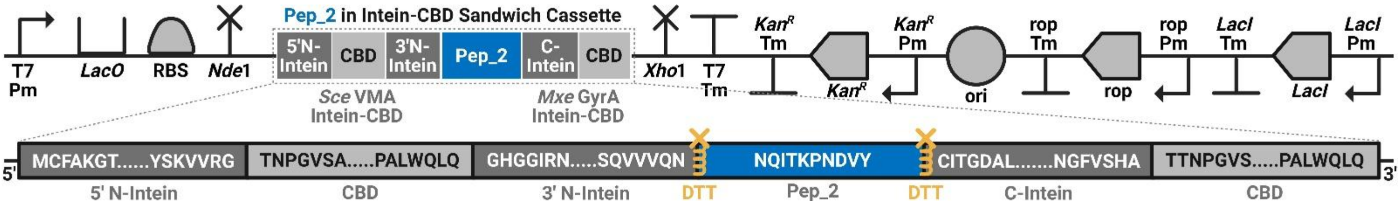


**Figure S2. Linear map of pET expression construct carrying the Pep_2 insert (expected plasmid size 7,338 bp), supporting Figure 1B.** Genetic elements are drawn with SBOL Visual glyphs: promoters as bent arrows, terminators as stem loops, coding sequences as pentagon arrows, origin of replication as a circle, restriction sites as crossed marks. Upper panel, genetic elements 5′ to 3′: T7 promoter (T7 Pm), Lac operator (LacO), ribosome-binding site (RBS) and NdeI site upstream of the intein-CBD sandwich cassette (dashed box); downstream, XhoI site and T7 terminator (T7 Tm). Remaining segments carry plasmid-maintenance elements: kanamycin-resistance gene KanR with promoter (KanR Pm) and terminator (KanR Tm); origin of replication (ori); rop with promoter (rop Pm) and terminator (rop Tm); LacI with promoter (LacI Pm) and terminator (LacI Tm). NdeI and XhoI are the sites used for diagnostic double digestion shown in Figure 1E. Lower panel: cassette expanded and translated, N-terminal to C-terminal; grey blocks show boundary residues of each annotated domain (5′ N-intein, CBD, 3′ N-intein, peptide insert, C-intein, CBD); blue block marks the Pep_2 insert (NQITKPNDVY; 30 bp, 10 residues). Yellow spiral symbols labelled DTT mark two thiol-induced cleavage sites at the intein junctions flanking the peptide; cleavage at these sites releases Pep_2 with native termini while intein-CBD fragments remain chitin-bound (Section 2.6; Figure 4A). Image was created in BioRender.com. Complete annotated nucleotide (2,346 bp) and amino-acid (781 residues, 85.993 kDa) sequences of the expression cassette are listed below:

**Nucleotide Sequence (2,346 bp):**

ATGTGCTTTGCCAAGGGTACCAATGTTTTAATGGCGGATGGGTCTATTGAATGTATTGAAAACATTGAGGTTGGTAATAAGG
TCATGGGTAAAGATGGCAGACCTCGTGAGGTAATTAAATTGCCCAGAGGAAGAGAAACTATGTACAGCGTCGTGCAGAAAA
GTCAGCACAGAGCCCACAAAAGTGACTCAAGTCGTGAAGTGCCAGAATTACTCAAGTTTACGTGTAATGCGACCCATGAGT
TGGTTGTTAGAACACCTCGTAGTGTCCGCCGTTTGTCTCGTACCATTAAGGGTGTCGAATATTTTGAAGTTATTACTTTTGAG
ATGGGCCAAAAGAAAGCCCCCGACGGTAGAATTGTTGAGCTTGTCAAGGAAGTTTCAAAGAGCTACCCAATATCTGAGGGG
CCTGAGAGAGCCAACGAATTAGTAGAATCCTATAGAAAGGCTTCAAATAAAGCCTATTTTGAGTGGACTATTGAGGCCAGG
GACCTTTCTCTGTTGGGTTCCCATGTTCGTAAAGCTACCTACCAGACTTACGCTCCAATTCTTTATGAGAATGACCACTTTTTC
GACTACATGCAAAAAAGTAAGTTTCATCTCACCATTGAAGGTCCAAAAGTACTTGCTTATTTACTTGGTTTATGGATTGGTGA
TGGATTGTCTGACAGGGCAACTTTTTCGGTTGATTCCAGAGATACTTCTTTGATGGAACGTGTTACTGAATATGCTGAAAAGT
TGAATTTGTGCGCCGAGTATAAGGACAGAAAAGAACCACAAGTTGCCAAAACTGTTAATTTGTACTCTAAAGTTGTCAGAGG
TGCCAGCACAAATCCTGGTGTATCCGCTTGGCAGGTCAACACAGCTTATACTGCGGGACAATTGGTCACATATAACGGCAA
GACGTATAAATGTTTGCAGCCCCACACCTCCTTGGCAGGATGGGAACCATCCAACGTTCCTGCCTTGTGGCAGCTTCAAGGT
GGCCACGGTGGTATTCGCAATAATCTTAATACTGAGAATCCATTATGGGACGCTATTGTTGGCTTAGGATTCTTGAAGGACG
GTGTCAAAAATATTCCTTCTTTCTTGTCTACGGACAATATCGGTACTCGTGAAACATTTCTTGCTGGTCTAATTGATTCTGATG
GCTATGTTACTGATGAGCATGGTATTAAAGCAACAATAAAGACAATTCATACTTCTGTCAGAGATGGTTTGGTTTCCCTTGCT
CGTTCTTTAGGCTTAGTAGTCTCGGTTAACGCAGAACCTGCTAAGGTTGACATGAATGTCACCAAACATAAAATTAGTTATGC
TATTTATATGTCTGGTGGAGATGTTTTGCTTAACGTTCTTTCGAAGTGTGCTGGCTCTAAAAAATTCAGGCCTGCTCCCGCCG
CTGCTTTTGCACGTGAGTGCCGCGGATTTTATTTCGAGTTACAAGAATTGAAGGAAGATGATTATTATGGGATTACTTTATCT
GATGATTCTGATCATCAGTTTTTGCTTGGATCTCAGGTTGTTGTACAGAACAACCAAATTACCAAACCTAATGATGTGTATTG
CATCACGGGAGATGCACTGGTTGCCCTACCCGAGGGCGAGTCGGTACGCATCGCCGACATCGTGCCGGGTGCGCGGCCCA
ACAGTGACAACGCCATCGACCTGAAAGTCCTTGACCGGCATGGCAATCCCGTGCTCGCCGACCGGCTGTTCCACTCCGGCG
AGCATCCGGTGTACACGGTGCGTACGGTCGAAGGTCTGCGTGTGACGGGCACCGCGAACCACCCGTTGTTGTGTTTGGTCG
ACGTCGCCGGGGTGCCGACCCTGCTGTGGAAGCTGATCGACGAAATCAAGCCGGGCGATTACGCGGTGATTCAACGCAGC
GCATTCAGCGTCGACTGTGCAGGTTTTGCCCGCGGGAAACCCGAATTTGCGCCCACAACCTACACAGTCGGCGTCCCTGGA
CTGGTGCGTTTCTTGGAAGCACACCACCGGGACCCGGACGCCCAAGCTATCGCCGACGAGCTGACCGACGGGCGGTTCTA
CTACGCGAAAGTCGCCAGTGTCACCGACGCTGGCGTGCAGCCGGTGTATAGCCTTCGTGTCGACACGGCAGACCACGCGT
TTATCACGAACGGGTTCGTCAGCCACGCTACTGGCCTCACTGGTCTGAACTCAGGCCTCACGACAAATCCTGGTGTATCCG
CTTGGCAGGTCAACACAGCTTATACTGCGGGACAATTGGTCACATATAACGGCAAGACGTATAAATGTTTGCAGCCCCACA
CCTCCTTGGCAGGATGGGAACCATCCAACGTTCCTGCCTTGTGGCAGCTTCAATAA

**Amino Acid Sequence (781 Residues; 85.993 kDa):**

MCFAKGTNVLMADGSIECIENIEVGNKVMGKDGRPREVIKLPRGRETMYSVVQKSQHRAHKSDSSREVPELLKFTCNATHELVVR
TPRSVRRLSRTIKGVEYFEVITFEMGQKKAPDGRIVELVKEVSKSYPISEGPERANELVESYRKASNKAYFEWTIEARDLSLLGSHV
RKATYQTYAPILYENDHFFDYMQKSKFHLTIEGPKVLAYLLGLWIGDGLSDRATFSVDSRDTSLMERVTEYAEKLNLCAEYKDRKE
PQVAKTVNLYSKVVRGASTNPGVSAWQVNTAYTAGQLVTYNGKTYKCLQPHTSLAGWEPSNVPALWQLQGGHGGIRNNLNTEN
PLWDAIVGLGFLKDGVKNIPSFLSTDNIGTRETFLAGLIDSDGYVTDEHGIKATIKTIHTSVRDGLVSLARSLGLVVSVNAEPAKVDM
NVTKHKISYAIYMSGGDVLLNVLSKCAGSKKFRPAPAAAFARECRGFYFELQELKEDDYYGITLSDDSDHQFLLGSQVVVQNNQIT
KPNDVYCITGDALVALPEGESVRIADIVPGARPNSDNAIDLKVLDRHGNPVLADRLFHSGEHPVYTVRTVEGLRVTGTANHPLLCL
VDVAGVPTLLWKLIDEIKPGDYAVIQRSAFSVDCAGFARGKPEFAPTTYTVGVPGLVRFLEAHHRDPDAQAIADELTDGRFYYAKV
ASVTDAGVQPVYSLRVDTADHAFITNGFVSHATGLTGLNSGLTTNPGVSAWQVNTAYTAGQLVTYNGKTYKCLQPHTSLAGWEP
SNVPALWQLQ

**Legend: *Sce* VMA1 N-Intein 5′ Domain, CBD, *Sce* VMA1 N-Intein 3′ Domain, Linker, *Mxe* GyrA intein, Pep_2, Start/stop codons**

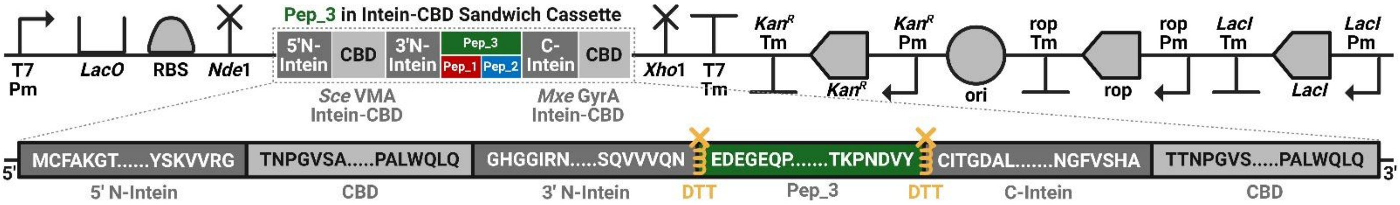


**Figure S3. Linear map of pET expression construct carrying the Pep_3 insert (expected plasmid size 7,368 bp), supporting Figure 1C.** Genetic elements are drawn with SBOL Visual glyphs: promoters as bent arrows, terminators as stem loops, coding sequences as pentagon arrows, origin of replication as a circle, restriction sites as crossed marks. Upper panel, genetic elements 5′ to 3′: T7 promoter (T7 Pm), Lac operator (LacO), ribosome-binding site (RBS) and NdeI site upstream of the intein-CBD sandwich cassette (dashed box); downstream, XhoI site and T7 terminator (T7 Tm). Remaining segments carry plasmid-maintenance elements: kanamycin-resistance gene KanR with promoter (KanR Pm) and terminator (KanR Tm); origin of replication (ori); rop with promoter (rop Pm) and terminator (rop Tm); LacI with promoter (LacI Pm) and terminator (LacI Tm). NdeI and XhoI are the sites used for diagnostic double digestion shown in Figure 1F. Lower panel: cassette expanded and translated, N-terminal to C-terminal; grey blocks show boundary residues of each annotated domain (5′ N-intein, CBD, 3′ N-intein, peptide insert, C-intein, CBD); green block marks the Pep_3 insert, subdivided into red Pep_1 (EDEGEQPRPF) and blue Pep_2 (NQITKPNDVY) sequences in tandem; insert encodes 20 residues (60 bp), and cassette and fusion are 30 bp and 10 residues longer than in Pep_1 and Pep_2 (2,376 bp; 791 residues, 87.178 kDa). Yellow spiral symbols labelled DTT mark two thiol-induced cleavage sites at the intein junctions flanking the peptide; cleavage at these sites releases Pep_3 (as a single intact 20-residue peptide) with native termini while intein-CBD fragments remain chitin-bound (Section 2.6; Figure 4A). Image was created in BioRender.com. Complete annotated nucleotide (2,376 bp) and amino-acid (791 residues, 87.178 kDa) sequences of the expression cassette are listed below:

**Nucleotide Sequence (2,376 bp):**

ATGTGCTTTGCCAAGGGTACCAATGTTTTAATGGCGGATGGGTCTATTGAATGTATTGAAAACATTGAGGTTGGTAATAAGG
TCATGGGTAAAGATGGCAGACCTCGTGAGGTAATTAAATTGCCCAGAGGAAGAGAAACTATGTACAGCGTCGTGCAGAAAA
GTCAGCACAGAGCCCACAAAAGTGACTCAAGTCGTGAAGTGCCAGAATTACTCAAGTTTACGTGTAATGCGACCCATGAGT
TGGTTGTTAGAACACCTCGTAGTGTCCGCCGTTTGTCTCGTACCATTAAGGGTGTCGAATATTTTGAAGTTATTACTTTTGAG
ATGGGCCAAAAGAAAGCCCCCGACGGTAGAATTGTTGAGCTTGTCAAGGAAGTTTCAAAGAGCTACCCAATATCTGAGGGG
CCTGAGAGAGCCAACGAATTAGTAGAATCCTATAGAAAGGCTTCAAATAAAGCCTATTTTGAGTGGACTATTGAGGCCAGG
GACCTTTCTCTGTTGGGTTCCCATGTTCGTAAAGCTACCTACCAGACTTACGCTCCAATTCTTTATGAGAATGACCACTTTTTC
GACTACATGCAAAAAAGTAAGTTTCATCTCACCATTGAAGGTCCAAAAGTACTTGCTTATTTACTTGGTTTATGGATTGGTGA
TGGATTGTCTGACAGGGCAACTTTTTCGGTTGATTCCAGAGATACTTCTTTGATGGAACGTGTTACTGAATATGCTGAAAAGT
TGAATTTGTGCGCCGAGTATAAGGACAGAAAAGAACCACAAGTTGCCAAAACTGTTAATTTGTACTCTAAAGTTGTCAGAGG
TGCCAGCACAAATCCTGGTGTATCCGCTTGGCAGGTCAACACAGCTTATACTGCGGGACAATTGGTCACATATAACGGCAA
GACGTATAAATGTTTGCAGCCCCACACCTCCTTGGCAGGATGGGAACCATCCAACGTTCCTGCCTTGTGGCAGCTTCAAGGT
GGCCACGGTGGTATTCGCAATAATCTTAATACTGAGAATCCATTATGGGACGCTATTGTTGGCTTAGGATTCTTGAAGGACG
GTGTCAAAAATATTCCTTCTTTCTTGTCTACGGACAATATCGGTACTCGTGAAACATTTCTTGCTGGTCTAATTGATTCTGATG
GCTATGTTACTGATGAGCATGGTATTAAAGCAACAATAAAGACAATTCATACTTCTGTCAGAGATGGTTTGGTTTCCCTTGCT
CGTTCTTTAGGCTTAGTAGTCTCGGTTAACGCAGAACCTGCTAAGGTTGACATGAATGTCACCAAACATAAAATTAGTTATGC
TATTTATATGTCTGGTGGAGATGTTTTGCTTAACGTTCTTTCGAAGTGTGCTGGCTCTAAAAAATTCAGGCCTGCTCCCGCCG
CTGCTTTTGCACGTGAGTGCCGCGGATTTTATTTCGAGTTACAAGAATTGAAGGAAGATGATTATTATGGGATTACTTTATCT
GATGATTCTGATCATCAGTTTTTGCTTGGATCTCAGGTTGTTGTACAGAACGAGGACGAAGGCGAACAGCCGCGCCCGTTTA
ACCAAATTACCAAACCTAATGATGTGTATTGCATCACGGGAGATGCACTGGTTGCCCTACCCGAGGGCGAGTCGGTACGCA
TCGCCGACATCGTGCCGGGTGCGCGGCCCAACAGTGACAACGCCATCGACCTGAAAGTCCTTGACCGGCATGGCAATCCC
GTGCTCGCCGACCGGCTGTTCCACTCCGGCGAGCATCCGGTGTACACGGTGCGTACGGTCGAAGGTCTGCGTGTGACGGG
CACCGCGAACCACCCGTTGTTGTGTTTGGTCGACGTCGCCGGGGTGCCGACCCTGCTGTGGAAGCTGATCGACGAAATCAA
GCCGGGCGATTACGCGGTGATTCAACGCAGCGCATTCAGCGTCGACTGTGCAGGTTTTGCCCGCGGGAAACCCGAATTTGC
GCCCACAACCTACACAGTCGGCGTCCCTGGACTGGTGCGTTTCTTGGAAGCACACCACCGGGACCCGGACGCCCAAGCTA
TCGCCGACGAGCTGACCGACGGGCGGTTCTACTACGCGAAAGTCGCCAGTGTCACCGACGCTGGCGTGCAGCCGGTGTAT
AGCCTTCGTGTCGACACGGCAGACCACGCGTTTATCACGAACGGGTTCGTCAGCCACGCTACTGGCCTCACTGGTCTGAAC
TCAGGCCTCACGACAAATCCTGGTGTATCCGCTTGGCAGGTCAACACAGCTTATACTGCGGGACAATTGGTCACATATAAC
GGCAAGACGTATAAATGTTTGCAGCCCCACACCTCCTTGGCAGGATGGGAACCATCCAACGTTCCTGCCTTGTGGCAGCTT
CAATAA

**Amino Acid Sequence (791 Residues; 87.178 kDa):**

MCFAKGTNVLMADGSIECIENIEVGNKVMGKDGRPREVIKLPRGRETMYSVVQKSQHRAHKSDSSREVPELLKFTCNATHELVVR
TPRSVRRLSRTIKGVEYFEVITFEMGQKKAPDGRIVELVKEVSKSYPISEGPERANELVESYRKASNKAYFEWTIEARDLSLLGSHV
RKATYQTYAPILYENDHFFDYMQKSKFHLTIEGPKVLAYLLGLWIGDGLSDRATFSVDSRDTSLMERVTEYAEKLNLCAEYKDRKE
PQVAKTVNLYSKVVRGASTNPGVSAWQVNTAYTAGQLVTYNGKTYKCLQPHTSLAGWEPSNVPALWQLQGGHGGIRNNLNTEN
PLWDAIVGLGFLKDGVKNIPSFLSTDNIGTRETFLAGLIDSDGYVTDEHGIKATIKTIHTSVRDGLVSLARSLGLVVSVNAEPAKVDM
NVTKHKISYAIYMSGGDVLLNVLSKCAGSKKFRPAPAAAFARECRGFYFELQELKEDDYYGITLSDDSDHQFLLGSQVVVQNEDE
GEQPRPFNQITKPNDVYCITGDALVALPEGESVRIADIVPGARPNSDNAIDLKVLDRHGNPVLADRLFHSGEHPVYTVRTVEGLRVT
GTANHPLLCLVDVAGVPTLLWKLIDEIKPGDYAVIQRSAFSVDCAGFARGKPEFAPTTYTVGVPGLVRFLEAHHRDPDAQAIADEL
TDGRFYYAKVASVTDAGVQPVYSLRVDTADHAFITNGFVSHATGLTGLNSGLTTNPGVSAWQVNTAYTAGQLVTYNGKTYKCLQ
PHTSLAGWEPSNVPALWQLQ

**Legend: *Sce* VMA1 N-Intein 5′ Domain, CBD, *Sce* VMA1 N-Intein 3′ Domain, Linker, *Mxe* GyrA intein, Pep_3, Start/stop codons**

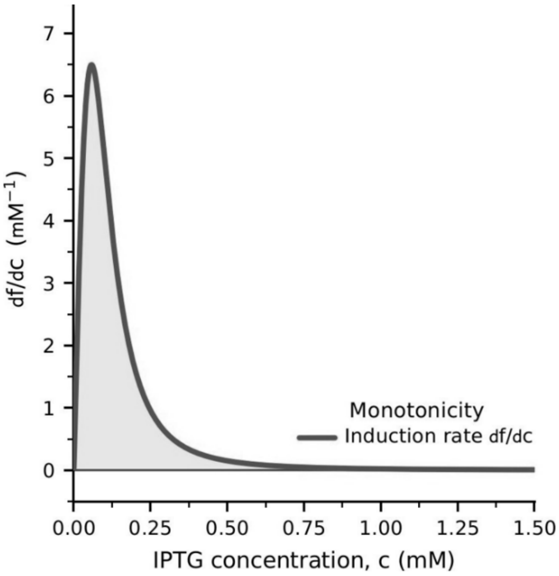


**Figure S4. Induction sensitivity of the modelled Hill response.** First derivative ($df/dc$, $mM^{-1}$) of the normalised induction curve in Figure 2A ($n = 2.0$, $K_{½} = 0.1$ mM), plotted against IPTG concentration $c$ (mM). $df/dc$ peaks at approximately 6.5 $mM^{-1}$ at $c \approx 0.06$ mM, the inflection point of $f(c)$ and the concentration of greatest sensitivity to inducer, then decays towards zero as the response saturates. $df/dc$ remains strictly positive for all non-zero IPTG concentrations within the investigated range, so $f(c)$ increases monotonically with no intrinsic concentration optimum. Shaded area under the curve is a visual aid only and carries no quantitative meaning.
