## Supplementary Material 2 for "SaltEnPep: Sandwich Strategy-based Expression and Systems Biology-guided Evaluation of Saltiness-Enhancing Peptides"

### Supplementary Material 2: Read-calling, assembly and alignment of Sanger sequencing data

Sanger sequencing reads were assembled against the reference sequence in Unipro UGENE v53.1 (Okonechnikov et al., 2012) using the Map Reads to Reference tool (Tools → Sanger Data Analysis → Map Reads to Reference), which performs reference-guided alignment of the reads. The reference sequence (Supplementary Material 1) was imported in FASTA format together with the Sanger sequencing reads in .ab1 format, and the trimming quality threshold was set to 50 so that lower-quality bases were excluded before alignment. Flanking regions were removed by trimming the alignment at the start codon (Edit → Trim Left End) and at the 3′ end (Edit → Trim Right End), and alignment gaps were removed with Edit → Remove All Columns of Gaps, yielding the expected alignment. The final assembly was exported via Alignment → Export Alignments without chromatograms. The consensus sequence was aligned pairwise against the designed inputs from Supplementary Material 1 using Clustal Omega (Sievers et al., 2011) with default parameters. Internal low-quality segments within individual reads (visible as short gap runs in the read alignments) were resolved in the consensus sequence and do not affect the reported identity. Read alignments are provided on pages 02-08 (Pep_1), 10-15 (Pep_2), and 17-23 (Pep_3) of Supplementary Material 2, and the pairwise consensus alignments on pages 09, 16, and 24; the summary below lists read names, coordinates, coverage, and alignment parameters for each construct.

#### Overview of results:

| **Sanger_Sequencing_Pep_1_Insert** | **File Type** | **Coordinate bp** | | **Page No. in Current PDF** |
|---|---|---|---|---|
| **File Names of Individual Read Files** | | **Start** | **End** | |
| Read_Alignment_Pep_1_Insert | Ref | 1 | 2346 | 02-08 |
| A537235_S040348-02_PET-SEQ_F10 | Read | 1 | 659 | |
| A537235_S040348-02_PET-SEQ_D10 | Read | 1670 | 2346 | |
| A537235_S040348-02_S040348_B11 | Read | 484 | 1207 | |
| A537235_S040348-02_S040348_C11 | Read | 1116 | 1838 | |
| A537235_S040348-02_S040348_D11 | Read | 1665 | 2346 | |
| **Descriptions/Sources of Reference and Test Sequences** | | | | |
| Pep_1_Input_Designed | Ref | Supplementary Mat.1, Fig. S1 | | |
| Pep_1_Output_Sequenced | Test | Consensus from above reads | | |
| **Pairwise Alignment Parameters** | **(%)** | **Count** | **Total** | |
| Coverage (against reference) | 100 | 2346 | 2346 | 09 |
| Identity (against reference) | 100 | 2346 | 2346 | |
| Gaps (against reference) | 0 | 0 | 2346 | |

| **Sanger_Sequencing_Pep_2_Insert** | **File Type** | **Coordinate bp** | | **Page No. in Current PDF** |
|---|---|---|---|---|
| **File Names of Individual Read Files** | | **Start** | **End** | |
| Read_Alignment_Pep_2_Insert | Ref | 1 | 2346 | 10-15 |
| A535956_S040348-03_PET-SEQ_C12 | Read | 1 | 620 | |
| A535956_S040348-03_PET-SEQ_D12 | Read | 1680 | 2346 | |
| A535956_S040348-03_S040348_E12 | Read | 495 | 1240 | |
| A535956_S040348-03_S040348_F12 | Read | 1124 | 1833 | |
| **Descriptions/Sources of Reference and Test Sequences** | | | | |
| Pep_2_Input_Designed | Ref | Supplementary Mat.1, Fig. S2 | | |
| Pep_2_Output_Sequenced | Test | Consensus from above reads | | |
| **Pairwise Alignment Parameters** | **(%)** | **Count** | **Total** | |
| Coverage (against reference) | 100 | 2346 | 2346 | 16 |
| Identity (against reference) | 100 | 2346 | 2346 | |
| Gaps (against reference) | 0 | 0 | 2346 | |

| **Sanger_Sequencing_Pep_3_Insert** | **File Type** | **Coordinate bp** | | **Page No. in Current PDF** |
|---|---|---|---|---|
| **File Names of Individual Read Files** | | **Start** | **End** | |
| Read_Alignment_Pep_3_Insert | Ref | 1 | 2376 | 17-23 |
| A535952_S040348-01_PET-SEQ_A11 | Read | 1 | 659 | |
| A535952_S040348-01_PET-SEQ_C11 | Read | 1754 | 2376 | |
| A535952_S040348-01_S040348_E11 | Read | 484 | 1207 | |
| A535952_S040348-01_S040348_G11 | Read | 1105 | 1842 | |
| A535952_S040348-01_S040348_A12 | Read | 1695 | 2376 | |
| **Descriptions/Sources of Reference and Test Sequences** | | | | |
| Pep_3_Input_Designed | Ref | Supplementary Mat.1, Fig. S3 | | |
| Pep_3_Output_Sequenced | Test | Consensus from above reads | | |
| **Pairwise Alignment Parameters** | **(%)** | **Count** | **Total** | |
| Coverage (against reference) | 100 | 2376 | 2376 | 24 |
| Identity (against reference) | 100 | 2376 | 2376 | |
| Gaps (against reference) | 0 | 0 | 2376 | |

```
                                 ....|....| ....|....| ....|....| ....|....| ....|....|
                                         10         20         30         40         50
Read_Alignment_Pep_1_Insert      ATGTGCTTTG CCAAGGGTAC CAATGTTTTA ATGGCGGATG GGTCTATTGA
A537235_S040348-02_PET-SEQ_F10   ATGTGCTTTG CCAAGGGTAC CAATGTTTTA ATGGCGGATG GGTCTATTGA
A537235_S040348-02_PET-SEQ_D10   ---------- ---------- ---------- ---------- ----------
A537235_S040348-02_S040348_B11   ---------- ---------- ---------- ---------- ----------
A537235_S040348-02_S040348_C11   ---------- ---------- ---------- ---------- ----------
A537235_S040348-02_S040348_D11   ---------- ---------- ---------- ---------- ----------

                                 ....|....| ....|....| ....|....| ....|....| ....|....|
                                         60         70         80         90        100
Read_Alignment_Pep_1_Insert      ATGTATTGAA AACATTGAGG TTGGTAATAA GGTCATGGGT AAAGATGGCA
A537235_S040348-02_PET-SEQ_F10   ATGTATTGAA AACATTGAGG TTGGTAATAA GGTCATGGGT AAAGATGGCA
A537235_S040348-02_PET-SEQ_D10   ---------- ---------- ---------- ---------- ----------
A537235_S040348-02_S040348_B11   ---------- ---------- ---------- ---------- ----------
A537235_S040348-02_S040348_C11   ---------- ---------- ---------- ---------- ----------
A537235_S040348-02_S040348_D11   ---------- ---------- ---------- ---------- ----------

                                 ....|....| ....|....| ....|....| ....|....| ....|....|
                                        110        120        130        140        150
Read_Alignment_Pep_1_Insert      GACCTCGTGA GGTAATTAAA TTGCCCAGAG GAAGAGAAAC TATGTACAGC
A537235_S040348-02_PET-SEQ_F10   GACCTCGTGA GGTAATTAAA TTGCCCAGAG GAAGAGAAAC TATGTACAGC
A537235_S040348-02_PET-SEQ_D10   ---------- ---------- ---------- ---------- ----------
A537235_S040348-02_S040348_B11   ---------- ---------- ---------- ---------- ----------
A537235_S040348-02_S040348_C11   ---------- ---------- ---------- ---------- ----------
A537235_S040348-02_S040348_D11   ---------- ---------- ---------- ---------- ----------

                                 ....|....| ....|....| ....|....| ....|....| ....|....|
                                        160        170        180        190        200
Read_Alignment_Pep_1_Insert      GTCGTGCAGA AAAGTCAGCA CAGAGCCCAC AAAAGTGACT CAAGTCGTGA
A537235_S040348-02_PET-SEQ_F10   GTCGTGCAGA AAAGTCAGCA CAGAGCCCAC AAAAGTGACT CAAGTCGTGA
A537235_S040348-02_PET-SEQ_D10   ---------- ---------- ---------- ---------- ----------
A537235_S040348-02_S040348_B11   ---------- ---------- ---------- ---------- ----------
A537235_S040348-02_S040348_C11   ---------- ---------- ---------- ---------- ----------
A537235_S040348-02_S040348_D11   ---------- ---------- ---------- ---------- ----------

                                 ....|....| ....|....| ....|....| ....|....| ....|....|
                                        210        220        230        240        250
Read_Alignment_Pep_1_Insert      AGTGCCAGAA TTACTCAAGT TTACGTGTAA TGCGACCCAT GAGTTGGTTG
A537235_S040348-02_PET-SEQ_F10   AGTGCCAGAA TTACTCAAGT TTACGTGTAA TGCGACCCAT GAGTTGGTTG
A537235_S040348-02_PET-SEQ_D10   ---------- ---------- ---------- ---------- ----------
A537235_S040348-02_S040348_B11   ---------- ---------- ---------- ---------- ----------
A537235_S040348-02_S040348_C11   ---------- ---------- ---------- ---------- ----------
A537235_S040348-02_S040348_D11   ---------- ---------- ---------- ---------- ----------

                                 ....|....| ....|....| ....|....| ....|....| ....|....|
                                        260        270        280        290        300
Read_Alignment_Pep_1_Insert      TTAGAACACC TCGTAGTGTC CGCCGTTTGT CTCGTACCAT TAAGGGTGTC
A537235_S040348-02_PET-SEQ_F10   TTAGAACACC TCGTAGTGTC CGCCGTTTGT CTCGTACCAT TAAGGGTGTC
A537235_S040348-02_PET-SEQ_D10   ---------- ---------- ---------- ---------- ----------
A537235_S040348-02_S040348_B11   ---------- ---------- ---------- ---------- ----------
A537235_S040348-02_S040348_C11   ---------- ---------- ---------- ---------- ----------
A537235_S040348-02_S040348_D11   ---------- ---------- ---------- ---------- ----------

                                 ....|....| ....|....| ....|....| ....|....| ....|....|
                                        310        320        330        340        350
Read_Alignment_Pep_1_Insert      GAATATTTTG AAGTTATTAC TTTTGAGATG GGCCAAAAGA AAGCCCCCGA
A537235_S040348-02_PET-SEQ_F10   GAATATTTTG AAGTTATTAC TTTTGAGATG GGCCAAAAGA AAGCCCCCGA
A537235_S040348-02_PET-SEQ_D10   ---------- ---------- ---------- ---------- ----------
A537235_S040348-02_S040348_B11   ---------- ---------- ---------- ---------- ----------
A537235_S040348-02_S040348_C11   ---------- ---------- ---------- ---------- ----------
A537235_S040348-02_S040348_D11   ---------- ---------- ---------- ---------- ----------
```

```
                                  ....|....| ....|....| ....|....| ....|....| ....|....|
                                          360        370        380        390        400
Read_Alignment_Pep_1_Insert       CGGTAGAATT GTTGAGCTTG TCAAGGAAGT TTCAAAGAGC TACCCAATAT
A537235_S040348-02_PET-SEQ_F10    CGGTAGAATT GTTGAGCTTG TCAAGGAAGT TTCAAAGAGC TACCCAATAT
A537235_S040348-02_PET-SEQ_D10    ---------- ---------- ---------- ---------- ----------
A537235_S040348-02_S040348_B11    ---------- ---------- ---------- ---------- ----------
A537235_S040348-02_S040348_C11    ---------- ---------- ---------- ---------- ----------
A537235_S040348-02_S040348_D11    ---------- ---------- ---------- ---------- ----------


                                  ....|....| ....|....| ....|....| ....|....| ....|....|
                                          410        420        430        440        450
Read_Alignment_Pep_1_Insert       CTGAGGGGCC TGAGAGAGCC AACGAATTAG TAGAATCCTA TAGAAAGGCT
A537235_S040348-02_PET-SEQ_F10    CTGAGGGGCC TGAGAGAGCC AACGAATTAG TAGAATCCTA TAGAAAGGCT
A537235_S040348-02_PET-SEQ_D10    ---------- ---------- ---------- ---------- ----------
A537235_S040348-02_S040348_B11    ---------- ---------- ---------- ---------- ----------
A537235_S040348-02_S040348_C11    ---------- ---------- ---------- ---------- ----------
A537235_S040348-02_S040348_D11    ---------- ---------- ---------- ---------- ----------


                                  ....|....| ....|....| ....|....| ....|....| ....|....|
                                          460        470        480        490        500
Read_Alignment_Pep_1_Insert       TCAAATAAAG CCTATTTTGA GTGGACTATT GAGGCCAGGG ACCTTTCTCT
A537235_S040348-02_PET-SEQ_F10    TCAAATAAAG CCTATTTTGA GTGGACTATT GAGGCCAGGG ACCTTTCTCT
A537235_S040348-02_PET-SEQ_D10    ---------- ---------- ---------- ---------- ----------
A537235_S040348-02_S040348_B11    ---------- ---------- ---------- ---GCCAGGG ACCTTTCTCT
A537235_S040348-02_S040348_C11    ---------- ---------- ---------- ---------- ----------
A537235_S040348-02_S040348_D11    ---------- ---------- ---------- ---------- ----------


                                  ....|....| ....|....| ....|....| ....|....| ....|....|
                                          510        520        530        540        550
Read_Alignment_Pep_1_Insert       GTTGGGTTCC CATGTTCGTA AAGCTACCTA CCAGACTTAC GCTCCAATTC
A537235_S040348-02_PET-SEQ_F10    GTTGGGTTCC CATGTTCGTA AAGCTACCTA CCAGACTTAC GCTCCAATTC
A537235_S040348-02_PET-SEQ_D10    ---------- ---------- ---------- ---------- ----------
A537235_S040348-02_S040348_B11    GTTGGGTTCC CATGTTCGTA AAGCTACCTA CCAGACTTAC GCTCCAATTC
A537235_S040348-02_S040348_C11    ---------- ---------- ---------- ---------- ----------
A537235_S040348-02_S040348_D11    ---------- ---------- ---------- ---------- ----------


                                  ....|....| ....|....| ....|....| ....|....| ....|....|
                                          560        570        580        590        600
Read_Alignment_Pep_1_Insert       TTTATGAGAA TGACCACTTT TTCGACTACA TGCAAAAAAG TAAGTTTCAT
A537235_S040348-02_PET-SEQ_F10    TTTATGAGAA TGACCACTTT TTCGACTACA TGCAAAAAAG TAAGTTTCAT
A537235_S040348-02_PET-SEQ_D10    ---------- ---------- ---------- ---------- ----------
A537235_S040348-02_S040348_B11    TTTATGAGAA TGACCACTTT TTCGACTACA TGCAAAAAAG TAAGTTTCAT
A537235_S040348-02_S040348_C11    ---------- ---------- ---------- ---------- ----------
A537235_S040348-02_S040348_D11    ---------- ---------- ---------- ---------- ----------


                                  ....|....| ....|....| ....|....| ....|....| ....|....|
                                          610        620        630        640        650
Read_Alignment_Pep_1_Insert       CTCACCATTG AAGGTCCAAA AGTACTTGCT TATTTACTTG GTTTATGGAT
A537235_S040348-02_PET-SEQ_F10    CTCACCATTG AAGGTCCAAA AGTACTTGCT TATTTACTTG GTTTATGGAT
A537235_S040348-02_PET-SEQ_D10    ---------- ---------- ---------- ---------- ----------
A537235_S040348-02_S040348_B11    CTCACCATTG AAGGTCCAAA AGTACTTGCT TATTTACTTG GTTTATGGAT
A537235_S040348-02_S040348_C11    ---------- ---------- ---------- ---------- ----------
A537235_S040348-02_S040348_D11    ---------- ---------- ---------- ---------- ----------


                                  ....|....| ....|....| ....|....| ....|....| ....|....|
                                          660        670        680        690        700
Read_Alignment_Pep_1_Insert       TGGTGATGGA TTGTCTGACA GGGCAACTTT TTCGGTTGAT TCCAGAGATA
A537235_S040348-02_PET-SEQ_F10    TGGTGATGG- ---------- ---------- ---------- ----------
A537235_S040348-02_PET-SEQ_D10    ---------- ---------- ---------- ---------- ----------
A537235_S040348-02_S040348_B11    TGGTGATGGA TTGTCTGACA GGGCAACTTT TTCGGTTGAT TCCAGAGATA
A537235_S040348-02_S040348_C11    ---------- ---------- ---------- ---------- ----------
A537235_S040348-02_S040348_D11    ---------- ---------- ---------- ---------- ----------
```

```
                                 ....|....| ....|....| ....|....| ....|....| ....|....|
                                         710        720        730        740        750
Read_Alignment_Pep_1_Insert      CTTCTTTGAT GGAACGTGTT ACTGAATATG CTGAAAAGTT GAATTTGTGC
A537235_S040348-02_PET-SEQ_F10   ---------- ---------- ---------- ---------- ----------
A537235_S040348-02_PET-SEQ_D10   ---------- ---------- ---------- ---------- ----------
A537235_S040348-02_S040348_B11   CTTCTTTGAT GGAACGTGTT ACTGAATATG CTGAAAAGTT GAATTTGTGC
A537235_S040348-02_S040348_C11   ---------- ---------- ---------- ---------- ----------
A537235_S040348-02_S040348_D11   ---------- ---------- ---------- ---------- ----------

                                 ....|....| ....|....| ....|....| ....|....| ....|....|
                                         760        770        780        790        800
Read_Alignment_Pep_1_Insert      GCCGAGTATA AGGACAGAAA AGAACCACAA GTTGCCAAAA CTGTTAATTT
A537235_S040348-02_PET-SEQ_F10   ---------- ---------- ---------- ---------- ----------
A537235_S040348-02_PET-SEQ_D10   ---------- ---------- ---------- ---------- ----------
A537235_S040348-02_S040348_B11   GCCGAGTATA AGGACAGAAA AGAACCACAA GTTGCCAAAA CTGTTAATTT
A537235_S040348-02_S040348_C11   ---------- ---------- ---------- ---------- ----------
A537235_S040348-02_S040348_D11   ---------- ---------- ---------- ---------- ----------

                                 ....|....| ....|....| ....|....| ....|....| ....|....|
                                         810        820        830        840        850
Read_Alignment_Pep_1_Insert      GTACTCTAAA GTTGTCAGAG GTGCCAGCAC AAATCCTGGT GTATCCGCTT
A537235_S040348-02_PET-SEQ_F10   ---------- ---------- ---------- ---------- ----------
A537235_S040348-02_PET-SEQ_D10   ---------- ---------- ---------- ---------- ----------
A537235_S040348-02_S040348_B11   GTACTCTAAA GTTGTCAGAG GTGCCAGCAC AAATCCTGGT GTATCCGCTT
A537235_S040348-02_S040348_C11   ---------- ---------- ---------- ---------- ----------
A537235_S040348-02_S040348_D11   ---------- ---------- ---------- ---------- ----------

                                 ....|....| ....|....| ....|....| ....|....| ....|....|
                                         860        870        880        890        900
Read_Alignment_Pep_1_Insert      GGCAGGTCAA CACAGCTTAT ACTGCGGGAC AATTGGTCAC ATATAACGGC
A537235_S040348-02_PET-SEQ_F10   ---------- ---------- ---------- ---------- ----------
A537235_S040348-02_PET-SEQ_D10   ---------- ---------- ---------- ---------- ----------
A537235_S040348-02_S040348_B11   GGCAGGTCAA CACAGCTTAT ACTGCGGGAC AATTGGTCAC ATATAACGGC
A537235_S040348-02_S040348_C11   ---------- ---------- ---------- ---------- ----------
A537235_S040348-02_S040348_D11   ---------- ---------- ---------- ---------- ----------

                                 ....|....| ....|....| ....|....| ....|....| ....|....|
                                         910        920        930        940        950
Read_Alignment_Pep_1_Insert      AAGACGTATA AATGTTTGCA GCCCCACACC TCCTTGGCAG GATGGGAACC
A537235_S040348-02_PET-SEQ_F10   ---------- ---------- ---------- ---------- ----------
A537235_S040348-02_PET-SEQ_D10   ---------- ---------- ---------- ---------- ----------
A537235_S040348-02_S040348_B11   AAGACGTATA AATGTTTGCA GCCCCACACC TCCTTGGCAG GATGGGAACC
A537235_S040348-02_S040348_C11   ---------- ---------- ---------- ---------- ----------
A537235_S040348-02_S040348_D11   ---------- ---------- ---------- ---------- ----------

                                 ....|....| ....|....| ....|....| ....|....| ....|....|
                                         960        970        980        990        1000
Read_Alignment_Pep_1_Insert      ATCCAACGTT CCTGCCTTGT GGCAGCTTCA AGGTGGCCAC GGTGGTATTC
A537235_S040348-02_PET-SEQ_F10   ---------- ---------- ---------- ---------- ----------
A537235_S040348-02_PET-SEQ_D10   ---------- ---------- ---------- ---------- ----------
A537235_S040348-02_S040348_B11   ATCCAACGTT CCTGCCTTGT GGCAGCTTCA AGGTGGCCAC GGTGGTATTC
A537235_S040348-02_S040348_C11   ---------- ---------- ---------- ---------- ----------
A537235_S040348-02_S040348_D11   ---------- ---------- ---------- ---------- ----------

                                 ....|....| ....|....| ....|....| ....|....| ....|....|
                                         1010       1020       1030       1040       1050
Read_Alignment_Pep_1_Insert      GCAATAATCT TAATACTGAG AATCCATTAT GGGACGCTAT TGTTGGCTTA
A537235_S040348-02_PET-SEQ_F10   ---------- ---------- ---------- ---------- ----------
A537235_S040348-02_PET-SEQ_D10   ---------- ---------- ---------- ---------- ----------
A537235_S040348-02_S040348_B11   GCAATAATCT TAATACTGAG AATCCATTAT GGGACGCTAT TGTTGGCTTA
A537235_S040348-02_S040348_C11   ---------- ---------- ---------- ---------- ----------
A537235_S040348-02_S040348_D11   ---------- ---------- ---------- ---------- ----------
```

```
                                 ....|....| ....|....| ....|....| ....|....| ....|....|
                                         1060       1070       1080       1090       1100
Read_Alignment_Pep_1_Insert      GGATTCTTGA AGGACGGTGT CAAAAATATT CCTTCTTTCT TGTCTACGGA
A537235_S040348-02_PET-SEQ_F10   ---------- ---------- ---------- ---------- ----------
A537235_S040348-02_PET-SEQ_D10   ---------- ---------- ---------- ---------- ----------
A537235_S040348-02_S040348_B11   GGATTCTTGA AGGACGGTGT CAAAAATATT CCTTCTTTCT TGTCTACGGA
A537235_S040348-02_S040348_C11   ---------- ---------- ---------- ---------- ----------
A537235_S040348-02_S040348_D11   ---------- ---------- ---------- ---------- ----------


                                 ....|....| ....|....| ....|....| ....|....| ....|....|
                                         1110       1120       1130       1140       1150
Read_Alignment_Pep_1_Insert      CAATATCGGT ACTCGTGAAA CATTTCTTGC TGGTCTAATT GATTCTGATG
A537235_S040348-02_PET-SEQ_F10   ---------- ---------- ---------- ---------- ----------
A537235_S040348-02_PET-SEQ_D10   ---------- ---------- ---------- ---------- ----------
A537235_S040348-02_S040348_B11   CAATATCGGT ACTCGTGAAA CATTTCTTGC TGGTCTAATT GATTCTGATG
A537235_S040348-02_S040348_C11   ---------- -----TGAAA CATTTCTTGC TGGTCTAATT GATTCTGATG
A537235_S040348-02_S040348_D11   ---------- ---------- ---------- ---------- ----------


                                 ....|....| ....|....| ....|....| ....|....| ....|....|
                                         1160       1170       1180       1190       1200
Read_Alignment_Pep_1_Insert      GCTATGTTAC TGATGAGCAT GGTATTAAAG CAACAATAAA GACAATTCAT
A537235_S040348-02_PET-SEQ_F10   ---------- ---------- ---------- ---------- ----------
A537235_S040348-02_PET-SEQ_D10   ---------- ---------- ---------- ---------- ----------
A537235_S040348-02_S040348_B11   GCTATGTTAC TGATGAGCAT GGTATTAAAG CAACAATAAA GACAATTCAT
A537235_S040348-02_S040348_C11   GCTATGTTAC TGATGAGCAT GGTATTAAAG CAACAATAAA GACAATTCAT
A537235_S040348-02_S040348_D11   ---------- ---------- ---------- ---------- ----------


                                 ....|....| ....|....| ....|....| ....|....| ....|....|
                                         1210       1220       1230       1240       1250
Read_Alignment_Pep_1_Insert      ACTTCTGTCA GAGATGGTTT GGTTTCCCTT GCTCGTTCTT TAGGCTTAGT
A537235_S040348-02_PET-SEQ_F10   ---------- ---------- ---------- ---------- ----------
A537235_S040348-02_PET-SEQ_D10   ---------- ---------- ---------- ---------- ----------
A537235_S040348-02_S040348_B11   ACTTCTG--- ---------- ---------- ---------- ----------
A537235_S040348-02_S040348_C11   ACTTCTGTCA GAGATGGTTT GGTTTCCCTT GCTCGTTCTT TAGGCTTAGT
A537235_S040348-02_S040348_D11   ---------- ---------- ---------- ---------- ----------


                                 ....|....| ....|....| ....|....| ....|....| ....|....|
                                         1260       1270       1280       1290       1300
Read_Alignment_Pep_1_Insert      AGTCTCGGTT AACGCAGAAC CTGCTAAGGT TGACATGAAT GTCACCAAAC
A537235_S040348-02_PET-SEQ_F10   ---------- ---------- ---------- ---------- ----------
A537235_S040348-02_PET-SEQ_D10   ---------- ---------- ---------- ---------- ----------
A537235_S040348-02_S040348_B11   ---------- ---------- ---------- ---------- ----------
A537235_S040348-02_S040348_C11   AGTCTCGGTT AACGCAGAAC CTGCTAAGGT TGACATGAAT GTCACCAAAC
A537235_S040348-02_S040348_D11   ---------- ---------- ---------- ---------- ----------


                                 ....|....| ....|....| ....|....| ....|....| ....|....|
                                         1310       1320       1330       1340       1350
Read_Alignment_Pep_1_Insert      ATAAAATTAG TTATGCTATT TATATGTCTG GTGGAGATGT TTTGCTTAAC
A537235_S040348-02_PET-SEQ_F10   ---------- ---------- ---------- ---------- ----------
A537235_S040348-02_PET-SEQ_D10   ---------- ---------- ---------- ---------- ----------
A537235_S040348-02_S040348_B11   ---------- ---------- ---------- ---------- ----------
A537235_S040348-02_S040348_C11   ATAAAATTAG TTATGCTATT TATATGTCTG GTGGAGATGT TTTGCTTAAC
A537235_S040348-02_S040348_D11   ---------- ---------- ---------- ---------- ----------


                                 ....|....| ....|....| ....|....| ....|....| ....|....|
                                         1360       1370       1380       1390       1400
Read_Alignment_Pep_1_Insert      GTTCTTTCGA AGTGTGCTGG CTCTAAAAAA TTCAGGCCTG CTCCCGCCGC
A537235_S040348-02_PET-SEQ_F10   ---------- ---------- ---------- ---------- ----------
A537235_S040348-02_PET-SEQ_D10   ---------- ---------- ---------- ---------- ----------
A537235_S040348-02_S040348_B11   ---------- ---------- ---------- ---------- ----------
A537235_S040348-02_S040348_C11   GTTCTTTCGA AGTGTGCTGG CTCTAAAAAA TTCAGGCCTG CTCCCGCCGC
A537235_S040348-02_S040348_D11   ---------- ---------- ---------- ---------- ----------


                                 ....|....| ....|....| ....|....| ....|....| ....|....|
```

```
                                         1410       1420       1430       1440       1450
Read_Alignment_Pep_1_Insert      TGCTTTTGCA CGTGAGTGCC GCGGATTTTA TTTCGAGTTA CAAGAATTGA
A537235_S040348-02_PET-SEQ_F10   ---------- ---------- ---------- ---------- ----------
A537235_S040348-02_PET-SEQ_D10   ---------- ---------- ---------- ---------- ----------
A537235_S040348-02_S040348_B11   ---------- ---------- ---------- ---------- ----------
A537235_S040348-02_S040348_C11   TGCTTTTGCA CGTGAGTGCC GCGGATTTTA TTTCGAGTTA CAAGAATTGA
A537235_S040348-02_S040348_D11   ---------- ---------- ---------- ---------- ----------


                                 ....|....| ....|....| ....|....| ....|....| ....|....|
                                         1460       1470       1480       1490       1500
Read_Alignment_Pep_1_Insert      AGGAAGATGA TTATTATGGG ATTACTTTAT CTGATGATTC TGATCATCAG
A537235_S040348-02_PET-SEQ_F10   ---------- ---------- ---------- ---------- ----------
A537235_S040348-02_PET-SEQ_D10   ---------- ---------- ---------- ---------- ----------
A537235_S040348-02_S040348_B11   ---------- ---------- ---------- ---------- ----------
A537235_S040348-02_S040348_C11   AGGAAGATGA TTATTATGGG ATTACTTTAT CTGATGATTC TGATCATCAG
A537235_S040348-02_S040348_D11   ---------- ---------- ---------- ---------- ----------


                                 ....|....| ....|....| ....|....| ....|....| ....|....|
                                         1510       1520       1530       1540       1550
Read_Alignment_Pep_1_Insert      TTTTTGCTTG GATCTCAGGT TGTTGTACAG AACGAGGACG AAGGCGAACA
A537235_S040348-02_PET-SEQ_F10   ---------- ---------- ---------- ---------- ----------
A537235_S040348-02_PET-SEQ_D10   ---------- ---------- ---------- ---------- ----------
A537235_S040348-02_S040348_B11   ---------- ---------- ---------- ---------- ----------
A537235_S040348-02_S040348_C11   TTTTTGCTTG GATCTCAGGT TGTTGTACAG AACGAGGACG AAGGCGAACA
A537235_S040348-02_S040348_D11   ---------- ---------- ---------- ---------- ----------


                                 ....|....| ....|....| ....|....| ....|....| ....|....|
                                         1560       1570       1580       1590       1600
Read_Alignment_Pep_1_Insert      GCCGCGCCCG TTTTGCATCA CGGGAGATGC ACTGGTTGCC CTACCCGAGG
A537235_S040348-02_PET-SEQ_F10   ---------- ---------- ---------- ---------- ----------
A537235_S040348-02_PET-SEQ_D10   ---------- ---------- ---------- ---------- ----------
A537235_S040348-02_S040348_B11   ---------- ---------- ---------- ---------- ----------
A537235_S040348-02_S040348_C11   GCCGCGCCCG TTTTGCATCA CGGGAGATGC ACTGGTTGCC CTACCCGAGG
A537235_S040348-02_S040348_D11   ---------- ---------- ---------- ---------- ----------


                                 ....|....| ....|....| ....|....| ....|....| ....|....|
                                         1610       1620       1630       1640       1650
Read_Alignment_Pep_1_Insert      GCGAGTCGGT ACGCATCGCC GACATCGTGC CGGGTGCGCG GCCCAACAGT
A537235_S040348-02_PET-SEQ_F10   ---------- ---------- ---------- ---------- ----------
A537235_S040348-02_PET-SEQ_D10   ---------- ---------- ---------- ---------- ----------
A537235_S040348-02_S040348_B11   ---------- ---------- ---------- ---------- ----------
A537235_S040348-02_S040348_C11   GCGAGTCGGT ACGCATCGCC GACATCGTGC CGGGTGCGCG GCCCAACAGT
A537235_S040348-02_S040348_D11   ---------- ---------- ---------- ---------- ----------


                                 ....|....| ....|....| ....|....| ....|....| ....|....|
                                         1660       1670       1680       1690       1700
Read_Alignment_Pep_1_Insert      GACAACGCCA TCGACCTGAA AGTCCTTGAC CGGCATGGCA ATCCCGTGCT
A537235_S040348-02_PET-SEQ_F10   ---------- ---------- ---------- ---------- ----------
A537235_S040348-02_PET-SEQ_D10   ---------- ---------A AGTCCTTGAC CGGCATGGCA ATCCCGTGCT
A537235_S040348-02_S040348_B11   ---------- ---------- ---------- ---------- ----------
A537235_S040348-02_S040348_C11   GACAACGCCA TCGACCTGAA AGTCCTTGAC CGGCATGGCA ATCCCGTGCT
A537235_S040348-02_S040348_D11   ---------- ----CCTGAA AGTCCTTGAC CGGCATGGCA ATCCCGTGCT


                                 ....|....| ....|....| ....|....| ....|....| ....|....|
                                         1710       1720       1730       1740       1750
Read_Alignment_Pep_1_Insert      CGCCGACCGG CTGTTCCACT CCGGCGAGCA TCCGGTGTAC ACGGTGCGTA
A537235_S040348-02_PET-SEQ_F10   ---------- ---------- ---------- ---------- ----------
A537235_S040348-02_PET-SEQ_D10   CGCCGACCGG CTGTTCCACT CCGGCGAGCA TCCGGTGTAC ACGGTGCGTA
A537235_S040348-02_S040348_B11   ---------- ---------- ---------- ---------- ----------
A537235_S040348-02_S040348_C11   CGCCGACCGG CTGTTCCACT CCGGCGAGCA TCCGGTGTAC ACGGTGCGTA
A537235_S040348-02_S040348_D11   CGCCGACCGG CTGTTCCACT CCGGCGAGCA TCCGGTGTAC ACGGTGCGTA


                                 ....|....| ....|....| ....|....| ....|....| ....|....|
                                         1760       1770       1780       1790       1800
```

```
Read_Alignment_Pep_1_Insert      CGGTCGAAGG TCTGCGTGTG ACGGGCACCG CGAACCACCC GTTGTTGTGT
A537235_S040348-02_PET-SEQ_F10   ---------- ---------- ---------- ---------- ----------
A537235_S040348-02_PET-SEQ_D10   CGGTCGAAGG TCTGCGTGTG ACGGGCACCG CGAACCACCC GTTGTTGTGT
A537235_S040348-02_S040348_B11   ---------- ---------- ---------- ---------- ----------
A537235_S040348-02_S040348_C11   CGGTCGAAGG TCTGCGTGTG ACGGGCACCG CGAACCACCC GTTGTTGTGT
A537235_S040348-02_S040348_D11   CGGTCGAAGG TCTGCGTGTG ACGGGCACCG CGAACCACCC GTTGTTGTGT


                                 ....|....| ....|....| ....|....| ....|....| ....|....|
                                         1810       1820       1830       1840       1850
Read_Alignment_Pep_1_Insert      TTGGTCGACG TCGCCGGGGT GCCGACCCTG CTGTGGAAGC TGATCGACGA
A537235_S040348-02_PET-SEQ_F10   ---------- ---------- ---------- ---------- ----------
A537235_S040348-02_PET-SEQ_D10   TTGGTCGACG TCGCCGGGGT GCCGACCCTG CTGTGGAAGC TGATCGACGA
A537235_S040348-02_S040348_B11   ---------- ---------- ---------- ---------- ----------
A537235_S040348-02_S040348_C11   TTGGTCGACG TCGCCGGGGT GCCGACCCTG CTGTGGAA-- ----------
A537235_S040348-02_S040348_D11   TTGGTCGACG TCGCCGGGGT GCCGACCCTG CTGTGGAAGC TGATCGACGA


                                 ....|....| ....|....| ....|....| ....|....| ....|....|
                                         1860       1870       1880       1890       1900
Read_Alignment_Pep_1_Insert      AATCAAGCCG GGCGATTACG CGGTGATTCA ACGCAGCGCA TTCAGCGTCG
A537235_S040348-02_PET-SEQ_F10   ---------- ---------- ---------- ---------- ----------
A537235_S040348-02_PET-SEQ_D10   AATCAAGCCG GGCGATTACG CGGTGATTCA ACGCAGCGCA TTCAGCGTCG
A537235_S040348-02_S040348_B11   ---------- ---------- ---------- ---------- ----------
A537235_S040348-02_S040348_C11   ---------- ---------- ---------- ---------- ----------
A537235_S040348-02_S040348_D11   AATCAAGCCG GGCGATTACG CGGTGATTCA ACGCAGCGCA TTCAGCGTCG


                                 ....|....| ....|....| ....|....| ....|....| ....|....|
                                         1910       1920       1930       1940       1950
Read_Alignment_Pep_1_Insert      ACTGTGCAGG TTTTGCCCGC GGGAAACCCG AATTTGCGCC CACAACCTAC
A537235_S040348-02_PET-SEQ_F10   ---------- ---------- ---------- ---------- ----------
A537235_S040348-02_PET-SEQ_D10   ACTGTGCAGG TTTTGCCCGC GGGAAACCCG AATTTGCGCC CACAACCTAC
A537235_S040348-02_S040348_B11   ---------- ---------- ---------- ---------- ----------
A537235_S040348-02_S040348_C11   ---------- ---------- ---------- ---------- ----------
A537235_S040348-02_S040348_D11   ACTGTGCAGG TTTTGCCCGC GGGAAACCCG AATTTGCGCC CACAACCTAC


                                 ....|....| ....|....| ....|....| ....|....| ....|....|
                                         1960       1970       1980       1990       2000
Read_Alignment_Pep_1_Insert      ACAGTCGGCG TCCCTGGACT GGTGCGTTTC TTGGAAGCAC ACCACCGGGA
A537235_S040348-02_PET-SEQ_F10   ---------- ---------- ---------- ---------- ----------
A537235_S040348-02_PET-SEQ_D10   ACAGTCGGCG TCCCTGGACT GGTGCGTTTC TTGGAAGCAC ACCACCGGGA
A537235_S040348-02_S040348_B11   ---------- ---------- ---------- ---------- ----------
A537235_S040348-02_S040348_C11   ---------- ---------- ---------- ---------- ----------
A537235_S040348-02_S040348_D11   ACAGTCGGCG TCCCTGGACT GGTGCGTTTC TTGGAAGCAC ACCACCGGGA


                                 ....|....| ....|....| ....|....| ....|....| ....|....|
                                         2010       2020       2030       2040       2050
Read_Alignment_Pep_1_Insert      CCCGGACGCC CAAGCTATCG CCGACGAGCT GACCGACGGG CGGTTCTACT
A537235_S040348-02_PET-SEQ_F10   ---------- ---------- ---------- ---------- ----------
A537235_S040348-02_PET-SEQ_D10   CCCGGACGCC CAAGCTATCG CCGACGAGCT GACCGACGGG CGGTTCTACT
A537235_S040348-02_S040348_B11   ---------- ---------- ---------- ---------- ----------
A537235_S040348-02_S040348_C11   ---------- ---------- ---------- ---------- ----------
A537235_S040348-02_S040348_D11   CCCGGACGCC CAAGCTATCG CCGACGAGCT GACCGACGGG CGGTTCTACT


                                 ....|....| ....|....| ....|....| ....|....| ....|....|
                                         2060       2070       2080       2090       2100
Read_Alignment_Pep_1_Insert      ACGCGAAAGT CGCCAGTGTC ACCGACGCTG GCGTGCAGCC GGTGTATAGC
A537235_S040348-02_PET-SEQ_F10   ---------- ---------- ---------- ---------- ----------
A537235_S040348-02_PET-SEQ_D10   ACGCGAAAGT CGCCAGTGTC ACCGACGCTG GCGTGCAGCC GGTGTATAGC
A537235_S040348-02_S040348_B11   ---------- ---------- ---------- ---------- ----------
A537235_S040348-02_S040348_C11   ---------- ---------- ---------- ---------- ----------
A537235_S040348-02_S040348_D11   ACGCGAAAGT CGCCAGTGTC ACCGACGCTG GCGTGCAGCC GGTGTATAGC


                                 ....|....| ....|....| ....|....| ....|....| ....|....|
                                         2110       2120       2130       2140       2150
Read_Alignment_Pep_1_Insert      CTTCGTGTCG ACACGGCAGA CCACGCGTTT ATCACGAACG GGTTCGTCAG
```

```
A537235_S040348-02_PET-SEQ_F10   ---------- ---------- ---------- ---------- ----------
A537235_S040348-02_PET-SEQ_D10   CTTCGTGTCG ACACGGCAGA CCACGCGTTT ATCACGAACG GGTTCGTCAG
A537235_S040348-02_S040348_B11   ---------- ---------- ---------- ---------- ----------
A537235_S040348-02_S040348_C11   ---------- ---------- ---------- ---------- ----------
A537235_S040348-02_S040348_D11   CTTCGTGTCG ACACGGCAGA CCACGCGTTT ATCACGAACG GGTTCGTCAG


                                 ....|....| ....|....| ....|....| ....|....| ....|....|
                                         2160       2170       2180       2190       2200
Read_Alignment_Pep_1_Insert      CCACGCTACT GGCCTCACTG GTCTGAACTC AGGCCTCACG ACAAATCCTG
A537235_S040348-02_PET-SEQ_F10   ---------- ---------- ---------- ---------- ----------
A537235_S040348-02_PET-SEQ_D10   CCACGCTACT GGCCTCACTG GTCTGAACTC AGGCCTCACG ACAAATCCTG
A537235_S040348-02_S040348_B11   ---------- ---------- ---------- ---------- ----------
A537235_S040348-02_S040348_C11   ---------- ---------- ---------- ---------- ----------
A537235_S040348-02_S040348_D11   CCACGCTACT GGCCTCACTG GTCTGAACTC AGGCCTCACG ACAAATCCTG


                                 ....|....| ....|....| ....|....| ....|....| ....|....|
                                         2210       2220       2230       2240       2250
Read_Alignment_Pep_1_Insert      GTGTATCCGC TTGGCAGGTC AACACAGCTT ATACTGCGGG ACAATTGGTC
A537235_S040348-02_PET-SEQ_F10   ---------- ---------- ---------- ---------- ----------
A537235_S040348-02_PET-SEQ_D10   GTGTATCCGC TTGGCAGGTC AACACAGCTT ATACTGCGGG ACAATTGGTC
A537235_S040348-02_S040348_B11   ---------- ---------- ---------- ---------- ----------
A537235_S040348-02_S040348_C11   ---------- ---------- ---------- ---------- ----------
A537235_S040348-02_S040348_D11   GTGTATCCGC TTGGCAGGTC AACACAGCTT ATACTGCGGG ACAATTGGTC


                                 ....|....| ....|....| ....|....| ....|....| ....|....|
                                         2260       2270       2280       2290       2300
Read_Alignment_Pep_1_Insert      ACATATAACG GCAAGACGTA TAAATGTTTG CAGCCCCACA CCTCCTTGGC
A537235_S040348-02_PET-SEQ_F10   ---------- ---------- ---------- ---------- ----------
A537235_S040348-02_PET-SEQ_D10   ACATATAACG GCAAGACGTA TAAATGTTTG CAGCCCCACA CCTCCTTGGC
A537235_S040348-02_S040348_B11   ---------- ---------- ---------- ---------- ----------
A537235_S040348-02_S040348_C11   ---------- ---------- ---------- ---------- ----------
A537235_S040348-02_S040348_D11   ACATATAACG GCAAGACGTA TAAATGTTTG CAGCCCCACA CCTCCTTGGC


                                 ....|....| ....|....| ....|....| ....|....| ....|.
                                         2310       2320       2330       2340
Read_Alignment_Pep_1_Insert      AGGATGGGAA CCATCCAACG TTCCTGCCTT GTGGCAGCTT CAATAA
A537235_S040348-02_PET-SEQ_F10   ---------- ---------- ---------- ---------- ------
A537235_S040348-02_PET-SEQ_D10   AGGATGGGAA CCATCCAACG TTCCTGCCTT GTGGCAGCTT CAATAA
A537235_S040348-02_S040348_B11   ---------- ---------- ---------- ---------- ------
A537235_S040348-02_S040348_C11   ---------- ---------- ---------- ---------- ------
A537235_S040348-02_S040348_D11   AGGATGGGAA CCATCCAACG TTCCTGCCTT GTGGCAGCTT CAATAA
```

```
                      1 10 20 30 40 50 60 70 80 90 100 110 120 130
Pep_1_Input_Designed   ATGTGCTTTGCCAAGGGTACCAATGTTTTAATGGCGGATGGGTCTATTGAATGTATTGAAAACATTGAGGTTGGTAATAAGGTCATGGGTAAAGATGGCAGACCTCGTGAGGTAATTAAATTGCCCAGAGGAAGAGAA
Pep_1_Output_Sequenced ATGTGCTTTGCCAAGGGTACCAATGTTTTAATGGCGGATGGGTCTATTGAATGTATTGAAAACATTGAGGTTGGTAATAAGGTCATGGGTAAAGATGGCAGACCTCGTGAGGTAATTAAATTGCCCAGAGGAAGAGAA

                      140 150 160 170 180 190 200 210 220 230 240 250 260 270
Pep_1_Input_Designed   ACTATGTACAGCGTCGTGCAGAAAAGTCAGCACAGAGCCCACAAAAGTGACTCAAGTCGTGAAGTGCCAGAATTACTCAAGTTTACGTGTAATGCGACCCATGAGTTGGTTGTTAGAACACCTCGTAGTGTCCGCCGT
Pep_1_Output_Sequenced ACTATGTACAGCGTCGTGCAGAAAAGTCAGCACAGAGCCCACAAAAGTGACTCAAGTCGTGAAGTGCCAGAATTACTCAAGTTTACGTGTAATGCGACCCATGAGTTGGTTGTTAGAACACCTCGTAGTGTCCGCCGT

                      280 290 300 310 320 330 340 350 360 370 380 390 400 410
Pep_1_Input_Designed   TTGTCTCGTACCATTAAGGGTGTCGAATATTTTGAAGTTATTACTTTTGAGATGGGCCAAAAGAAAGCCCCCGACGGTAGAATTGTTGAGCTTGTCAAGGAAGTTTCAAAGAGCTACCCAATATCTGAGGGGCCTGAG
Pep_1_Output_Sequenced TTGTCTCGTACCATTAAGGGTGTCGAATATTTTGAAGTTATTACTTTTGAGATGGGCCAAAAGAAAGCCCCCGACGGTAGAATTGTTGAGCTTGTCAAGGAAGTTTCAAAGAGCTACCCAATATCTGAGGGGCCTGAG

                      420 430 440 450 460 470 480 490 500 510 520 530 540 550
Pep_1_Input_Designed   AGAGCCAACGAATTAGTAGAATCCTATAGAAAGGCTTCAAATAAAGCCTATTTTGAGTGGACTATTGAGGCCAGGGACCTTTCTCTGTTGGGTTCCCATGTTCGTAAAGCTACCTACCAGACTTACGCTCCAATTCTT
Pep_1_Output_Sequenced AGAGCCAACGAATTAGTAGAATCCTATAGAAAGGCTTCAAATAAAGCCTATTTTGAGTGGACTATTGAGGCCAGGGACCTTTCTCTGTTGGGTTCCCATGTTCGTAAAGCTACCTACCAGACTTACGCTCCAATTCTT

                      560 570 580 590 600 610 620 630 640 650 660 670 680 690
Pep_1_Input_Designed   TATGAGAATGACCACTTTTTCGACTACATGCAAAAAAGTAAGTTTCATCTCACCATTGAAGGTCCAAAAGTACTTGCTTATTTACTTGGTTTATGGATTGGTGATGGATTGTCTGACAGGGCAACTTTTTCGGTTGAT
Pep_1_Output_Sequenced TATGAGAATGACCACTTTTTCGACTACATGCAAAAAAGTAAGTTTCATCTCACCATTGAAGGTCCAAAAGTACTTGCTTATTTACTTGGTTTATGGATTGGTGATGGATTGTCTGACAGGGCAACTTTTTCGGTTGAT

                      700 710 720 730 740 750 760 770 780 790 800 810 820
Pep_1_Input_Designed   TCCAGAGATACTTCTTTGATGGAACGTGTTACTGAATATGCTGAAAAGTTGAATTTGTGCGCCGAGTATAAGGACAGAAAAGAACCACAAGTTGCCAAAACTGTTAATTTGTACTCTAAAGTTGTCAGAGGTGCCAGC
Pep_1_Output_Sequenced TCCAGAGATACTTCTTTGATGGAACGTGTTACTGAATATGCTGAAAAGTTGAATTTGTGCGCCGAGTATAAGGACAGAAAAGAACCACAAGTTGCCAAAACTGTTAATTTGTACTCTAAAGTTGTCAGAGGTGCCAGC

                      830 840 850 860 870 880 890 900 910 920 930 940 950 960
Pep_1_Input_Designed   ACAAATCCTGGTGTATCCGCTTGGCAGGTCAACACAGCTTATACTGCGGGACAATTGGTCACATATAACGGCAAGACGTATAAATGTTTGCAGCCCCACACCTCCTTGGCAGGATGGGAACCATCCAACGTTCCTGCC
Pep_1_Output_Sequenced ACAAATCCTGGTGTATCCGCTTGGCAGGTCAACACAGCTTATACTGCGGGACAATTGGTCACATATAACGGCAAGACGTATAAATGTTTGCAGCCCCACACCTCCTTGGCAGGATGGGAACCATCCAACGTTCCTGCC

                      970 980 990 1,000 1,010 1,020 1,030 1,040 1,050 1,060 1,070 1,080 1,090 1,100
Pep_1_Input_Designed   TTGTGGCAGCTTCAAGGTGGCCACGGTGGTATTCGCAATAATCTTAATACTGAGAATCCATTATGGGACGCTATTGTTGGCTTAGGATTCTTGAAGGACGGTGTCAAAAATATTCCTTCTTTCTTGTCTACGGACAAT
Pep_1_Output_Sequenced TTGTGGCAGCTTCAAGGTGGCCACGGTGGTATTCGCAATAATCTTAATACTGAGAATCCATTATGGGACGCTATTGTTGGCTTAGGATTCTTGAAGGACGGTGTCAAAAATATTCCTTCTTTCTTGTCTACGGACAAT

                      1,110 1,120 1,130 1,140 1,150 1,160 1,170 1,180 1,190 1,200 1,210 1,220 1,230 1,240
Pep_1_Input_Designed   ATCGGTACTCGTGAAACATTTCTTGCTGGTCTAATTGATTCTGATGGCTATGTTACTGATGAGCATGGTATTAAAGCAACAATAAAGACAATTCATACTTCTGTCAGAGATGGTTTGGTTTCCCTTGCTCGTTCTTTA
Pep_1_Output_Sequenced ATCGGTACTCGTGAAACATTTCTTGCTGGTCTAATTGATTCTGATGGCTATGTTACTGATGAGCATGGTATTAAAGCAACAATAAAGACAATTCATACTTCTGTCAGAGATGGTTTGGTTTCCCTTGCTCGTTCTTTA

                      1,250 1,260 1,270 1,280 1,290 1,300 1,310 1,320 1,330 1,340 1,350 1,360 1,370 1,380
Pep_1_Input_Designed   GGCTTAGTAGTCTCGGTTAACGCAGAACCTGCTAAGGTTGACATGAATGTCACCAAACATAAAATTAGTTATGCTATTTATATGTCTGGTGGAGATGTTTTGCTTAACGTTCTTTCGAAGTGTGCTGGCTCTAAAAAA
Pep_1_Output_Sequenced GGCTTAGTAGTCTCGGTTAACGCAGAACCTGCTAAGGTTGACATGAATGTCACCAAACATAAAATTAGTTATGCTATTTATATGTCTGGTGGAGATGTTTTGCTTAACGTTCTTTCGAAGTGTGCTGGCTCTAAAAAA

                      1,390 1,400 1,410 1,420 1,430 1,440 1,450 1,460 1,470 1,480 1,490 1,500 1,510
Pep_1_Input_Designed   TTCAGGCCTGCTCCCGCCGCTGCTTTTGCACGTGAGTGCCGCGGATTTTATTTCGAGTTACAAGAATTGAAGGAAGATGATTATTATGGGATTACTTTATCTGATGATTCTGATCATCAGTTTTTGCTTGGATCTCAG
Pep_1_Output_Sequenced TTCAGGCCTGCTCCCGCCGCTGCTTTTGCACGTGAGTGCCGCGGATTTTATTTCGAGTTACAAGAATTGAAGGAAGATGATTATTATGGGATTACTTTATCTGATGATTCTGATCATCAGTTTTTGCTTGGATCTCAG

                      1,520 1,530 1,540 1,550 1,560 1,570 1,580 1,590 1,600 1,610 1,620 1,630 1,640 1,650
Pep_1_Input_Designed   GTTGTTGTACAGAACGAGGACGAAGGCGAACAGCCGCGCCCGTTTTGCATCACGGGAGATGCACTGGTTGCCCTACCCGAGGGCGAGTCGGTACGCATCGCCGACATCGTGCCGGGTGCGCGGCCCAACAGTGACAAC
Pep_1_Output_Sequenced GTTGTTGTACAGAACGAGGACGAAGGCGAACAGCCGCGCCCGTTTTGCATCACGGGAGATGCACTGGTTGCCCTACCCGAGGGCGAGTCGGTACGCATCGCCGACATCGTGCCGGGTGCGCGGCCCAACAGTGACAAC

                      1,660 1,670 1,680 1,690 1,700 1,710 1,720 1,730 1,740 1,750 1,760 1,770 1,780 1,790
Pep_1_Input_Designed   GCCATCGACCTGAAAGTCCTTGACCGGCATGGCAATCCCGTGCTCGCCGACCGGCTGTTCCACTCCGGCGAGCATCCGGTGTACACGGTGCGTACGGTCGAAGGTCTGCGTGTGACGGGCACCGCGAACCACCCGTTG
Pep_1_Output_Sequenced GCCATCGACCTGAAAGTCCTTGACCGGCATGGCAATCCCGTGCTCGCCGACCGGCTGTTCCACTCCGGCGAGCATCCGGTGTACACGGTGCGTACGGTCGAAGGTCTGCGTGTGACGGGCACCGCGAACCACCCGTTG

                      1,800 1,810 1,820 1,830 1,840 1,850 1,860 1,870 1,880 1,890 1,900 1,910 1,920 1,930
Pep_1_Input_Designed   TTGTGTTTGGTCGACGTCGCCGGGGTGCCGACCCTGCTGTGGAAGCTGATCGACGAAATCAAGCCGGGCGATTACGCGGTGATTCAACGCAGCGCATTCAGCGTCGACTGTGCAGGTTTTGCCCGCGGGAAACCCGAA
Pep_1_Output_Sequenced TTGTGTTTGGTCGACGTCGCCGGGGTGCCGACCCTGCTGTGGAAGCTGATCGACGAAATCAAGCCGGGCGATTACGCGGTGATTCAACGCAGCGCATTCAGCGTCGACTGTGCAGGTTTTGCCCGCGGGAAACCCGAA

                      1,940 1,950 1,960 1,970 1,980 1,990 2,000 2,010 2,020 2,030 2,040 2,050 2,060 2,070
Pep_1_Input_Designed   TTTGCGCCCACAACCTACACAGTCGGCGTCCCTGGACTGGTGCGTTTCTTGGAAGCACACCACCGGGACCCGGACGCCCAAGCTATCGCCGACGAGCTGACCGACGGGCGGTTCTACTACGCGAAAGTCGCCAGTGTC
Pep_1_Output_Sequenced TTTGCGCCCACAACCTACACAGTCGGCGTCCCTGGACTGGTGCGTTTCTTGGAAGCACACCACCGGGACCCGGACGCCCAAGCTATCGCCGACGAGCTGACCGACGGGCGGTTCTACTACGCGAAAGTCGCCAGTGTC

                      2,080 2,090 2,100 2,110 2,120 2,130 2,140 2,150 2,160 2,170 2,180 2,190 2,200
Pep_1_Input_Designed   ACCGACGCTGGCGTGCAGCCGGTGTATAGCCTTCGTGTCGACACGGCAGACCACGCGTTTATCACGAACGGGTTCGTCAGCCACGCTACTGGCCTCACTGGTCTGAACTCAGGCCTCACGACAAATCCTGGTGTATCC
Pep_1_Output_Sequenced ACCGACGCTGGCGTGCAGCCGGTGTATAGCCTTCGTGTCGACACGGCAGACCACGCGTTTATCACGAACGGGTTCGTCAGCCACGCTACTGGCCTCACTGGTCTGAACTCAGGCCTCACGACAAATCCTGGTGTATCC

                      2,210 2,220 2,230 2,240 2,250 2,260 2,270 2,280 2,290 2,300 2,310 2,320 2,330 2,340 2,346
Pep_1_Input_Designed   GCTTGGCAGGTCAACACAGCTTATACTGCGGGACAATTGGTCACATATAACGGCAAGACGTATAAATGTTTGCAGCCCCACACCTCCTTGGCAGGATGGGAACCATCCAACGTTCCTGCCTTGTGGCAGCTTCAATAA
Pep_1_Output_Sequenced GCTTGGCAGGTCAACACAGCTTATACTGCGGGACAATTGGTCACATATAACGGCAAGACGTATAAATGTTTGCAGCCCCACACCTCCTTGGCAGGATGGGAACCATCCAACGTTCCTGCCTTGTGGCAGCTTCAATAA
```

```
                                 ....|....| ....|....| ....|....| ....|....| ....|....|
                                         10         20         30         40         50
Read_Alignment_Pep_2_Insert      ATGTGCTTTG CCAAGGGTAC CAATGTTTTA ATGGCGGATG GGTCTATTGA
A535956_S040348-03_PET-SEQ_C12   ATGTGCTTTG CCAAGGGTAC CAATGTTTTA ATGGCGGATG GGTCTATTGA
A535956_S040348-03_PET-SEQ_D12   ---------- ---------- ---------- ---------- ----------
A535956_S040348-03_S040348_E12   ---------- ---------- ---------- ---------- ----------
A535956_S040348-03_S040348_F12   ---------- ---------- ---------- ---------- ----------

                                 ....|....| ....|....| ....|....| ....|....| ....|....|
                                         60         70         80         90        100
Read_Alignment_Pep_2_Insert      ATGTATTGAA AACATTGAGG TTGGTAATAA GGTCATGGGT AAAGATGGCA
A535956_S040348-03_PET-SEQ_C12   ATGTATTGAA AACATTGAGG TTGGTAATAA GGTCATGGGT AAAGATGGCA
A535956_S040348-03_PET-SEQ_D12   ---------- ---------- ---------- ---------- ----------
A535956_S040348-03_S040348_E12   ---------- ---------- ---------- ---------- ----------
A535956_S040348-03_S040348_F12   ---------- ---------- ---------- ---------- ----------

                                 ....|....| ....|....| ....|....| ....|....| ....|....|
                                        110        120        130        140        150
Read_Alignment_Pep_2_Insert      GACCTCGTGA GGTAATTAAA TTGCCCAGAG GAAGAGAAAC TATGTACAGC
A535956_S040348-03_PET-SEQ_C12   GACCTCGTGA GGTAATTAAA TTGCCCAGAG GAAGAGAAAC TATGTACAGC
A535956_S040348-03_PET-SEQ_D12   ---------- ---------- ---------- ---------- ----------
A535956_S040348-03_S040348_E12   ---------- ---------- ---------- ---------- ----------
A535956_S040348-03_S040348_F12   ---------- ---------- ---------- ---------- ----------

                                 ....|....| ....|....| ....|....| ....|....| ....|....|
                                        160        170        180        190        200
Read_Alignment_Pep_2_Insert      GTCGTGCAGA AAAGTCAGCA CAGAGCCCAC AAAAGTGACT CAAGTCGTGA
A535956_S040348-03_PET-SEQ_C12   GTCGTGCAGA AAAGTCAGCA CAGAGCCCAC AAAAGTGACT CAAGTCGTGA
A535956_S040348-03_PET-SEQ_D12   ---------- ---------- ---------- ---------- ----------
A535956_S040348-03_S040348_E12   ---------- ---------- ---------- ---------- ----------
A535956_S040348-03_S040348_F12   ---------- ---------- ---------- ---------- ----------

                                 ....|....| ....|....| ....|....| ....|....| ....|....|
                                        210        220        230        240        250
Read_Alignment_Pep_2_Insert      AGTGCCAGAA TTACTCAAGT TTACGTGTAA TGCGACCCAT GAGTTGGTTG
A535956_S040348-03_PET-SEQ_C12   AGTGCCAGAA TTACTCAAGT TTACGTGTAA TGCGACCCAT GAGTTGGTTG
A535956_S040348-03_PET-SEQ_D12   ---------- ---------- ---------- ---------- ----------
A535956_S040348-03_S040348_E12   ---------- ---------- ---------- ---------- ----------
A535956_S040348-03_S040348_F12   ---------- ---------- ---------- ---------- ----------

                                 ....|....| ....|....| ....|....| ....|....| ....|....|
                                        260        270        280        290        300
Read_Alignment_Pep_2_Insert      TTAGAACACC TCGTAGTGTC CGCCGTTTGT CTCGTACCAT TAAGGGTGTC
A535956_S040348-03_PET-SEQ_C12   TTAGAACACC TCGTAGTGTC CGCCGTTTGT CTCGTACCAT TAAGGGTGTC
A535956_S040348-03_PET-SEQ_D12   ---------- ---------- ---------- ---------- ----------
A535956_S040348-03_S040348_E12   ---------- ---------- ---------- ---------- ----------
A535956_S040348-03_S040348_F12   ---------- ---------- ---------- ---------- ----------

                                 ....|....| ....|....| ....|....| ....|....| ....|....|
                                        310        320        330        340        350
Read_Alignment_Pep_2_Insert      GAATATTTTG AAGTTATTAC TTTTGAGATG GGCCAAAAGA AAGCCCCCGA
A535956_S040348-03_PET-SEQ_C12   GAATATTTTG AAGTTATTAC TTTTGAGATG GGCCAAAAGA AAGCCCCCGA
A535956_S040348-03_PET-SEQ_D12   ---------- ---------- ---------- ---------- ----------
A535956_S040348-03_S040348_E12   ---------- ---------- ---------- ---------- ----------
A535956_S040348-03_S040348_F12   ---------- ---------- ---------- ---------- ----------

                                 ....|....| ....|....| ....|....| ....|....| ....|....|
                                        360        370        380        390        400
Read_Alignment_Pep_2_Insert      CGGTAGAATT GTTGAGCTTG TCAAGGAAGT TTCAAAGAGC TACCCAATAT
A535956_S040348-03_PET-SEQ_C12   CGGTAGAATT GTTGAGCTTG TCAAGGAAGT TTCAAAGAGC TACCCAATAT
A535956_S040348-03_PET-SEQ_D12   ---------- ---------- ---------- ---------- ----------
A535956_S040348-03_S040348_E12   ---------- ---------- ---------- ---------- ----------
```

```
A535956_S040348-03_S040348_F12   ---------- ---------- ---------- ---------- ----------


                                 ....|....| ....|....| ....|....| ....|....| ....|....|
                                         410        420        430        440        450
Read_Alignment_Pep_2_Insert      CTGAGGGGCC TGAGAGAGCC AACGAATTAG TAGAATCCTA TAGAAAGGCT
A535956_S040348-03_PET-SEQ_C12   CTGAGGGGCC TGAGAGAGCC AACGAATTAG TAGAATCCTA TAGAAAGGCT
A535956_S040348-03_PET-SEQ_D12   ---------- ---------- ---------- ---------- ----------
A535956_S040348-03_S040348_E12   ---------- ---------- ---------- ---------- ----------
A535956_S040348-03_S040348_F12   ---------- ---------- ---------- ---------- ----------


                                 ....|....| ....|....| ....|....| ....|....| ....|....|
                                         460        470        480        490        500
Read_Alignment_Pep_2_Insert      TCAAATAAAG CCTATTTTGA GTGGACTATT GAGGCCAGGG ACCTTTCTCT
A535956_S040348-03_PET-SEQ_C12   TCAAATAAAG CCTATTTTGA GTGGACTATT GAGGCCAGGG ACCTTTCTCT
A535956_S040348-03_PET-SEQ_D12   ---------- ---------- ---------- ---------- ----------
A535956_S040348-03_S040348_E12   ---------- ---------- ---------- ---------- ----TTCTCT
A535956_S040348-03_S040348_F12   ---------- ---------- ---------- ---------- ----------


                                 ....|....| ....|....| ....|....| ....|....| ....|....|
                                         510        520        530        540        550
Read_Alignment_Pep_2_Insert      GTTGGGTTCC CATGTTCGTA AAGCTACCTA CCAGACTTAC GCTCCAATTC
A535956_S040348-03_PET-SEQ_C12   GTTGGGTTCC CATGTTCGTA AAGCTACCTA CCAGACTTAC GCTCCAATTC
A535956_S040348-03_PET-SEQ_D12   ---------- ---------- ---------- ---------- ----------
A535956_S040348-03_S040348_E12   GTTGGGTTCC CATGTTCGTA AAGCTACCTA CCAGACTTAC GCTCCAATTC
A535956_S040348-03_S040348_F12   ---------- ---------- ---------- ---------- ----------


                                 ....|....| ....|....| ....|....| ....|....| ....|....|
                                         560        570        580        590        600
Read_Alignment_Pep_2_Insert      TTTATGAGAA TGACCACTTT TTCGACTACA TGCAAAAAAG TAAGTTTCAT
A535956_S040348-03_PET-SEQ_C12   TTTATGAGAA TGACCACTTT TTCGACTACA TGCAAAAAAG TAAGTTTCAT
A535956_S040348-03_PET-SEQ_D12   ---------- ---------- ---------- ---------- ----------
A535956_S040348-03_S040348_E12   TTTATGAGAA TGACCACTTT TTCGACTACA TGCAAAAAAG TAAGTTTCAT
A535956_S040348-03_S040348_F12   ---------- ---------- ---------- ---------- ----------


                                 ....|....| ....|....| ....|....| ....|....| ....|....|
                                         610        620        630        640        650
Read_Alignment_Pep_2_Insert      CTCACCATTG AAGGTCCAAA AGTACTTGCT TATTTACTTG GTTTATGGAT
A535956_S040348-03_PET-SEQ_C12   CTCACCATTG AAGGTCCAAA ---------- ---------- ----------
A535956_S040348-03_PET-SEQ_D12   ---------- ---------- ---------- ---------- ----------
A535956_S040348-03_S040348_E12   CTCACCATTG AAGGTCCAAA AGTACTTGCT TATTTACTTG GTTTATGGAT
A535956_S040348-03_S040348_F12   ---------- ---------- ---------- ---------- ----------


                                 ....|....| ....|....| ....|....| ....|....| ....|....|
                                         660        670        680        690        700
Read_Alignment_Pep_2_Insert      TGGTGATGGA TTGTCTGACA GGGCAACTTT TTCGGTTGAT TCCAGAGATA
A535956_S040348-03_PET-SEQ_C12   ---------- ---------- ---------- ---------- ----------
A535956_S040348-03_PET-SEQ_D12   ---------- ---------- ---------- ---------- ----------
A535956_S040348-03_S040348_E12   TGGTGATGGA TTGTCTGACA GGGCAACTTT TTCGGTTGAT TCCAGAGATA
A535956_S040348-03_S040348_F12   ---------- ---------- ---------- ---------- ----------


                                 ....|....| ....|....| ....|....| ....|....| ....|....|
                                         710        720        730        740        750
Read_Alignment_Pep_2_Insert      CTTCTTTGAT GGAACGTGTT ACTGAATATG CTGAAAAGTT GAATTTGTGC
A535956_S040348-03_PET-SEQ_C12   ---------- ---------- ---------- ---------- ----------
A535956_S040348-03_PET-SEQ_D12   ---------- ---------- ---------- ---------- ----------
A535956_S040348-03_S040348_E12   CTTCTTTGAT GGAACGTGTT ACTGAATATG CTGAAAAGTT GAATTTGTGC
A535956_S040348-03_S040348_F12   ---------- ---------- ---------- ---------- ----------


                                 ....|....| ....|....| ....|....| ....|....| ....|....|
                                         760        770        780        790        800
Read_Alignment_Pep_2_Insert      GCCGAGTATA AGGACAGAAA AGAACCACAA GTTGCCAAAA CTGTTAATTT
A535956_S040348-03_PET-SEQ_C12   ---------- ---------- ---------- ---------- ----------
A535956_S040348-03_PET-SEQ_D12   ---------- ---------- ---------- ---------- ----------
```

```
A535956_S040348-03_S040348_E12   GCCGAGTATA AGGACAGAAA AGAACCACAA GTTGCCAAAA CTGTTAATTT
A535956_S040348-03_S040348_F12   ---------- ---------- ---------- ---------- ----------


                                 ....|....| ....|....| ....|....| ....|....| ....|....|
                                         810        820        830        840        850
Read_Alignment_Pep_2_Insert      GTACTCTAAA GTTGTCAGAG GTGCCAGCAC AAATCCTGGT GTATCCGCTT
A535956_S040348-03_PET-SEQ_C12   ---------- ---------- ---------- ---------- ----------
A535956_S040348-03_PET-SEQ_D12   ---------- ---------- ---------- ---------- ----------
A535956_S040348-03_S040348_E12   GTACTCTAAA GTTGTCAGAG GTGCCAGCAC AAATCCTGGT GTATCCGCTT
A535956_S040348-03_S040348_F12   ---------- ---------- ---------- ---------- ----------


                                 ....|....| ....|....| ....|....| ....|....| ....|....|
                                         860        870        880        890        900
Read_Alignment_Pep_2_Insert      GGCAGGTCAA CACAGCTTAT ACTGCGGGAC AATTGGTCAC ATATAACGGC
A535956_S040348-03_PET-SEQ_C12   ---------- ---------- ---------- ---------- ----------
A535956_S040348-03_PET-SEQ_D12   ---------- ---------- ---------- ---------- ----------
A535956_S040348-03_S040348_E12   GGCAGGTCAA CACAGCTTAT ACTGCGGGAC AATTGGTCAC ATATAACGGC
A535956_S040348-03_S040348_F12   ---------- ---------- ---------- ---------- ----------


                                 ....|....| ....|....| ....|....| ....|....| ....|....|
                                         910        920        930        940        950
Read_Alignment_Pep_2_Insert      AAGACGTATA AATGTTTGCA GCCCCACACC TCCTTGGCAG GATGGGAACC
A535956_S040348-03_PET-SEQ_C12   ---------- ---------- ---------- ---------- ----------
A535956_S040348-03_PET-SEQ_D12   ---------- ---------- ---------- ---------- ----------
A535956_S040348-03_S040348_E12   AAGACGTATA AATGTTTGCA GCCCCACACC TCCTTGGCAG GATGGGAACC
A535956_S040348-03_S040348_F12   ---------- ---------- ---------- ---------- ----------


                                 ....|....| ....|....| ....|....| ....|....| ....|....|
                                         960        970        980        990        1000
Read_Alignment_Pep_2_Insert      ATCCAACGTT CCTGCCTTGT GGCAGCTTCA AGGTGGCCAC GGTGGTATTC
A535956_S040348-03_PET-SEQ_C12   ---------- ---------- ---------- ---------- ----------
A535956_S040348-03_PET-SEQ_D12   ---------- ---------- ---------- ---------- ----------
A535956_S040348-03_S040348_E12   ATCCAACGTT CCTGCCTTGT GGCAGCTTCA AGGTGGCCAC GGTGGTATTC
A535956_S040348-03_S040348_F12   ---------- ---------- ---------- ---------- ----------


                                 ....|....| ....|....| ....|....| ....|....| ....|....|
                                         1010       1020       1030       1040       1050
Read_Alignment_Pep_2_Insert      GCAATAATCT TAATACTGAG AATCCATTAT GGGACGCTAT TGTTGGCTTA
A535956_S040348-03_PET-SEQ_C12   ---------- ---------- ---------- ---------- ----------
A535956_S040348-03_PET-SEQ_D12   ---------- ---------- ---------- ---------- ----------
A535956_S040348-03_S040348_E12   GCAATAATCT TAATACTGAG AATCCATTAT GGGACGCTAT TGTTGGCTTA
A535956_S040348-03_S040348_F12   ---------- ---------- ---------- ---------- ----------


                                 ....|....| ....|....| ....|....| ....|....| ....|....|
                                         1060       1070       1080       1090       1100
Read_Alignment_Pep_2_Insert      GGATTCTTGA AGGACGGTGT CAAAAATATT CCTTCTTTCT TGTCTACGGA
A535956_S040348-03_PET-SEQ_C12   ---------- ---------- ---------- ---------- ----------
A535956_S040348-03_PET-SEQ_D12   ---------- ---------- ---------- ---------- ----------
A535956_S040348-03_S040348_E12   GGATTCTTGA AGGACGGTGT CAAAAATATT CCTTCTTTCT TGTCTACGGA
A535956_S040348-03_S040348_F12   ---------- ---------- ---------- ---------- ----------


                                 ....|....| ....|....| ....|....| ....|....| ....|....|
                                         1110       1120       1130       1140       1150
Read_Alignment_Pep_2_Insert      CAATATCGGT ACTCGTGAAA CATTTCTTGC TGGTCTAATT GATTCTGATG
A535956_S040348-03_PET-SEQ_C12   ---------- ---------- ---------- ---------- ----------
A535956_S040348-03_PET-SEQ_D12   ---------- ---------- ---------- ---------- ----------
A535956_S040348-03_S040348_E12   CAATATCGGT ACTCGTGAAA CATTTCTTGC TGGTCTAATT GATTCTGATG
A535956_S040348-03_S040348_F12   ---------- ---------- ---TTCTTGC TGGTCTAATT GATTCTGATG


                                 ....|....| ....|....| ....|....| ....|....| ....|....|
                                         1160       1170       1180       1190       1200
Read_Alignment_Pep_2_Insert      GCTATGTTAC TGATGAGCAT GGTATTAAAG CAACAATAAA GACAATTCAT
A535956_S040348-03_PET-SEQ_C12   ---------- ---------- ---------- ---------- ----------
```

```
A535956_S040348-03_PET-SEQ_D12   ---------- ---------- ---------- ---------- ----------
A535956_S040348-03_S040348_E12   GCTATGTTAC TGATGAGCAT GGTATTAAAG CAACAATAAA GACAATTCAT
A535956_S040348-03_S040348_F12   GCTATGTTAC TGATGAGCAT GGTATTAAAG CAACAATAAA GACAATTCAT


                                 ....|....| ....|....| ....|....| ....|....| ....|....|
                                         1210       1220       1230       1240       1250
Read_Alignment_Pep_2_Insert      ACTTCTGTCA GAGATGGTTT GGTTTCCCTT GCTCGTTCTT TAGGCTTAGT
A535956_S040348-03_PET-SEQ_C12   ---------- ---------- ---------- ---------- ----------
A535956_S040348-03_PET-SEQ_D12   ---------- ---------- ---------- ---------- ----------
A535956_S040348-03_S040348_E12   ACTTCTGTCA GAGATGGTTT GGTTTCCCTT GCTCGTTCTT ----------
A535956_S040348-03_S040348_F12   ACTTCTGTCA GAGATGGTTT GGTTTCCCTT GCTCGTTCTT TAGGCTTAGT


                                 ....|....| ....|....| ....|....| ....|....| ....|....|
                                         1260       1270       1280       1290       1300
Read_Alignment_Pep_2_Insert      AGTCTCGGTT AACGCAGAAC CTGCTAAGGT TGACATGAAT GTCACCAAAC
A535956_S040348-03_PET-SEQ_C12   ---------- ---------- ---------- ---------- ----------
A535956_S040348-03_PET-SEQ_D12   ---------- ---------- ---------- ---------- ----------
A535956_S040348-03_S040348_E12   ---------- ---------- ---------- ---------- ----------
A535956_S040348-03_S040348_F12   AGTCTCGGTT AACGCAGAAC CTGCTAAGGT TGACATGAAT GTCACCAAAC


                                 ....|....| ....|....| ....|....| ....|....| ....|....|
                                         1310       1320       1330       1340       1350
Read_Alignment_Pep_2_Insert      ATAAAATTAG TTATGCTATT TATATGTCTG GTGGAGATGT TTTGCTTAAC
A535956_S040348-03_PET-SEQ_C12   ---------- ---------- ---------- ---------- ----------
A535956_S040348-03_PET-SEQ_D12   ---------- ---------- ---------- ---------- ----------
A535956_S040348-03_S040348_E12   ---------- ---------- ---------- ---------- ----------
A535956_S040348-03_S040348_F12   ATAAAATTAG TTATGCTATT TATATGTCTG GTGGAGATGT TTTGCTTAAC


                                 ....|....| ....|....| ....|....| ....|....| ....|....|
                                         1360       1370       1380       1390       1400
Read_Alignment_Pep_2_Insert      GTTCTTTCGA AGTGTGCTGG CTCTAAAAAA TTCAGGCCTG CTCCCGCCGC
A535956_S040348-03_PET-SEQ_C12   ---------- ---------- ---------- ---------- ----------
A535956_S040348-03_PET-SEQ_D12   ---------- ---------- ---------- ---------- ----------
A535956_S040348-03_S040348_E12   ---------- ---------- ---------- ---------- ----------
A535956_S040348-03_S040348_F12   GTTCTTTCGA AGTGTGCTGG CTCTAAAAAA TTCAGGCCTG CTCCCGCCGC


                                 ....|....| ....|....| ....|....| ....|....| ....|....|
                                         1410       1420       1430       1440       1450
Read_Alignment_Pep_2_Insert      TGCTTTTGCA CGTGAGTGCC GCGGATTTTA TTTCGAGTTA CAAGAATTGA
A535956_S040348-03_PET-SEQ_C12   ---------- ---------- ---------- ---------- ----------
A535956_S040348-03_PET-SEQ_D12   ---------- ---------- ---------- ---------- ----------
A535956_S040348-03_S040348_E12   ---------- ---------- ---------- ---------- ----------
A535956_S040348-03_S040348_F12   TGCTTTTGCA CGTGAGTGCC GCGGATTTTA TTTCGAGTTA CAAGAATTGA


                                 ....|....| ....|....| ....|....| ....|....| ....|....|
                                         1460       1470       1480       1490       1500
Read_Alignment_Pep_2_Insert      AGGAAGATGA TTATTATGGG ATTACTTTAT CTGATGATTC TGATCATCAG
A535956_S040348-03_PET-SEQ_C12   ---------- ---------- ---------- ---------- ----------
A535956_S040348-03_PET-SEQ_D12   ---------- ---------- ---------- ---------- ----------
A535956_S040348-03_S040348_E12   ---------- ---------- ---------- ---------- ----------
A535956_S040348-03_S040348_F12   AGGAAGATGA TTATTATGGG ATTACTTTAT CTGATGATTC TGATCATCAG


                                 ....|....| ....|....| ....|....| ....|....| ....|....|
                                         1510       1520       1530       1540       1550
Read_Alignment_Pep_2_Insert      TTTTTGCTTG GATCTCAGGT TGTTGTACAG AACAACCAAA TTACCAAACC
A535956_S040348-03_PET-SEQ_C12   ---------- ---------- ---------- ---------- ----------
A535956_S040348-03_PET-SEQ_D12   ---------- ---------- ---------- ---------- ----------
A535956_S040348-03_S040348_E12   ---------- ---------- ---------- ---------- ----------
A535956_S040348-03_S040348_F12   TTTTTGCTTG GATCTCAGGT TGTTGTACAG AACAACCAAA TTACCAAACC


                                 ....|....| ....|....| ....|....| ....|....| ....|....|
                                         1560       1570       1580       1590       1600
Read_Alignment_Pep_2_Insert      TAATGATGTG TATTGCATCA CGGGAGATGC ACTGGTTGCC CTACCCGAGG
```

```
A535956_S040348-03_PET-SEQ_C12   ---------- ---------- ---------- ---------- ----------
A535956_S040348-03_PET-SEQ_D12   ---------- ---------- ---------- ---------- ----------
A535956_S040348-03_S040348_E12   ---------- ---------- ---------- ---------- ----------
A535956_S040348-03_S040348_F12   TAATGATGTG TATTGCATCA CGGGAGATGC ACTGGTTGCC CTACCCGAGG


                                 ....|....| ....|....| ....|....| ....|....| ....|....|
                                         1610       1620       1630       1640       1650
Read_Alignment_Pep_2_Insert      GCGAGTCGGT ACGCATCGCC GACATCGTGC CGGGTGCGCG GCCCAACAGT
A535956_S040348-03_PET-SEQ_C12   ---------- ---------- ---------- ---------- ----------
A535956_S040348-03_PET-SEQ_D12   ---------- ---------- ---------- ---------- ----------
A535956_S040348-03_S040348_E12   ---------- ---------- ---------- ---------- ----------
A535956_S040348-03_S040348_F12   GCGAGTCGGT ACGCATCGCC GACATCGTGC CGGGTGCGCG GCCCAACAGT


                                 ....|....| ....|....| ....|....| ....|....| ....|....|
                                         1660       1670       1680       1690       1700
Read_Alignment_Pep_2_Insert      GACAACGCCA TCGACCTGAA AGTCCTTGAC CGGCATGGCA ATCCCGTGCT
A535956_S040348-03_PET-SEQ_C12   ---------- ---------- ---------- ---------- ----------
A535956_S040348-03_PET-SEQ_D12   ---------- ---------- ---------C CGGCATGGCA ATCCCGTGCT
A535956_S040348-03_S040348_E12   ---------- ---------- ---------- ---------- ----------
A535956_S040348-03_S040348_F12   GACAACGCCA TCGACCTGAA AGTCCTTGAC CGGCATGGCA ATCCCGTGCT


                                 ....|....| ....|....| ....|....| ....|....| ....|....|
                                         1710       1720       1730       1740       1750
Read_Alignment_Pep_2_Insert      CGCCGACCGG CTGTTCCACT CCGGCGAGCA TCCGGTGTAC ACGGTGCGTA
A535956_S040348-03_PET-SEQ_C12   ---------- ---------- ---------- ---------- ----------
A535956_S040348-03_PET-SEQ_D12   CGCCGACCGG CTGTTCCACT CCGGCGAGCA TCCGGTGTAC ACGGTGCGTA
A535956_S040348-03_S040348_E12   ---------- ---------- ---------- ---------- ----------
A535956_S040348-03_S040348_F12   CGCCGACCGG CTGTTCCACT CCGGCGAGCA TCCGGTGTAC ACGGTGCGTA


                                 ....|....| ....|....| ....|....| ....|....| ....|....|
                                         1760       1770       1780       1790       1800
Read_Alignment_Pep_2_Insert      CGGTCGAAGG TCTGCGTGTG ACGGGCACCG CGAACCACCC GTTGTTGTGT
A535956_S040348-03_PET-SEQ_C12   ---------- ---------- ---------- ---------- ----------
A535956_S040348-03_PET-SEQ_D12   CGGTCGAAGG TCTGCGTGTG ACGGGCACCG CGAACCACCC GTTGTTGTGT
A535956_S040348-03_S040348_E12   ---------- ---------- ---------- ---------- ----------
A535956_S040348-03_S040348_F12   CGGTCGAAGG TCTGCGTGTG ACGGGCACCG CGAACCACCC GTTGTTGTGT


                                 ....|....| ....|....| ....|....| ....|....| ....|....|
                                         1810       1820       1830       1840       1850
Read_Alignment_Pep_2_Insert      TTGGTCGACG TCGCCGGGGT GCCGACCCTG CTGTGGAAGC TGATCGACGA
A535956_S040348-03_PET-SEQ_C12   ---------- ---------- ---------- ---------- ----------
A535956_S040348-03_PET-SEQ_D12   TTGGTCGACG TCGCCGGGGT GCCGACCCTG CTGTGGAAGC TGATCGACGA
A535956_S040348-03_S040348_E12   ---------- ---------- ---------- ---------- ----------
A535956_S040348-03_S040348_F12   TTGGTCGACG TCGCCGGGGT GCCGACCCTG CTG------- ----------


                                 ....|....| ....|....| ....|....| ....|....| ....|....|
                                         1860       1870       1880       1890       1900
Read_Alignment_Pep_2_Insert      AATCAAGCCG GGCGATTACG CGGTGATTCA ACGCAGCGCA TTCAGCGTCG
A535956_S040348-03_PET-SEQ_C12   ---------- ---------- ---------- ---------- ----------
A535956_S040348-03_PET-SEQ_D12   AATCAAGCCG GGCGATTACG CGGTGATTCA ACGCAGCGCA TTCAGCGTCG
A535956_S040348-03_S040348_E12   ---------- ---------- ---------- ---------- ----------
A535956_S040348-03_S040348_F12   ---------- ---------- ---------- ---------- ----------


                                 ....|....| ....|....| ....|....| ....|....| ....|....|
                                         1910       1920       1930       1940       1950
Read_Alignment_Pep_2_Insert      ACTGTGCAGG TTTTGCCCGC GGGAAACCCG AATTTGCGCC CACAACCTAC
A535956_S040348-03_PET-SEQ_C12   ---------- ---------- ---------- ---------- ----------
A535956_S040348-03_PET-SEQ_D12   ACTGTGCAGG TTTTGCCCGC GGGAAACCCG AATTTGCGCC CACAACCTAC
A535956_S040348-03_S040348_E12   ---------- ---------- ---------- ---------- ----------
A535956_S040348-03_S040348_F12   ---------- ---------- ---------- ---------- ----------


                                 ....|....| ....|....| ....|....| ....|....| ....|....|
                                         1960       1970       1980       1990       2000
```

```
Read_Alignment_Pep_2_Insert      ACAGTCGGCG TCCCTGGACT GGTGCGTTTC TTGGAAGCAC ACCACCGGGA
A535956_S040348-03_PET-SEQ_C12   ---------- ---------- ---------- ---------- ----------
A535956_S040348-03_PET-SEQ_D12   ACAGTCGGCG TCCCTGGACT GGTGCGTTTC TTGGAAGCAC ACCACCGGGA
A535956_S040348-03_S040348_E12   ---------- ---------- ---------- ---------- ----------
A535956_S040348-03_S040348_F12   ---------- ---------- ---------- ---------- ----------


                                 ....|....| ....|....| ....|....| ....|....| ....|....|
                                         2010       2020       2030       2040       2050
Read_Alignment_Pep_2_Insert      CCCGGACGCC CAAGCTATCG CCGACGAGCT GACCGACGGG CGGTTCTACT
A535956_S040348-03_PET-SEQ_C12   ---------- ---------- ---------- ---------- ----------
A535956_S040348-03_PET-SEQ_D12   CCCGGACGCC CAAGCTATCG CCGACGAGCT GACCGACGGG CGGTTCTACT
A535956_S040348-03_S040348_E12   ---------- ---------- ---------- ---------- ----------
A535956_S040348-03_S040348_F12   ---------- ---------- ---------- ---------- ----------


                                 ....|....| ....|....| ....|....| ....|....| ....|....|
                                         2060       2070       2080       2090       2100
Read_Alignment_Pep_2_Insert      ACGCGAAAGT CGCCAGTGTC ACCGACGCTG GCGTGCAGCC GGTGTATAGC
A535956_S040348-03_PET-SEQ_C12   ---------- ---------- ---------- ---------- ----------
A535956_S040348-03_PET-SEQ_D12   ACGCGAAAGT CGCCAGTGTC ACCGACGCTG GCGTGCAGCC GGTGTATAGC
A535956_S040348-03_S040348_E12   ---------- ---------- ---------- ---------- ----------
A535956_S040348-03_S040348_F12   ---------- ---------- ---------- ---------- ----------


                                 ....|....| ....|....| ....|....| ....|....| ....|....|
                                         2110       2120       2130       2140       2150
Read_Alignment_Pep_2_Insert      CTTCGTGTCG ACACGGCAGA CCACGCGTTT ATCACGAACG GGTTCGTCAG
A535956_S040348-03_PET-SEQ_C12   ---------- ---------- ---------- ---------- ----------
A535956_S040348-03_PET-SEQ_D12   CTTCGTGTCG ACACGGCAGA CCACGCGTTT ATCACGAACG GGTTCGTCAG
A535956_S040348-03_S040348_E12   ---------- ---------- ---------- ---------- ----------
A535956_S040348-03_S040348_F12   ---------- ---------- ---------- ---------- ----------


                                 ....|....| ....|....| ....|....| ....|....| ....|....|
                                         2160       2170       2180       2190       2200
Read_Alignment_Pep_2_Insert      CCACGCTACT GGCCTCACTG GTCTGAACTC AGGCCTCACG ACAAATCCTG
A535956_S040348-03_PET-SEQ_C12   ---------- ---------- ---------- ---------- ----------
A535956_S040348-03_PET-SEQ_D12   CCACGCTACT GGCCTCACTG GTCTGAACTC AGGCCTCACG ACAAATCCTG
A535956_S040348-03_S040348_E12   ---------- ---------- ---------- ---------- ----------
A535956_S040348-03_S040348_F12   ---------- ---------- ---------- ---------- ----------


                                 ....|....| ....|....| ....|....| ....|....| ....|....|
                                         2210       2220       2230       2240       2250
Read_Alignment_Pep_2_Insert      GTGTATCCGC TTGGCAGGTC AACACAGCTT ATACTGCGGG ACAATTGGTC
A535956_S040348-03_PET-SEQ_C12   ---------- ---------- ---------- ---------- ----------
A535956_S040348-03_PET-SEQ_D12   GTGTATCCGC TTGGCAGGTC AACACAGCTT ATACTGCGGG ACAATTGGTC
A535956_S040348-03_S040348_E12   ---------- ---------- ---------- ---------- ----------
A535956_S040348-03_S040348_F12   ---------- ---------- ---------- ---------- ----------


                                 ....|....| ....|....| ....|....| ....|....| ....|....|
                                         2260       2270       2280       2290       2300
Read_Alignment_Pep_2_Insert      ACATATAACG GCAAGACGTA TAAATGTTTG CAGCCCCACA CCTCCTTGGC
A535956_S040348-03_PET-SEQ_C12   ---------- ---------- ---------- ---------- ----------
A535956_S040348-03_PET-SEQ_D12   ACATATAACG GCAAGACGTA TAAATGTTTG CAGCCCCACA CCTCCTTGGC
A535956_S040348-03_S040348_E12   ---------- ---------- ---------- ---------- ----------
A535956_S040348-03_S040348_F12   ---------- ---------- ---------- ---------- ----------


                                 ....|....| ....|....| ....|....| ....|....| ....|.
                                         2310       2320       2330       2340
Read_Alignment_Pep_2_Insert      AGGATGGGAA CCATCCAACG TTCCTGCCTT GTGGCAGCTT CAATAA
A535956_S040348-03_PET-SEQ_C12   ---------- ---------- ---------- ---------- ------
A535956_S040348-03_PET-SEQ_D12   AGGATGGGAA CCATCCAACG TTCCTGCCTT GTGGCAGCTT CAATAA
A535956_S040348-03_S040348_E12   ---------- ---------- ---------- ---------- ------
A535956_S040348-03_S040348_F12   ---------- ---------- ---------- ---------- ------
```

```
1 10 20 30 40 50 60 70 80 90 100 110 120 130
Pep_2_Input_Designed    ATGTGCTTTGCCAAGGGTACCAATGTTTTAATGGCGGATGGGTCTATTGAATGTATTGAAAACATTGAGGTTGGTAATAAGGTCATGGGTAAAGATGGCAGACCTCGTGAGGTAATTAAATTGCCCAGAGGAAGAGAA
Pep_2_Output_Sequenced  ATGTGCTTTGCCAAGGGTACCAATGTTTTAATGGCGGATGGGTCTATTGAATGTATTGAAAACATTGAGGTTGGTAATAAGGTCATGGGTAAAGATGGCAGACCTCGTGAGGTAATTAAATTGCCCAGAGGAAGAGAA

140 150 160 170 180 190 200 210 220 230 240 250 260 270
Pep_2_Input_Designed    ACTATGTACAGCGTCGTGCAGAAAAGTCAGCACAGAGCCCACAAAAGTGACTCAAGTCGTGAAGTGCCAGAATTACTCAAGTTTACGTGTAATGCGACCCATGAGTTGGTTGTTAGAACACCTCGTAGTGTCCGCCGT
Pep_2_Output_Sequenced  ACTATGTACAGCGTCGTGCAGAAAAGTCAGCACAGAGCCCACAAAAGTGACTCAAGTCGTGAAGTGCCAGAATTACTCAAGTTTACGTGTAATGCGACCCATGAGTTGGTTGTTAGAACACCTCGTAGTGTCCGCCGT

280 290 300 310 320 330 340 350 360 370 380 390 400 410
Pep_2_Input_Designed    TTGTCTCGTACCATTAAGGGTGTCGAATATTTTGAAGTTATTACTTTTGAGATGGGCCAAAAGAAAGCCCCCGACGGTAGAATTGTTGAGCTTGTCAAGGAAGTTTCAAAGAGCTACCCAATATCTGAGGGGCCTGAG
Pep_2_Output_Sequenced  TTGTCTCGTACCATTAAGGGTGTCGAATATTTTGAAGTTATTACTTTTGAGATGGGCCAAAAGAAAGCCCCCGACGGTAGAATTGTTGAGCTTGTCAAGGAAGTTTCAAAGAGCTACCCAATATCTGAGGGGCCTGAG

420 430 440 450 460 470 480 490 500 510 520 530 540 550
Pep_2_Input_Designed    AGAGCCAACGAATTAGTAGAATCCTATAGAAAGGCTTCAAATAAAGCCTATTTTGAGTGGACTATTGAGGCCAGGGACCTTTCTCTGTTGGGTTCCCATGTTCGTAAAGCTACCTACCAGACTTACGCTCCAATTCTT
Pep_2_Output_Sequenced  AGAGCCAACGAATTAGTAGAATCCTATAGAAAGGCTTCAAATAAAGCCTATTTTGAGTGGACTATTGAGGCCAGGGACCTTTCTCTGTTGGGTTCCCATGTTCGTAAAGCTACCTACCAGACTTACGCTCCAATTCTT

560 570 580 590 600 610 620 630 640 650 660 670 680 690
Pep_2_Input_Designed    TATGAGAATGACCACTTTTTCGACTACATGCAAAAAAGTAAGTTTCATCTCACCATTGAAGGTCCAAAAGTACTTGCTTATTTACTTGGTTTATGGATTGGTGATGGATTGTCTGACAGGGCAACTTTTTCGGTTGAT
Pep_2_Output_Sequenced  TATGAGAATGACCACTTTTTCGACTACATGCAAAAAAGTAAGTTTCATCTCACCATTGAAGGTCCAAAAGTACTTGCTTATTTACTTGGTTTATGGATTGGTGATGGATTGTCTGACAGGGCAACTTTTTCGGTTGAT

700 710 720 730 740 750 760 770 780 790 800 810 820
Pep_2_Input_Designed    TCCAGAGATACTTCTTTGATGGAACGTGTTACTGAATATGCTGAAAAGTTGAATTTGTGCGCCGAGTATAAGGACAGAAAAGAACCACAAGTTGCCAAAACTGTTAATTTGTACTCTAAAGTTGTCAGAGGTGCCAGC
Pep_2_Output_Sequenced  TCCAGAGATACTTCTTTGATGGAACGTGTTACTGAATATGCTGAAAAGTTGAATTTGTGCGCCGAGTATAAGGACAGAAAAGAACCACAAGTTGCCAAAACTGTTAATTTGTACTCTAAAGTTGTCAGAGGTGCCAGC

830 840 850 860 870 880 890 900 910 920 930 940 950 960
Pep_2_Input_Designed    ACAAATCCTGGTGTATCCGCTTGGCAGGTCAACACAGCTTATACTGCGGGACAATTGGTCACATATAACGGCAAGACGTATAAATGTTTGCAGCCCCACACCTCCTTGGCAGGATGGGAACCATCCAACGTTCCTGCC
Pep_2_Output_Sequenced  ACAAATCCTGGTGTATCCGCTTGGCAGGTCAACACAGCTTATACTGCGGGACAATTGGTCACATATAACGGCAAGACGTATAAATGTTTGCAGCCCCACACCTCCTTGGCAGGATGGGAACCATCCAACGTTCCTGCC

970 980 990 1,000 1,010 1,020 1,030 1,040 1,050 1,060 1,070 1,080 1,090 1,100
Pep_2_Input_Designed    TTGTGGCAGCTTCAAGGTGGCCACGGTGGTATTCGCAATAATCTTAATACTGAGAATCCATTATGGGACGCTATTGTTGGCTTAGGATTCTTGAAGGACGGTGTCAAAAATATTCCTTCTTTCTTGTCTACGGACAAT
Pep_2_Output_Sequenced  TTGTGGCAGCTTCAAGGTGGCCACGGTGGTATTCGCAATAATCTTAATACTGAGAATCCATTATGGGACGCTATTGTTGGCTTAGGATTCTTGAAGGACGGTGTCAAAAATATTCCTTCTTTCTTGTCTACGGACAAT

1,110 1,120 1,130 1,140 1,150 1,160 1,170 1,180 1,190 1,200 1,210 1,220 1,230 1,240
Pep_2_Input_Designed    ATCGGTACTCGTGAAACATTTCTTGCTGGTCTAATTGATTCTGATGGCTATGTTACTGATGAGCATGGTATTAAAGCAACAATAAAGACAATTCATACTTCTGTCAGAGATGGTTTGGTTTCCCTTGCTCGTTCTTTA
Pep_2_Output_Sequenced  ATCGGTACTCGTGAAACATTTCTTGCTGGTCTAATTGATTCTGATGGCTATGTTACTGATGAGCATGGTATTAAAGCAACAATAAAGACAATTCATACTTCTGTCAGAGATGGTTTGGTTTCCCTTGCTCGTTCTTTA

1,250 1,260 1,270 1,280 1,290 1,300 1,310 1,320 1,330 1,340 1,350 1,360 1,370 1,380
Pep_2_Input_Designed    GGCTTAGTAGTCTCGGTTAACGCAGAACCTGCTAAGGTTGACATGAATGTCACCAAACATAAAATTAGTTATGCTATTTATATGTCTGGTGGAGATGTTTTGCTTAACGTTCTTTCGAAGTGTGCTGGCTCTAAAAAA
Pep_2_Output_Sequenced  GGCTTAGTAGTCTCGGTTAACGCAGAACCTGCTAAGGTTGACATGAATGTCACCAAACATAAAATTAGTTATGCTATTTATATGTCTGGTGGAGATGTTTTGCTTAACGTTCTTTCGAAGTGTGCTGGCTCTAAAAAA

1,390 1,400 1,410 1,420 1,430 1,440 1,450 1,460 1,470 1,480 1,490 1,500 1,510
Pep_2_Input_Designed    TTCAGGCCTGCTCCCGCCGCTGCTTTTGCACGTGAGTGCCGCGGATTTTATTTCGAGTTACAAGAATTGAAGGAAGATGATTATTATGGGATTACTTTATCTGATGATTCTGATCATCAGTTTTTGCTTGGATCTCAG
Pep_2_Output_Sequenced  TTCAGGCCTGCTCCCGCCGCTGCTTTTGCACGTGAGTGCCGCGGATTTTATTTCGAGTTACAAGAATTGAAGGAAGATGATTATTATGGGATTACTTTATCTGATGATTCTGATCATCAGTTTTTGCTTGGATCTCAG

1,520 1,530 1,540 1,550 1,560 1,570 1,580 1,590 1,600 1,610 1,620 1,630 1,640 1,650
Pep_2_Input_Designed    GTTGTTGTACAGAACAACCAAATTACCAAACCTAATGATGTGTATTGCATCACGGGAGATGCACTGGTTGCCCTACCCGAGGGCGAGTCGGTACGCATCGCCGACATCGTGCCGGGTGCGCGGCCCAACAGTGACAAC
Pep_2_Output_Sequenced  GTTGTTGTACAGAACAACCAAATTACCAAACCTAATGATGTGTATTGCATCACGGGAGATGCACTGGTTGCCCTACCCGAGGGCGAGTCGGTACGCATCGCCGACATCGTGCCGGGTGCGCGGCCCAACAGTGACAAC

1,660 1,670 1,680 1,690 1,700 1,710 1,720 1,730 1,740 1,750 1,760 1,770 1,780 1,790
Pep_2_Input_Designed    GCCATCGACCTGAAAGTCCTTGACCGGCATGGCAATCCCGTGCTCGCCGACCGGCTGTTCCACTCCGGCGAGCATCCGGTGTACACGGTGCGTACGGTCGAAGGTCTGCGTGTGACGGGCACCGCGAACCACCCGTTG
Pep_2_Output_Sequenced  GCCATCGACCTGAAAGTCCTTGACCGGCATGGCAATCCCGTGCTCGCCGACCGGCTGTTCCACTCCGGCGAGCATCCGGTGTACACGGTGCGTACGGTCGAAGGTCTGCGTGTGACGGGCACCGCGAACCACCCGTTG

1,800 1,810 1,820 1,830 1,840 1,850 1,860 1,870 1,880 1,890 1,900 1,910 1,920 1,930
Pep_2_Input_Designed    TTGTGTTTGGTCGACGTCGCCGGGGTGCCGACCCTGCTGTGGAAGCTGATCGACGAAATCAAGCCGGGCGATTACGCGGTGATTCAACGCAGCGCATTCAGCGTCGACTGTGCAGGTTTTGCCCGCGGGAAACCCGAA
Pep_2_Output_Sequenced  TTGTGTTTGGTCGACGTCGCCGGGGTGCCGACCCTGCTGTGGAAGCTGATCGACGAAATCAAGCCGGGCGATTACGCGGTGATTCAACGCAGCGCATTCAGCGTCGACTGTGCAGGTTTTGCCCGCGGGAAACCCGAA

1,940 1,950 1,960 1,970 1,980 1,990 2,000 2,010 2,020 2,030 2,040 2,050 2,060 2,070
Pep_2_Input_Designed    TTTGCGCCCACAACCTACACAGTCGGCGTCCCTGGACTGGTGCGTTTCTTGGAAGCACACCACCGGGACCCGGACGCCCAAGCTATCGCCGACGAGCTGACCGACGGGCGGTTCTACTACGCGAAAGTCGCCAGTGTC
Pep_2_Output_Sequenced  TTTGCGCCCACAACCTACACAGTCGGCGTCCCTGGACTGGTGCGTTTCTTGGAAGCACACCACCGGGACCCGGACGCCCAAGCTATCGCCGACGAGCTGACCGACGGGCGGTTCTACTACGCGAAAGTCGCCAGTGTC

2,080 2,090 2,100 2,110 2,120 2,130 2,140 2,150 2,160 2,170 2,180 2,190 2,200
Pep_2_Input_Designed    ACCGACGCTGGCGTGCAGCCGGTGTATAGCCTTCGTGTCGACACGGCAGACCACGCGTTTATCACGAACGGGTTCGTCAGCCACGCTACTGGCCTCACTGGTCTGAACTCAGGCCTCACGACAAATCCTGGTGTATCC
Pep_2_Output_Sequenced  ACCGACGCTGGCGTGCAGCCGGTGTATAGCCTTCGTGTCGACACGGCAGACCACGCGTTTATCACGAACGGGTTCGTCAGCCACGCTACTGGCCTCACTGGTCTGAACTCAGGCCTCACGACAAATCCTGGTGTATCC

2,210 2,220 2,230 2,240 2,250 2,260 2,270 2,280 2,290 2,300 2,310 2,320 2,330 2,340 2,346
Pep_2_Input_Designed    GCTTGGCAGGTCAACACAGCTTATACTGCGGGACAATTGGTCACATATAACGGCAAGACGTATAAATGTTTGCAGCCCCACACCTCCTTGGCAGGATGGGAACCATCCAACGTTCCTGCCTTGTGGCAGCTTCAATAA
Pep_2_Output_Sequenced  GCTTGGCAGGTCAACACAGCTTATACTGCGGGACAATTGGTCACATATAACGGCAAGACGTATAAATGTTTGCAGCCCCACACCTCCTTGGCAGGATGGGAACCATCCAACGTTCCTGCCTTGTGGCAGCTTCAATAA
```

Sanger_Sequencing_Pep_3_Insert

```
                                 ....|....| ....|....| ....|....| ....|....| ....|....|
                                         10         20         30         40         50
Read_Alignment_Pep_3_Insert      ATGTGCTTTG CCAAGGGTAC CAATGTTTTA ATGGCGGATG GGTCTATTGA
A535952_S040348-01_PET-SEQ_A11   ATGTGCTTTG CCAAGGGTAC CAATGTTTTA ATGGCGGATG GGTCTATTGA
A535952_S040348-01_PET-SEQ_C11   ---------- ---------- ---------- ---------- ----------
A535952_S040348-01_S040348_E11   ---------- ---------- ---------- ---------- ----------
A535952_S040348-01_S040348_G11   ---------- ---------- ---------- ---------- ----------
A535952_S040348-01_S040348_A12   ---------- ---------- ---------- ---------- ----------

                                 ....|....| ....|....| ....|....| ....|....| ....|....|
                                         60         70         80         90        100
Read_Alignment_Pep_3_Insert      ATGTATTGAA AACATTGAGG TTGGTAATAA GGTCATGGGT AAAGATGGCA
A535952_S040348-01_PET-SEQ_A11   ATGTATTGAA AACATTGAGG TTGGTAATAA GGTCATGGGT AAAGATGGCA
A535952_S040348-01_PET-SEQ_C11   ---------- ---------- ---------- ---------- ----------
A535952_S040348-01_S040348_E11   ---------- ---------- ---------- ---------- ----------
A535952_S040348-01_S040348_G11   ---------- ---------- ---------- ---------- ----------
A535952_S040348-01_S040348_A12   ---------- ---------- ---------- ---------- ----------

                                 ....|....| ....|....| ....|....| ....|....| ....|....|
                                        110        120        130        140        150
Read_Alignment_Pep_3_Insert      GACCTCGTGA GGTAATTAAA TTGCCCAGAG GAAGAGAAAC TATGTACAGC
A535952_S040348-01_PET-SEQ_A11   GACCTCGTGA GGTAATTAAA TTGCCCAGAG GAAGAGAAAC TATGTACAGC
A535952_S040348-01_PET-SEQ_C11   ---------- ---------- ---------- ---------- ----------
A535952_S040348-01_S040348_E11   ---------- ---------- ---------- ---------- ----------
A535952_S040348-01_S040348_G11   ---------- ---------- ---------- ---------- ----------
A535952_S040348-01_S040348_A12   ---------- ---------- ---------- ---------- ----------

                                 ....|....| ....|....| ....|....| ....|....| ....|....|
                                        160        170        180        190        200
Read_Alignment_Pep_3_Insert      GTCGTGCAGA AAAGTCAGCA CAGAGCCCAC AAAAGTGACT CAAGTCGTGA
A535952_S040348-01_PET-SEQ_A11   GTCGTGCAGA AAAGTCAGCA CAGAGCCCAC AAAAGTGACT CAAGTCGTGA
A535952_S040348-01_PET-SEQ_C11   ---------- ---------- ---------- ---------- ----------
A535952_S040348-01_S040348_E11   ---------- ---------- ---------- ---------- ----------
A535952_S040348-01_S040348_G11   ---------- ---------- ---------- ---------- ----------
A535952_S040348-01_S040348_A12   ---------- ---------- ---------- ---------- ----------

                                 ....|....| ....|....| ....|....| ....|....| ....|....|
                                        210        220        230        240        250
Read_Alignment_Pep_3_Insert      AGTGCCAGAA TTACTCAAGT TTACGTGTAA TGCGACCCAT GAGTTGGTTG
A535952_S040348-01_PET-SEQ_A11   AGTGCCAGAA TTACTCAAGT TTACGTGTAA TGCGACCCAT GAGTTGGTTG
A535952_S040348-01_PET-SEQ_C11   ---------- ---------- ---------- ---------- ----------
A535952_S040348-01_S040348_E11   ---------- ---------- ---------- ---------- ----------
A535952_S040348-01_S040348_G11   ---------- ---------- ---------- ---------- ----------
A535952_S040348-01_S040348_A12   ---------- ---------- ---------- ---------- ----------

                                 ....|....| ....|....| ....|....| ....|....| ....|....|
                                        260        270        280        290        300
Read_Alignment_Pep_3_Insert      TTAGAACACC TCGTAGTGTC CGCCGTTTGT CTCGTACCAT TAAGGGTGTC
A535952_S040348-01_PET-SEQ_A11   TTAGAACACC TCGTAGTGTC CGCCGTTTGT CTCGTACCAT TAAGGGTGTC
A535952_S040348-01_PET-SEQ_C11   ---------- ---------- ---------- ---------- ----------
A535952_S040348-01_S040348_E11   ---------- ---------- ---------- ---------- ----------
A535952_S040348-01_S040348_G11   ---------- ---------- ---------- ---------- ----------
A535952_S040348-01_S040348_A12   ---------- ---------- ---------- ---------- ----------

                                 ....|....| ....|....| ....|....| ....|....| ....|....|
                                        310        320        330        340        350
Read_Alignment_Pep_3_Insert      GAATATTTTG AAGTTATTAC TTTTGAGATG GGCCAAAAGA AAGCCCCCGA
A535952_S040348-01_PET-SEQ_A11   GAATATTTTG AAGTTATTAC TTTTGAGATG GGCCAAAAGA AAGCCCCCGA
A535952_S040348-01_PET-SEQ_C11   ---------- ---------- ---------- ---------- ----------
A535952_S040348-01_S040348_E11   ---------- ---------- ---------- ---------- ----------
A535952_S040348-01_S040348_G11   ---------- ---------- ---------- ---------- ----------
A535952_S040348-01_S040348_A12   ---------- ---------- ---------- ---------- ----------
```

```
                                  ....|....| ....|....| ....|....| ....|....| ....|....|
                                          360        370        380        390        400
Read_Alignment_Pep_3_Insert       CGGTAGAATT GTTGAGCTTG TCAAGGAAGT TTCAAAGAGC TACCCAATAT
A535952_S040348-01_PET-SEQ_A11    CGGTAGAATT GTTGAGCTTG TCAAGGAAGT TTCAAAGAGC TACCCAATAT
A535952_S040348-01_PET-SEQ_C11    ---------- ---------- ---------- ---------- ----------
A535952_S040348-01_S040348_E11    ---------- ---------- ---------- ---------- ----------
A535952_S040348-01_S040348_G11    ---------- ---------- ---------- ---------- ----------
A535952_S040348-01_S040348_A12    ---------- ---------- ---------- ---------- ----------

                                  ....|....| ....|....| ....|....| ....|....| ....|....|
                                          410        420        430        440        450
Read_Alignment_Pep_3_Insert       CTGAGGGGCC TGAGAGAGCC AACGAATTAG TAGAATCCTA TAGAAAGGCT
A535952_S040348-01_PET-SEQ_A11    CTGAGGGGCC TGAGAGAGCC AACGAATTAG TAGAATCCTA TAGAAAGGCT
A535952_S040348-01_PET-SEQ_C11    ---------- ---------- ---------- ---------- ----------
A535952_S040348-01_S040348_E11    ---------- ---------- ---------- ---------- ----------
A535952_S040348-01_S040348_G11    ---------- ---------- ---------- ---------- ----------
A535952_S040348-01_S040348_A12    ---------- ---------- ---------- ---------- ----------

                                  ....|....| ....|....| ....|....| ....|....| ....|....|
                                          460        470        480        490        500
Read_Alignment_Pep_3_Insert       TCAAATAAAG CCTATTTTGA GTGGACTATT GAGGCCAGGG ACCTTTCTCT
A535952_S040348-01_PET-SEQ_A11    TCAAATAAAG CCTATTTTGA GTGGACTATT GAGGCCAGGG ACCTTTCTCT
A535952_S040348-01_PET-SEQ_C11    ---------- ---------- ---------- ---------- ----------
A535952_S040348-01_S040348_E11    ---------- ---------- ---------- ---GCCAGGG ACCTTTCTCT
A535952_S040348-01_S040348_G11    ---------- ---------- ---------- ---------- ----------
A535952_S040348-01_S040348_A12    ---------- ---------- ---------- ---------- ----------

                                  ....|....| ....|....| ....|....| ....|....| ....|....|
                                          510        520        530        540        550
Read_Alignment_Pep_3_Insert       GTTGGGTTCC CATGTTCGTA AAGCTACCTA CCAGACTTAC GCTCCAATTC
A535952_S040348-01_PET-SEQ_A11    GTTGGGTTCC CATGTTCGTA AAGCTACCTA CCAGACTTAC GCTCCAATTC
A535952_S040348-01_PET-SEQ_C11    ---------- ---------- ---------- ---------- ----------
A535952_S040348-01_S040348_E11    GTTGGGTTCC CATGTTCGTA AAGCTACCTA CCAGACTTAC GCTCCAATTC
A535952_S040348-01_S040348_G11    ---------- ---------- ---------- ---------- ----------
A535952_S040348-01_S040348_A12    ---------- ---------- ---------- ---------- ----------

                                  ....|....| ....|....| ....|....| ....|....| ....|....|
                                          560        570        580        590        600
Read_Alignment_Pep_3_Insert       TTTATGAGAA TGACCACTTT TTCGACTACA TGCAAAAAAG TAAGTTTCAT
A535952_S040348-01_PET-SEQ_A11    TTTATGAGAA TGACCACTTT TTCGACTACA TGCAAAAAAG TAAGTTTCAT
A535952_S040348-01_PET-SEQ_C11    ---------- ---------- ---------- ---------- ----------
A535952_S040348-01_S040348_E11    TTTATGAGAA TGACCACTTT TTCGACTACA TGCAAAAAAG TAAGTTTCAT
A535952_S040348-01_S040348_G11    ---------- ---------- ---------- ---------- ----------
A535952_S040348-01_S040348_A12    ---------- ---------- ---------- ---------- ----------

                                  ....|....| ....|....| ....|....| ....|....| ....|....|
                                          610        620        630        640        650
Read_Alignment_Pep_3_Insert       CTCACCATTG AAGGTCCAAA AGTACTTGCT TATTTACTTG GTTTATGGAT
A535952_S040348-01_PET-SEQ_A11    CTCACCATTG AAGGTCCAAA AGTACTTGCT TATTTACTTG GTTTATGGAT
A535952_S040348-01_PET-SEQ_C11    ---------- ---------- ---------- ---------- ----------
A535952_S040348-01_S040348_E11    CTCACCATTG AAGGTCCAAA AGTACTTGCT TATTTACTTG GTTTATGGAT
A535952_S040348-01_S040348_G11    ---------- ---------- ---------- ---------- ----------
A535952_S040348-01_S040348_A12    ---------- ---------- ---------- ---------- ----------

                                  ....|....| ....|....| ....|....| ....|....| ....|....|
                                          660        670        680        690        700
Read_Alignment_Pep_3_Insert       TGGTGATGGA TTGTCTGACA GGGCAACTTT TTCGGTTGAT TCCAGAGATA
A535952_S040348-01_PET-SEQ_A11    TGGTGATGG- ---------- ---------- ---------- ----------
A535952_S040348-01_PET-SEQ_C11    ---------- ---------- ---------- ---------- ----------
A535952_S040348-01_S040348_E11    TGGTGATGGA TTGTCTGACA GGGCAACTTT TTCGGTTGAT TCCAGAGATA
A535952_S040348-01_S040348_G11    ---------- ---------- ---------- ---------- ----------
A535952_S040348-01_S040348_A12    ---------- ---------- ---------- ---------- ----------
```

```
                                 ....|....| ....|....| ....|....| ....|....| ....|....|
                                         710        720        730        740        750
Read_Alignment_Pep_3_Insert      CTTCTTTGAT GGAACGTGTT ACTGAATATG CTGAAAAGTT GAATTTGTGC
A535952_S040348-01_PET-SEQ_A11   ---------- ---------- ---------- ---------- ----------
A535952_S040348-01_PET-SEQ_C11   ---------- ---------- ---------- ---------- ----------
A535952_S040348-01_S040348_E11   CTTCTTTGAT GGAACGTGTT ACTGAATATG CTGAAAAGTT GAATTTGTGC
A535952_S040348-01_S040348_G11   ---------- ---------- ---------- ---------- ----------
A535952_S040348-01_S040348_A12   ---------- ---------- ---------- ---------- ----------

                                 ....|....| ....|....| ....|....| ....|....| ....|....|
                                         760        770        780        790        800
Read_Alignment_Pep_3_Insert      GCCGAGTATA AGGACAGAAA AGAACCACAA GTTGCCAAAA CTGTTAATTT
A535952_S040348-01_PET-SEQ_A11   ---------- ---------- ---------- ---------- ----------
A535952_S040348-01_PET-SEQ_C11   ---------- ---------- ---------- ---------- ----------
A535952_S040348-01_S040348_E11   GCCGAGTATA AGGACAGAAA AGAACCACAA GTTGCCAAAA CTGTTAATTT
A535952_S040348-01_S040348_G11   ---------- ---------- ---------- ---------- ----------
A535952_S040348-01_S040348_A12   ---------- ---------- ---------- ---------- ----------

                                 ....|....| ....|....| ....|....| ....|....| ....|....|
                                         810        820        830        840        850
Read_Alignment_Pep_3_Insert      GTACTCTAAA GTTGTCAGAG GTGCCAGCAC AAATCCTGGT GTATCCGCTT
A535952_S040348-01_PET-SEQ_A11   ---------- ---------- ---------- ---------- ----------
A535952_S040348-01_PET-SEQ_C11   ---------- ---------- ---------- ---------- ----------
A535952_S040348-01_S040348_E11   GTACTCTAAA GTTGTCAGAG GTGCCAGCAC AAATCCTGGT GTATCCGCTT
A535952_S040348-01_S040348_G11   ---------- ---------- ---------- ---------- ----------
A535952_S040348-01_S040348_A12   ---------- ---------- ---------- ---------- ----------

                                 ....|....| ....|....| ....|....| ....|....| ....|....|
                                         860        870        880        890        900
Read_Alignment_Pep_3_Insert      GGCAGGTCAA CACAGCTTAT ACTGCGGGAC AATTGGTCAC ATATAACGGC
A535952_S040348-01_PET-SEQ_A11   ---------- ---------- ---------- ---------- ----------
A535952_S040348-01_PET-SEQ_C11   ---------- ---------- ---------- ---------- ----------
A535952_S040348-01_S040348_E11   GGCAGGTCAA CACAGCTTAT ACTGCGGGAC AATTGGTCAC ATATAACGGC
A535952_S040348-01_S040348_G11   ---------- ---------- ---------- ---------- ----------
A535952_S040348-01_S040348_A12   ---------- ---------- ---------- ---------- ----------

                                 ....|....| ....|....| ....|....| ....|....| ....|....|
                                         910        920        930        940        950
Read_Alignment_Pep_3_Insert      AAGACGTATA AATGTTTGCA GCCCCACACC TCCTTGGCAG GATGGGAACC
A535952_S040348-01_PET-SEQ_A11   ---------- ---------- ---------- ---------- ----------
A535952_S040348-01_PET-SEQ_C11   ---------- ---------- ---------- ---------- ----------
A535952_S040348-01_S040348_E11   AAGACGTATA AATGTTTGCA GCCCCACACC TCCTTGGCAG GATGGGAACC
A535952_S040348-01_S040348_G11   ---------- ---------- ---------- ---------- ----------
A535952_S040348-01_S040348_A12   ---------- ---------- ---------- ---------- ----------

                                 ....|....| ....|....| ....|....| ....|....| ....|....|
                                         960        970        980        990        1000
Read_Alignment_Pep_3_Insert      ATCCAACGTT CCTGCCTTGT GGCAGCTTCA AGGTGGCCAC GGTGGTATTC
A535952_S040348-01_PET-SEQ_A11   ---------- ---------- ---------- ---------- ----------
A535952_S040348-01_PET-SEQ_C11   ---------- ---------- ---------- ---------- ----------
A535952_S040348-01_S040348_E11   ATCCAACGTT CCTGCCTTGT GGCAGCTTCA AGGTGGCCAC GGTGGTATTC
A535952_S040348-01_S040348_G11   ---------- ---------- ---------- ---------- ----------
A535952_S040348-01_S040348_A12   ---------- ---------- ---------- ---------- ----------

                                 ....|....| ....|....| ....|....| ....|....| ....|....|
                                         1010       1020       1030       1040       1050
Read_Alignment_Pep_3_Insert      GCAATAATCT TAATACTGAG AATCCATTAT GGGACGCTAT TGTTGGCTTA
A535952_S040348-01_PET-SEQ_A11   ---------- ---------- ---------- ---------- ----------
A535952_S040348-01_PET-SEQ_C11   ---------- ---------- ---------- ---------- ----------
A535952_S040348-01_S040348_E11   GCAATAATCT TAATACTGAG AATCCATTAT GGGACGCTAT TGTTGGCTTA
A535952_S040348-01_S040348_G11   ---------- ---------- ---------- ---------- ----------
A535952_S040348-01_S040348_A12   ---------- ---------- ---------- ---------- ----------
```

```
                                 ....|....| ....|....| ....|....| ....|....| ....|....|
                                         1060       1070       1080       1090       1100
Read_Alignment_Pep_3_Insert      GGATTCTTGA AGGACGGTGT CAAAAATATT CCTTCTTTCT TGTCTACGGA
A535952_S040348-01_PET-SEQ_A11   ---------- ---------- ---------- ---------- ----------
A535952_S040348-01_PET-SEQ_C11   ---------- ---------- ---------- ---------- ----------
A535952_S040348-01_S040348_E11   GGATTCTTGA AGGACGGTGT CAAAAATATT CCTTCTTTCT TGTCTACGGA
A535952_S040348-01_S040348_G11   ---------- ---------- ---------- ---------- ----------
A535952_S040348-01_S040348_A12   ---------- ---------- ---------- ---------- ----------


                                 ....|....| ....|....| ....|....| ....|....| ....|....|
                                         1110       1120       1130       1140       1150
Read_Alignment_Pep_3_Insert      CAATATCGGT ACTCGTGAAA CATTTCTTGC TGGTCTAATT GATTCTGATG
A535952_S040348-01_PET-SEQ_A11   ---------- ---------- ---------- ---------- ----------
A535952_S040348-01_PET-SEQ_C11   ---------- ---------- ---------- ---------- ----------
A535952_S040348-01_S040348_E11   CAATATCGGT ACTCGTGAAA CATTTCTTGC TGGTCTAATT GATTCTGATG
A535952_S040348-01_S040348_G11   ----ATCGGT ACTCGTGAAA CATTTCTTGC TGGTCTAATT GATTCTGATG
A535952_S040348-01_S040348_A12   ---------- ---------- ---------- ---------- ----------


                                 ....|....| ....|....| ....|....| ....|....| ....|....|
                                         1160       1170       1180       1190       1200
Read_Alignment_Pep_3_Insert      GCTATGTTAC TGATGAGCAT GGTATTAAAG CAACAATAAA GACAATTCAT
A535952_S040348-01_PET-SEQ_A11   ---------- ---------- ---------- ---------- ----------
A535952_S040348-01_PET-SEQ_C11   ---------- ---------- ---------- ---------- ----------
A535952_S040348-01_S040348_E11   GCTATGTTAC TGATGAGCAT GGTATTAAAG CAACAATAAA GACAATTCAT
A535952_S040348-01_S040348_G11   GCTATGTTAC TGATGAGCAT GGTATTAAAG CAACAATAAA GACAATTCAT
A535952_S040348-01_S040348_A12   ---------- ---------- ---------- ---------- ----------


                                 ....|....| ....|....| ....|....| ....|....| ....|....|
                                         1210       1220       1230       1240       1250
Read_Alignment_Pep_3_Insert      ACTTCTGTCA GAGATGGTTT GGTTTCCCTT GCTCGTTCTT TAGGCTTAGT
A535952_S040348-01_PET-SEQ_A11   ---------- ---------- ---------- ---------- ----------
A535952_S040348-01_PET-SEQ_C11   ---------- ---------- ---------- ---------- ----------
A535952_S040348-01_S040348_E11   ACTTCTG--- ---------- ---------- ---------- ----------
A535952_S040348-01_S040348_G11   ACTTCTGTCA GAGATGGTTT GGTTTCCCTT GCTCGTTCTT TAGGCTTAGT
A535952_S040348-01_S040348_A12   ---------- ---------- ---------- ---------- ----------


                                 ....|....| ....|....| ....|....| ....|....| ....|....|
                                         1260       1270       1280       1290       1300
Read_Alignment_Pep_3_Insert      AGTCTCGGTT AACGCAGAAC CTGCTAAGGT TGACATGAAT GTCACCAAAC
A535952_S040348-01_PET-SEQ_A11   ---------- ---------- ---------- ---------- ----------
A535952_S040348-01_PET-SEQ_C11   ---------- ---------- ---------- ---------- ----------
A535952_S040348-01_S040348_E11   ---------- ---------- ---------- ---------- ----------
A535952_S040348-01_S040348_G11   AGTCTCGGTT AACGCAGAAC CTGCTAAGGT TGACATGAAT GTCACCAAAC
A535952_S040348-01_S040348_A12   ---------- ---------- ---------- ---------- ----------


                                 ....|....| ....|....| ....|....| ....|....| ....|....|
                                         1310       1320       1330       1340       1350
Read_Alignment_Pep_3_Insert      ATAAAATTAG TTATGCTATT TATATGTCTG GTGGAGATGT TTTGCTTAAC
A535952_S040348-01_PET-SEQ_A11   ---------- ---------- ---------- ---------- ----------
A535952_S040348-01_PET-SEQ_C11   ---------- ---------- ---------- ---------- ----------
A535952_S040348-01_S040348_E11   ---------- ---------- ---------- ---------- ----------
A535952_S040348-01_S040348_G11   ATAAAATTAG TTATGCTATT TATATGTCTG GTGGAGATGT TTTGCTTAAC
A535952_S040348-01_S040348_A12   ---------- ---------- ---------- ---------- ----------


                                 ....|....| ....|....| ....|....| ....|....| ....|....|
                                         1360       1370       1380       1390       1400
Read_Alignment_Pep_3_Insert      GTTCTTTCGA AGTGTGCTGG CTCTAAAAAA TTCAGGCCTG CTCCCGCCGC
A535952_S040348-01_PET-SEQ_A11   ---------- ---------- ---------- ---------- ----------
A535952_S040348-01_PET-SEQ_C11   ---------- ---------- ---------- ---------- ----------
A535952_S040348-01_S040348_E11   ---------- ---------- ---------- ---------- ----------
A535952_S040348-01_S040348_G11   GTTCTTTCGA AGTGTGCTGG CTCTAAAAAA TTCAGGCCTG CTCCCGCCGC
A535952_S040348-01_S040348_A12   ---------- ---------- ---------- ---------- ----------


                                 ....|....| ....|....| ....|....| ....|....| ....|....|
```

```
                                         1410       1420       1430       1440       1450
Read_Alignment_Pep_3_Insert      TGCTTTTGCA CGTGAGTGCC GCGGATTTTA TTTCGAGTTA CAAGAATTGA
A535952_S040348-01_PET-SEQ_A11   ---------- ---------- ---------- ---------- ----------
A535952_S040348-01_PET-SEQ_C11   ---------- ---------- ---------- ---------- ----------
A535952_S040348-01_S040348_E11   ---------- ---------- ---------- ---------- ----------
A535952_S040348-01_S040348_G11   TGCTTTTGCA CGTGAGTGCC GCGGATTTTA TTTCGAGTTA CAAGAATTGA
A535952_S040348-01_S040348_A12   ---------- ---------- ---------- ---------- ----------


                                 ....|....| ....|....| ....|....| ....|....| ....|....|
                                         1460       1470       1480       1490       1500
Read_Alignment_Pep_3_Insert      AGGAAGATGA TTATTATGGG ATTACTTTAT CTGATGATTC TGATCATCAG
A535952_S040348-01_PET-SEQ_A11   ---------- ---------- ---------- ---------- ----------
A535952_S040348-01_PET-SEQ_C11   ---------- ---------- ---------- ---------- ----------
A535952_S040348-01_S040348_E11   ---------- ---------- ---------- ---------- ----------
A535952_S040348-01_S040348_G11   AGGAAGATGA TTATTATGGG ATTACTTTAT CTGATGATTC TGATCATCAG
A535952_S040348-01_S040348_A12   ---------- ---------- ---------- ---------- ----------


                                 ....|....| ....|....| ....|....| ....|....| ....|....|
                                         1510       1520       1530       1540       1550
Read_Alignment_Pep_3_Insert      TTTTTGCTTG GATCTCAGGT TGTTGTACAG AACGAGGACG AAGGCGAACA
A535952_S040348-01_PET-SEQ_A11   ---------- ---------- ---------- ---------- ----------
A535952_S040348-01_PET-SEQ_C11   ---------- ---------- ---------- ---------- ----------
A535952_S040348-01_S040348_E11   ---------- ---------- ---------- ---------- ----------
A535952_S040348-01_S040348_G11   TTTTTGCTTG GATCTCAGGT TGTTGTACAG AACGAGGACG AAGGCGAACA
A535952_S040348-01_S040348_A12   ---------- ---------- ---------- ---------- ----------


                                 ....|....| ....|....| ....|....| ....|....| ....|....|
                                         1560       1570       1580       1590       1600
Read_Alignment_Pep_3_Insert      GCCGCGCCCG TTTAACCAAA TTACCAAACC TAATGATGTG TATTGCATCA
A535952_S040348-01_PET-SEQ_A11   ---------- ---------- ---------- ---------- ----------
A535952_S040348-01_PET-SEQ_C11   ---------- ---------- ---------- ---------- ----------
A535952_S040348-01_S040348_E11   ---------- ---------- ---------- ---------- ----------
A535952_S040348-01_S040348_G11   GCCGCGCCCG TTTAACCAAA TTACCAAACC TAATGATGTG TATTGCATCA
A535952_S040348-01_S040348_A12   ---------- ---------- ---------- ---------- ----------


                                 ....|....| ....|....| ....|....| ....|....| ....|....|
                                         1610       1620       1630       1640       1650
Read_Alignment_Pep_3_Insert      CGGGAGATGC ACTGGTTGCC CTACCCGAGG GCGAGTCGGT ACGCATCGCC
A535952_S040348-01_PET-SEQ_A11   ---------- ---------- ---------- ---------- ----------
A535952_S040348-01_PET-SEQ_C11   ---------- ---------- ---------- ---------- ----------
A535952_S040348-01_S040348_E11   ---------- ---------- ---------- ---------- ----------
A535952_S040348-01_S040348_G11   CGGGAGATGC ACTGGTTGCC CTACCCGAGG GCGAGTCGGT ACGCATCGCC
A535952_S040348-01_S040348_A12   ---------- ---------- ---------- ---------- ----------


                                 ....|....| ....|....| ....|....| ....|....| ....|....|
                                         1660       1670       1680       1690       1700
Read_Alignment_Pep_3_Insert      GACATCGTGC CGGGTGCGCG GCCCAACAGT GACAACGCCA TCGACCTGAA
A535952_S040348-01_PET-SEQ_A11   ---------- ---------- ---------- ---------- ----------
A535952_S040348-01_PET-SEQ_C11   ---------- ---------- ---------- ---------- ----------
A535952_S040348-01_S040348_E11   ---------- ---------- ---------- ---------- ----------
A535952_S040348-01_S040348_G11   GACATCGTGC CGGGTGCGCG GCCCAACAGT GACAACGCCA TCGACCTGAA
A535952_S040348-01_S040348_A12   ---------- ---------- ---------- ---------- ----CCTGAA


                                 ....|....| ....|....| ....|....| ....|....| ....|....|
                                         1710       1720       1730       1740       1750
Read_Alignment_Pep_3_Insert      AGTCCTTGAC CGGCATGGCA ATCCCGTGCT CGCCGACCGG CTGTTCCACT
A535952_S040348-01_PET-SEQ_A11   ---------- ---------- ---------- ---------- ----------
A535952_S040348-01_PET-SEQ_C11   ---------- ---------- ---------- ---------- ----------
A535952_S040348-01_S040348_E11   ---------- ---------- ---------- ---------- ----------
A535952_S040348-01_S040348_G11   AGTCCTTGAC CGGCATGGCA ATCCCGTGCT CGCCGACCGG CTGTTCCACT
A535952_S040348-01_S040348_A12   AGTCCTTGAC CGGCATGGCA ATCCCGTGCT CGCCGACCGG CTGTTCCACT


                                 ....|....| ....|....| ....|....| ....|....| ....|....|
                                         1760       1770       1780       1790       1800
```

```
Read_Alignment_Pep_3_Insert       CCGGCGAGCA TCCGGTGTAC ACGGTGCGTA CGGTCGAAGG TCTGCGTGTG
A535952_S040348-01_PET-SEQ_A11    ---------- ---------- ---------- ---------- ----------
A535952_S040348-01_PET-SEQ_C11    ---GCGAGCA TCCGGTGTAC ACGGTGCGTA CGGTCGAAGG TCTGCGTGTG
A535952_S040348-01_S040348_E11    ---------- ---------- ---------- ---------- ----------
A535952_S040348-01_S040348_G11    CCGGCGAGCA TCCGGTGTAC ACGGTGCGTA CGGTCGAAGG TCTGCGTGTG
A535952_S040348-01_S040348_A12    CCGGCGAGCA TCCGGTGTAC ACGGTGCGTA CGGTCGAAGG TCTGCGTGTG


                                  ....|....| ....|....| ....|....| ....|....| ....|....|
                                          1810       1820       1830       1840       1850
Read_Alignment_Pep_3_Insert       ACGGGCACCG CGAACCACCC GTTGTTGTGT TTGGTCGACG TCGCCGGGGT
A535952_S040348-01_PET-SEQ_A11    ---------- ---------- ---------- ---------- ----------
A535952_S040348-01_PET-SEQ_C11    ACGGGCACCG CGAACCACCC GTTGTTGTGT TTGGTCGACG TCGCCGGGGT
A535952_S040348-01_S040348_E11    ---------- ---------- ---------- ---------- ----------
A535952_S040348-01_S040348_G11    ACGGGCACCG CGAACCACCC GTTGTTGTGT TTGGTCGACG TC--------
A535952_S040348-01_S040348_A12    ACGGGCACCG CGAACCACCC GTTGTTGTGT TTGGTCGACG TCGCCGGGGT


                                  ....|....| ....|....| ....|....| ....|....| ....|....|
                                          1860       1870       1880       1890       1900
Read_Alignment_Pep_3_Insert       GCCGACCCTG CTGTGGAAGC TGATCGACGA AATCAAGCCG GGCGATTACG
A535952_S040348-01_PET-SEQ_A11    ---------- ---------- ---------- ---------- ----------
A535952_S040348-01_PET-SEQ_C11    GCCGACCCTG CTGTGGAAGC TGATCGACGA AATCAAGCCG GGCGATTACG
A535952_S040348-01_S040348_E11    ---------- ---------- ---------- ---------- ----------
A535952_S040348-01_S040348_G11    ---------- ---------- ---------- ---------- ----------
A535952_S040348-01_S040348_A12    GCCGACCCTG CTGTGGAAGC TGATCGACGA AATCAAGCCG GGCGATTACG


                                  ....|....| ....|....| ....|....| ....|....| ....|....|
                                          1910       1920       1930       1940       1950
Read_Alignment_Pep_3_Insert       CGGTGATTCA ACGCAGCGCA TTCAGCGTCG ACTGTGCAGG TTTTGCCCGC
A535952_S040348-01_PET-SEQ_A11    ---------- ---------- ---------- ---------- ----------
A535952_S040348-01_PET-SEQ_C11    CGGTGATTCA ACGCAGCGCA TTCAGCGTCG ACTGTGCAGG TTTTGCCCGC
A535952_S040348-01_S040348_E11    ---------- ---------- ---------- ---------- ----------
A535952_S040348-01_S040348_G11    ---------- ---------- ---------- ---------- ----------
A535952_S040348-01_S040348_A12    CGGTGATTCA ACGCAGCGCA TTCAGCGTCG ACTGTGCAGG TTTTGCCCGC


                                  ....|....| ....|....| ....|....| ....|....| ....|....|
                                          1960       1970       1980       1990       2000
Read_Alignment_Pep_3_Insert       GGGAAACCCG AATTTGCGCC CACAACCTAC ACAGTCGGCG TCCCTGGACT
A535952_S040348-01_PET-SEQ_A11    ---------- ---------- ---------- ---------- ----------
A535952_S040348-01_PET-SEQ_C11    GGGAAACCCG AATTTGCGCC CACAACCTAC ACAGTCGGCG TCCCTGGACT
A535952_S040348-01_S040348_E11    ---------- ---------- ---------- ---------- ----------
A535952_S040348-01_S040348_G11    ---------- ---------- ---------- ---------- ----------
A535952_S040348-01_S040348_A12    GGGAAACCCG AATTTGCGCC CACAACCTAC ACAGTCGGCG TCCCTGGACT


                                  ....|....| ....|....| ....|....| ....|....| ....|....|
                                          2010       2020       2030       2040       2050
Read_Alignment_Pep_3_Insert       GGTGCGTTTC TTGGAAGCAC ACCACCGGGA CCCGGACGCC CAAGCTATCG
A535952_S040348-01_PET-SEQ_A11    ---------- ---------- ---------- ---------- ----------
A535952_S040348-01_PET-SEQ_C11    GGTGCGTTTC TTGGAAGCAC ACCACCGGGA CCCGGACGCC CAAGCTATCG
A535952_S040348-01_S040348_E11    ---------- ---------- ---------- ---------- ----------
A535952_S040348-01_S040348_G11    ---------- ---------- ---------- ---------- ----------
A535952_S040348-01_S040348_A12    GGTGCGTTTC TTGGAAGCAC ACCACCGGGA CCCGGACGCC CAAGCTATCG


                                  ....|....| ....|....| ....|....| ....|....| ....|....|
                                          2060       2070       2080       2090       2100
Read_Alignment_Pep_3_Insert       CCGACGAGCT GACCGACGGG CGGTTCTACT ACGCGAAAGT CGCCAGTGTC
A535952_S040348-01_PET-SEQ_A11    ---------- ---------- ---------- ---------- ----------
A535952_S040348-01_PET-SEQ_C11    CCGACGAGCT GACCGACGGG CGGTTCTACT ACGCGAAAGT CGCCAGTGTC
A535952_S040348-01_S040348_E11    ---------- ---------- ---------- ---------- ----------
A535952_S040348-01_S040348_G11    ---------- ---------- ---------- ---------- ----------
A535952_S040348-01_S040348_A12    CCGACGAGCT GACCGACGGG CGGTTCTACT ACGCGAAAGT CGCCAGTGTC


                                  ....|....| ....|....| ....|....| ....|....| ....|....|
                                          2110       2120       2130       2140       2150
Read_Alignment_Pep_3_Insert       ACCGACGCTG GCGTGCAGCC GGTGTATAGC CTTCGTGTCG ACACGGCAGA
```

```
A535952_S040348-01_PET-SEQ_A11   ---------- ---------- ---------- ---------- ----------
A535952_S040348-01_PET-SEQ_C11   ACCGACGCTG GCGTGCAGCC GGTGTATAGC CTTCGTGTCG ACACGGCAGA
A535952_S040348-01_S040348_E11   ---------- ---------- ---------- ---------- ----------
A535952_S040348-01_S040348_G11   ---------- ---------- ---------- ---------- ----------
A535952_S040348-01_S040348_A12   ACCGACGCTG GCGTGCAGCC GGTGTATAGC CTTCGTGTCG ACACGGCAGA


                                 ....|....| ....|....| ....|....| ....|....| ....|....|
                                         2160       2170       2180       2190       2200
Read_Alignment_Pep_3_Insert      CCACGCGTTT ATCACGAACG GGTTCGTCAG CCACGCTACT GGCCTCACTG
A535952_S040348-01_PET-SEQ_A11   ---------- ---------- ---------- ---------- ----------
A535952_S040348-01_PET-SEQ_C11   CCACGCGTTT ATCACGAACG GGTTCGTCAG CCACGCTACT GGCCTCACTG
A535952_S040348-01_S040348_E11   ---------- ---------- ---------- ---------- ----------
A535952_S040348-01_S040348_G11   ---------- ---------- ---------- ---------- ----------
A535952_S040348-01_S040348_A12   CCACGCGTTT ATCACGAACG GGTTCGTCAG CCACGCTACT GGCCTCACTG


                                 ....|....| ....|....| ....|....| ....|....| ....|....|
                                         2210       2220       2230       2240       2250
Read_Alignment_Pep_3_Insert      GTCTGAACTC AGGCCTCACG ACAAATCCTG GTGTATCCGC TTGGCAGGTC
A535952_S040348-01_PET-SEQ_A11   ---------- ---------- ---------- ---------- ----------
A535952_S040348-01_PET-SEQ_C11   GTCTGAACTC AGGCCTCACG ACAAATCCTG GTGTATCCGC TTGGCAGGTC
A535952_S040348-01_S040348_E11   ---------- ---------- ---------- ---------- ----------
A535952_S040348-01_S040348_G11   ---------- ---------- ---------- ---------- ----------
A535952_S040348-01_S040348_A12   GTCTGAACTC AGGCCTCACG ACAAATCCTG GTGTATCCGC TTGGCAGGTC


                                 ....|....| ....|....| ....|....| ....|....| ....|....|
                                         2260       2270       2280       2290       2300
Read_Alignment_Pep_3_Insert      AACACAGCTT ATACTGCGGG ACAATTGGTC ACATATAACG GCAAGACGTA
A535952_S040348-01_PET-SEQ_A11   ---------- ---------- ---------- ---------- ----------
A535952_S040348-01_PET-SEQ_C11   AACACAGCTT ATACTGCGGG ACAATTGGTC ACATATAACG GCAAGACGTA
A535952_S040348-01_S040348_E11   ---------- ---------- ---------- ---------- ----------
A535952_S040348-01_S040348_G11   ---------- ---------- ---------- ---------- ----------
A535952_S040348-01_S040348_A12   AACACAGCTT ATACTGCGGG ACAATTGGTC ACATATAACG GCAAGACGTA


                                 ....|....| ....|....| ....|....| ....|....| ....|....|
                                         2310       2320       2330       2340       2350
Read_Alignment_Pep_3_Insert      TAAATGTTTG CAGCCCCACA CCTCCTTGGC AGGATGGGAA CCATCCAACG
A535952_S040348-01_PET-SEQ_A11   ---------- ---------- ---------- ---------- ----------
A535952_S040348-01_PET-SEQ_C11   TAAATGTTTG CAGCCCCACA CCTCCTTGGC AGGATGGGAA CCATCCAACG
A535952_S040348-01_S040348_E11   ---------- ---------- ---------- ---------- ----------
A535952_S040348-01_S040348_G11   ---------- ---------- ---------- ---------- ----------
A535952_S040348-01_S040348_A12   TAAATGTTTG CAGCCCCACA CCTCCTTGGC AGGATGGGAA CCATCCAACG


                                 ....|....| ....|....| ....|.
                                         2360       2370
Read_Alignment_Pep_3_Insert      TTCCTGCCTT GTGGCAGCTT CAATAA
A535952_S040348-01_PET-SEQ_A11   ---------- ---------- ------
A535952_S040348-01_PET-SEQ_C11   TTCCTGCCTT GTGGCAGCTT CAATAA
A535952_S040348-01_S040348_E11   ---------- ---------- ------
A535952_S040348-01_S040348_G11   ---------- ---------- ------
A535952_S040348-01_S040348_A12   TTCCTGCCTT GTGGCAGCTT CAATAA
```

```
1 10 20 30 40 50 60 70 80 90 100 110 120 130 140
Pep_3_Input_Designed    ATGTGCTTTGCCAAGGGTACCAATGTTTTAATGGCGGATGGGTCTATTGAATGTATTGAAAACATTGAGGTTGGTAATAAGGTCATGGGTAAAGATGGCAGACCTCGTGAGGTAATTAAATTGCCCAGAGGAAGAGAAAC
Pep_3_Output_Sequenced  ATGTGCTTTGCCAAGGGTACCAATGTTTTAATGGCGGATGGGTCTATTGAATGTATTGAAAACATTGAGGTTGGTAATAAGGTCATGGGTAAAGATGGCAGACCTCGTGAGGTAATTAAATTGCCCAGAGGAAGAGAAAC

150 160 170 180 190 200 210 220 230 240 250 260 270 280
Pep_3_Input_Designed    TATGTACAGCGTCGTGCAGAAAAGTCAGCACAGAGCCCACAAAAGTGACTCAAGTCGTGAAGTGCCAGAATTACTCAAGTTTACGTGTAATGCGACCCATGAGTTGGTTGTTAGAACACCTCGTAGTGTCCGCCGTTTGT
Pep_3_Output_Sequenced  TATGTACAGCGTCGTGCAGAAAAGTCAGCACAGAGCCCACAAAAGTGACTCAAGTCGTGAAGTGCCAGAATTACTCAAGTTTACGTGTAATGCGACCCATGAGTTGGTTGTTAGAACACCTCGTAGTGTCCGCCGTTTGT

290 300 310 320 330 340 350 360 370 380 390 400 410 420
Pep_3_Input_Designed    CTCGTACCATTAAGGGTGTCGAATATTTTGAAGTTATTACTTTTGAGATGGGCCAAAAGAAAGCCCCCGACGGTAGAATTGTTGAGCTTGTCAAGGAAGTTTCAAAGAGCTACCCAATATCTGAGGGGCCTGAGAGAGCC
Pep_3_Output_Sequenced  CTCGTACCATTAAGGGTGTCGAATATTTTGAAGTTATTACTTTTGAGATGGGCCAAAAGAAAGCCCCCGACGGTAGAATTGTTGAGCTTGTCAAGGAAGTTTCAAAGAGCTACCCAATATCTGAGGGGCCTGAGAGAGCC

430 440 450 460 470 480 490 500 510 520 530 540 550 560
Pep_3_Input_Designed    AACGAATTAGTAGAATCCTATAGAAAGGCTTCAAATAAAGCCTATTTTGAGTGGACTATTGAGGCCAGGGACCTTTCTCTGTTGGGTTCCCATGTTCGTAAAGCTACCTACCAGACTTACGCTCCAATTCTTTATGAGAA
Pep_3_Output_Sequenced  AACGAATTAGTAGAATCCTATAGAAAGGCTTCAAATAAAGCCTATTTTGAGTGGACTATTGAGGCCAGGGACCTTTCTCTGTTGGGTTCCCATGTTCGTAAAGCTACCTACCAGACTTACGCTCCAATTCTTTATGAGAA

570 580 590 600 610 620 630 640 650 660 670 680 690 700
Pep_3_Input_Designed    TGACCACTTTTTCGACTACATGCAAAAAAGTAAGTTTCATCTCACCATTGAAGGTCCAAAAGTACTTGCTTATTTACTTGGTTTATGGATTGGTGATGGATTGTCTGACAGGGCAACTTTTTCGGTTGATTCCAGAGATA
Pep_3_Output_Sequenced  TGACCACTTTTTCGACTACATGCAAAAAAGTAAGTTTCATCTCACCATTGAAGGTCCAAAAGTACTTGCTTATTTACTTGGTTTATGGATTGGTGATGGATTGTCTGACAGGGCAACTTTTTCGGTTGATTCCAGAGATA

710 720 730 740 750 760 770 780 790 800 810 820 830 840
Pep_3_Input_Designed    CTTCTTTGATGGAACGTGTTACTGAATATGCTGAAAAGTTGAATTTGTGCGCCGAGTATAAGGACAGAAAAGAACCACAAGTTGCCAAAACTGTTAATTTGTACTCTAAAGTTGTCAGAGGTGCCAGCACAAATCCTGGT
Pep_3_Output_Sequenced  CTTCTTTGATGGAACGTGTTACTGAATATGCTGAAAAGTTGAATTTGTGCGCCGAGTATAAGGACAGAAAAGAACCACAAGTTGCCAAAACTGTTAATTTGTACTCTAAAGTTGTCAGAGGTGCCAGCACAAATCCTGGT

850 860 870 880 890 900 910 920 930 940 950 960 970 980
Pep_3_Input_Designed    GTATCCGCTTGGCAGGTCAACACAGCTTATACTGCGGGACAATTGGTCACATATAACGGCAAGACGTATAAATGTTTGCAGCCCCACACCTCCTTGGCAGGATGGGAACCATCCAACGTTCCTGCCTTGTGGCAGCTTCA
Pep_3_Output_Sequenced  GTATCCGCTTGGCAGGTCAACACAGCTTATACTGCGGGACAATTGGTCACATATAACGGCAAGACGTATAAATGTTTGCAGCCCCACACCTCCTTGGCAGGATGGGAACCATCCAACGTTCCTGCCTTGTGGCAGCTTCA

990 1,000 1,010 1,020 1,030 1,040 1,050 1,060 1,070 1,080 1,090 1,100 1,110 1,120
Pep_3_Input_Designed    AGGTGGCCACGGTGGTATTCGCAATAATCTTAATACTGAGAATCCATTATGGGACGCTATTGTTGGCTTAGGATTCTTGAAGGACGGTGTCAAAAATATTCCTTCTTTCTTGTCTACGGACAATATCGGTACTCGTGAAA
Pep_3_Output_Sequenced  AGGTGGCCACGGTGGTATTCGCAATAATCTTAATACTGAGAATCCATTATGGGACGCTATTGTTGGCTTAGGATTCTTGAAGGACGGTGTCAAAAATATTCCTTCTTTCTTGTCTACGGACAATATCGGTACTCGTGAAA

1,130 1,140 1,150 1,160 1,170 1,180 1,190 1,200 1,210 1,220 1,230 1,240 1,250 1,260
Pep_3_Input_Designed    CATTTCTTGCTGGTCTAATTGATTCTGATGGCTATGTTACTGATGAGCATGGTATTAAAGCAACAATAAAGACAATTCATACTTCTGTCAGAGATGGTTTGGTTTCCCTTGCTCGTTCTTTAGGCTTAGTAGTCTCGGTT
Pep_3_Output_Sequenced  CATTTCTTGCTGGTCTAATTGATTCTGATGGCTATGTTACTGATGAGCATGGTATTAAAGCAACAATAAAGACAATTCATACTTCTGTCAGAGATGGTTTGGTTTCCCTTGCTCGTTCTTTAGGCTTAGTAGTCTCGGTT

1,270 1,280 1,290 1,300 1,310 1,320 1,330 1,340 1,350 1,360 1,370 1,380 1,390 1,400
Pep_3_Input_Designed    AACGCAGAACCTGCTAAGGTTGACATGAATGTCACCAAACATAAAATTAGTTATGCTATTTATATGTCTGGTGGAGATGTTTTGCTTAACGTTCTTTCGAAGTGTGCTGGCTCTAAAAAATTCAGGCCTGCTCCCGCCGC
Pep_3_Output_Sequenced  AACGCAGAACCTGCTAAGGTTGACATGAATGTCACCAAACATAAAATTAGTTATGCTATTTATATGTCTGGTGGAGATGTTTTGCTTAACGTTCTTTCGAAGTGTGCTGGCTCTAAAAAATTCAGGCCTGCTCCCGCCGC

1,410 1,420 1,430 1,440 1,450 1,460 1,470 1,480 1,490 1,500 1,510 1,520 1,530 1,540
Pep_3_Input_Designed    TGCTTTTGCACGTGAGTGCCGCGGATTTTATTTCGAGTTACAAGAATTGAAGGAAGATGATTATTATGGGATTACTTTATCTGATGATTCTGATCATCAGTTTTTGCTTGGATCTCAGGTTGTTGTACAGAACGAGGACG
Pep_3_Output_Sequenced  TGCTTTTGCACGTGAGTGCCGCGGATTTTATTTCGAGTTACAAGAATTGAAGGAAGATGATTATTATGGGATTACTTTATCTGATGATTCTGATCATCAGTTTTTGCTTGGATCTCAGGTTGTTGTACAGAACGAGGACG

1,550 1,560 1,570 1,580 1,590 1,600 1,610 1,620 1,630 1,640 1,650 1,660 1,670 1,680
Pep_3_Input_Designed    AAGGCGAACAGCCGCGCCCGTTTAACCAAATTACCAAACCTAATGATGTGTATTGCATCACGGGAGATGCACTGGTTGCCCTACCCGAGGGCGAGTCGGTACGCATCGCCGACATCGTGCCGGGTGCGCGGCCCAACAGT
Pep_3_Output_Sequenced  AAGGCGAACAGCCGCGCCCGTTTAACCAAATTACCAAACCTAATGATGTGTATTGCATCACGGGAGATGCACTGGTTGCCCTACCCGAGGGCGAGTCGGTACGCATCGCCGACATCGTGCCGGGTGCGCGGCCCAACAGT

1,690 1,700 1,710 1,720 1,730 1,740 1,750 1,760 1,770 1,780 1,790 1,800 1,810 1,820
Pep_3_Input_Designed    GACAACGCCATCGACCTGAAAGTCCTTGACCGGCATGGCAATCCCGTGCTCGCCGACCGGCTGTTCCACTCCGGCGAGCATCCGGTGTACACGGTGCGTACGGTCGAAGGTCTGCGTGTGACGGGCACCGCGAACCACCC
Pep_3_Output_Sequenced  GACAACGCCATCGACCTGAAAGTCCTTGACCGGCATGGCAATCCCGTGCTCGCCGACCGGCTGTTCCACTCCGGCGAGCATCCGGTGTACACGGTGCGTACGGTCGAAGGTCTGCGTGTGACGGGCACCGCGAACCACCC

1,830 1,840 1,850 1,860 1,870 1,880 1,890 1,900 1,910 1,920 1,930 1,940 1,950 1,960
Pep_3_Input_Designed    GTTGTTGTGTTTGGTCGACGTCGCCGGGGTGCCGACCCTGCTGTGGAAGCTGATCGACGAAATCAAGCCGGGCGATTACGCGGTGATTCAACGCAGCGCATTCAGCGTCGACTGTGCAGGTTTTGCCCGCGGGAAACCCG
Pep_3_Output_Sequenced  GTTGTTGTGTTTGGTCGACGTCGCCGGGGTGCCGACCCTGCTGTGGAAGCTGATCGACGAAATCAAGCCGGGCGATTACGCGGTGATTCAACGCAGCGCATTCAGCGTCGACTGTGCAGGTTTTGCCCGCGGGAAACCCG

1,970 1,980 1,990 2,000 2,010 2,020 2,030 2,040 2,050 2,060 2,070 2,080 2,090 2,100
Pep_3_Input_Designed    AATTTGCGCCCACAACCTACACAGTCGGCGTCCCTGGACTGGTGCGTTTCTTGGAAGCACACCACCGGGACCCGGACGCCCAAGCTATCGCCGACGAGCTGACCGACGGGCGGTTCTACTACGCGAAAGTCGCCAGTGTC
Pep_3_Output_Sequenced  AATTTGCGCCCACAACCTACACAGTCGGCGTCCCTGGACTGGTGCGTTTCTTGGAAGCACACCACCGGGACCCGGACGCCCAAGCTATCGCCGACGAGCTGACCGACGGGCGGTTCTACTACGCGAAAGTCGCCAGTGTC

2,110 2,120 2,130 2,140 2,150 2,160 2,170 2,180 2,190 2,200 2,210 2,220 2,230 2,240
Pep_3_Input_Designed    ACCGACGCTGGCGTGCAGCCGGTGTATAGCCTTCGTGTCGACACGGCAGACCACGCGTTTATCACGAACGGGTTCGTCAGCCACGCTACTGGCCTCACTGGTCTGAACTCAGGCCTCACGACAAATCCTGGTGTATCCGC
Pep_3_Output_Sequenced  ACCGACGCTGGCGTGCAGCCGGTGTATAGCCTTCGTGTCGACACGGCAGACCACGCGTTTATCACGAACGGGTTCGTCAGCCACGCTACTGGCCTCACTGGTCTGAACTCAGGCCTCACGACAAATCCTGGTGTATCCGC

2,250 2,260 2,270 2,280 2,290 2,300 2,310 2,320 2,330 2,340 2,350 2,360 2,370 2,376
Pep_3_Input_Designed    TTGGCAGGTCAACACAGCTTATACTGCGGGACAATTGGTCACATATAACGGCAAGACGTATAAATGTTTGCAGCCCCACACCTCCTTGGCAGGATGGGAACCATCCAACGTTCCTGCCTTGTGGCAGCTTCAATAA
Pep_3_Output_Sequenced  TTGGCAGGTCAACACAGCTTATACTGCGGGACAATTGGTCACATATAACGGCAAGACGTATAAATGTTTGCAGCCCCACACCTCCTTGGCAGGATGGGAACCATCCAACGTTCCTGCCTTGTGGCAGCTTCAATAA
```
